# Predicting Energy Assimilation from Ressource Quantity and Quality: A Mechanistic DEB Approach for *A. caliginosa*

**DOI:** 10.64898/2026.12.11.773214

**Authors:** Lisa Gollot, Juliette Faburé, Raphaël Royauté, Rémy Beaudouin

## Abstract

Earthworms are key ecosystem engineers whose growth, reproduction, and survival are strongly influenced by environmental conditions such as food availability, population density, and soil quality. Mechanistic models are therefore needed to predict their responses under realistic environmental scenarios and multiple stressors. In this study, we developed a Dynamic Energy Budget (DEB) model for *Aporrectodea caliginosa* integrating the effects of organic matter availability, juvenile density, and adult isolation on growth, maturation, and reproduction. The model was calibrated using both literature datasets and new laboratory experiments performed from the juvenile stage onward. Earthworms were reared at different densities while maintaining a constant food input per cosm, allowing competition for organic matter to emerge. Several model formulations were tested, including different assumptions regarding ingestion scaling, reserve contribution to fresh body mass, and post-maturation energy allocation. The best-performing formulations combined (i) a progressive transition in energy allocation to reproduction after maturation, (ii) a normalized hyperbolic functional response, and (iii) a weak contribution of reserves to fresh body mass. The results indicate that reductions in juvenile growth at higher densities can largely be explained by reduced food acquisition per individual and highlighted the limited energetic contribution of native soil organic matter relative to horse dung. Simulations of isolated adults revealed limitations of current allocation formulations and suggest that reproductive energy fluxes may be partly redirected toward somatic processes or simply dissipated in the absence of mating opportunities. By explicitly linking environmental organic matter to energy acquisition and allocation, this study improves the ecological realism of DEB modelling for earthworms and provides a mechanistic basis for future DEB-TKTD applications under multiple environmental stressors.

## 1. Introduction

Earthworms are key organisms in soil ecosystems. Present in a wide range of habitats, from forest soils to agricultural lands, they constitute a substantial proportion of the animal biomass in most terrestrial ecosystems (Lavelle et al., 2006). Through their bioturbation activity - the mixing and transport of organic and mineral matter via ingestion and burrowing - earthworms directly alter the physical, chemical, and biological properties of soils.

These processes influence soil structure, porosity, aeration, nutrient cycling, and the spatial distribution of organic matter (Blouin et al., 2013; Lubbers et al., 2013), thereby enhancing soil fertility and stimulating microbial and fungal diversity (Brown et al., 2000). Because these functions are multiple and interdependent, earthworms are widely recognized as ecosystem engineers (Blouin et al., 2013; Jouquet et al., 2006). In agricultural systems, they play a major role in sustaining soil productivity through their effects on water regulation, residue decomposition, and nutrient availability for plants (Lubbers et al., 2013; Van Groenigen et al., 2014). Despite this central role, earthworms are increasingly exposed to environmental stressors that threaten both their populations and the functions they support.

Earthworms face multiple stressors in both natural and agricultural environments. They are particularly sensitive to drought, high temperatures, and flooding (Mariotte et al., 2016; Plum & Filser, 2005), whose frequency and intensity are expected to increase with climate change (Calvin et al., 2023). These factors directly affect their activity, metabolism, and reproduction. In addition, their soil-dwelling behavior exposes them chronically to pesticides, a major driver of biodiversity decline in intensively managed systems (Pelosi et al., 2021; Smith et al., 2008). Mechanical disturbances such as tillage and soil compaction further degrade habitat structure (Briones & Schmidt, 2017). These climatic, chemical, and physical pressures can interact, producing non-additive effects on growth, reproduction, and survival, and ultimately impairing soil functioning (Holmstrup et al., 2010). Due to their ecological relevance and sensitivity, earthworms are standard test organisms in environmental risk assessment, included in international guidelines such as OECD TG No 207 (acute toxicity) and OECD TG No 222 (reproduction), as well as ISO standards (ISO, 2008; 2012a; b; OECD, 1984, 2016). While these standardized tests provide essential regulatory data, they are conducted under simplified and constant conditions that do not reflect the variability of natural soils. Consequently, their predictive power for field situations remains limited. Mechanistic models are therefore needed to integrate environmental variability and biological processes, and to enable extrapolation from laboratory conditions to realistic exposure scenarios.

Dynamic Energy Budget (DEB) theory provides a mechanistic framework describing how organisms assimilate and allocate energy to maintenance, growth, maturation, and reproduction throughout their life cycle (Kooijman, 2009). By explicitly linking physiological processes to environmental conditions, DEB models allow quantitative predictions of life-history responses under varying environmental constraints. This approach is particularly useful for extrapolating organism responses beyond controlled experimental settings and for integrating multiple stressors within a unified framework (Jager, 2015).

Several DEB-based and energy budget models have been developed for earthworms, focusing on different ecological and physiological processes. It was demonstrated that density-dependent competition reduces assimilation, leading to slower growth, delayed maturation, and reduced reproduction (Baveco & De Roos, 1996; Jager et al., 2006; Klok, 2007; Klok & De Roos, 1996). A major point of discussion in subsequent earthworm bioenergetic models has been how energy allocation changes after maturation. Johnston et al. (2014) questioned the fixed allocation rule of standard DEB theory and proposed an alternative scheme in which reproduction takes priority over growth in adults.

Bart (2019) and Bart et al. (2020) developed an energy-based model to analyse growth and reproduction under contrasting feeding and population density conditions. Their formulation assumed negligible maintenance costs during growth, resulting in approximately linear growth in length under ad libitum feeding conditions. Maturation was represented by a body-mass threshold, after which energy was primarily allocated to reproduction in grouped adults, whereas isolated individuals continued growing. These stage-dependent energetic rules allowed the model to reproduce the contrasting growth trajectories of isolated and reproducing adults without explicitly implementing the standard DEB allocation scheme.

An alternative interpretation was later proposed by Rakel et al. (2020). Using the standard DEB framework, they showed that reduced individual growth in groups could be reproduced without modifying the allocation fraction, when reserve dynamics, food depletion, competition, and crowding were explicitly considered. More recently, Gergs et al. (2022) extended this standard-DEB approach using, among others data, a part of the life-history data generated by Bart (2019). Their model linked energy acquisition to soil organic matter, moisture, and earthworm movement, and interpreted the reduced growth of paired adults primarily through changes in resource acquisition rather than through an explicit change in post-maturation allocation.

However, existing DEB formulations still provide an incomplete mechanistic link between environmental resource availability and assimilated energy, particularly regarding the distinct contributions of resource quantity and quality to energy acquisition. Improving the representation of these processes is therefore essential to disentangle the respective contributions of resource acquisition and post-maturation energy allocation to adult growth trajectories. The datasets of Bart (2019) and Bart et al. (2020) provide valuable information for addressing this question, particularly through comparisons between isolated and grouped adults. Nevertheless, because individuals were reared in isolation during juvenile development, these experiments do not allow density-related effects during this stage to be quantified. Moreover, grouping occurred only after adulthood was visually detected, introducing a transient period during which individuals were physiologically mature but remained reproductively isolated. This experimental design may therefore influence estimates of reproductive onset and the interpretation of post-maturation energy allocation.

To address these limitations, this study aims to refine the DEB model for *Aporrectodea caliginosa* by improving the mechanistic representation of energy acquisition and allocation under contrasting environmental and reproductive conditions. Building on previous work by Bart (2019), Rakel et al. (2020), and Gergs et al. (2022), we combine existing datasets with new experiments investigating density effects from the juvenile stage onward. The model explicitly links organic matter availability to energy assimilation and compares alternative formulations of food acquisition and post-maturation allocation, allowing their respective contributions to growth and reproduction to be evaluated. These developments aim to improve the prediction of life-history responses under ecologically relevant conditions and provide a basis for future DEB-TKTD applications.

Specifically, this study investigates (i) how organic matter availability and juvenile density influence energy acquisition and life-history traits, (ii) whether post-maturation changes in energy allocation are required to explain the contrasting growth trajectories of isolated and reproducing adults, using a unified DEB formulation to reproduce growth, maturation, and reproduction across different experimental conditions.

*A. caliginosa* represents an excellent model organism for investigating anthropogenic disturbances associated with agricultural practices. This endogeic earthworm is widely distributed in European agricultural soils and contributes substantially to soil functioning through burrowing and organic matter processing. Its ecological importance and documented sensitivity to pesticide contamination make it particularly relevant for ecotoxicological studies (Bart et al., 2018; Pelosi et al., 2013).

We hypothesize that reduced food availability will decrease assimilation rates and delay maturation, while high juvenile density will intensify competition, resulting in slower growth and smaller adult size. In contrast, adult isolation is expected to alter energy allocation patterns due to the absence of reproductive output. This may allow a larger fraction of mobilized energy to be redirected toward somatic growth, potentially resulting in higher post-maturation growth rates and larger adult body size than in grouped reproducing individuals. Finally, we expect that integrating these processes within a single mechanistic framework will improve predictive accuracy and ecological realism, providing a solid foundation for future DEB-TKTD modeling of multiple stressors.

## 2. Material & Methods

The present study builds upon the experimental datasets previously generated by Bart (2019) and Bart et al. (2020), which provided key information on the growth and reproduction of *A. caliginosa* under controlled laboratory conditions. To complement these datasets, we conducted an additional experiment specifically designed to quantify density-dependent effects from the juvenile stage onward. Together, these experimental data were used to develop and calibrate a Dynamic Energy Budget (DEB) model describing earthworm growth, maturation, and reproduction under varying environmental conditions.

Several alternative model formulations were evaluated to test key biological assumptions regarding feeding, energy acquisition, and reproductive allocation. In particular, we investigated different formulations linking the quantity and quality of available organic matter to the functional response (*f*), alternative expressions of ingestion, different assumptions governing energy allocation and the relationship between structural size and fresh body mass.

### 2.1 Experimental data

The DEB model was calibrated and evaluated using a combination of historical datasets from the literature and new experimental data generated in this study. Together, these datasets encompass a broad range of environmental and social conditions, including variation in food availability, population density, and reproductive context (isolated versus grouped adults). Table 1 summarizes the experimental conditions of each dataset used for model calibration, including soil conditions, cosm density, feeding conditions, and sample size.

**Table 1:** Summary of the experimental conditions for each experiment used to calibrate the DEB model. The experiment numbering for Bart et al. (2019) follows that of the original publication. In experiments XP1 and XP4, individuals were either maintained in isolation throughout the experiment ou grouped only after puberty was detected. These experiments were therefore split into separate datasets to distinguish isolated individuals from individuals grouped at the adult stage (1: isolated; 2: grouped after puberty). Control individuals from Bart et al. (2020) include those from the XP2 experiment reported in Bart (2019). WHC: Water Holding Capacity. * 3 g/ind are given days 70, 84 and 140. ** *Earthworms are first put individually in cosms before being grouped when adults. They are first grouped by 2 for 98 days then by 3 for 84 days then by 6*.

| Source | Experiment name | T (°C) | Humidity (%WHC) | Soil quantity (g) | Added horse dung (g/ind/14d) | Ind./Cosm | Development stage | Sample size |
|---|---|---|---|---|---|---|---|---|
| Bart et al. (2019) | XP1_1 | 15 | 70 | 400 | 3 | 1 | Juveniles to adults | 3 individuals |
|  | XP1_2 | 15 | 70 | 400 | 3 | 1 then grouped** | Juveniles to grouped adults | 6 individuals |
|  | XP3 |  |  |  | Varying (0 or 3)* | 1 | Juveniles | 5 individuals |
|  | XP4_1 |  |  |  | 1 | 1 | Juveniles to adults | 2 individuals |
|  | XP4_2 |  |  |  | 1 | 1 then grouped** | Juveniles to grouped adults | 6 individuals |
|  | XP5 |  |  |  | 1.5 | 1 | Juveniles | 5 individuals |
| Bart et al. (2020) | Control individuals | 15 | 70 | 400 | 3 | 1 | Juveniles | 91 between 0–42 days then 7 individuals |
| Gollot et al. (2026) | D1 | 18 | 70 | 200 | 3 | 1 | Juveniles to adults | 4 replicates |
|  | D2 (limiting food) |  |  |  | 1.5 | 2 | Juveniles to adults | 4 replicates |
|  | D2b (ad libitum) |  |  |  | 3 | 2 | Juveniles to adults | 2 replicates |
|  | D5 |  |  |  | 0.6 | 5 | Juveniles to adults | 4 replicates |
|  | D7 |  |  |  | 0.43 | 7 | Juveniles | 3 replicates |

Historical datasets were obtained from the experiments reported by Bart (2019) and from the untreated control groups of Bart et al. (2020). In these experiments, individuals were maintained in 1-L vessels containing 400 g dry-weight equivalent of a natural Luvisol, at 15°C and 70% of the soil water-holding capacity. The soil was renewed every 28 days, and horse dung was mixed into the soil as an additional food source.

The experiments described by Bart (2019) investigated growth and reproduction under contrasting food-availability and density conditions. Hatchlings were initially maintained individually and received either 3 g of horse dung per individual every 14 days under *ad libitum* conditions in experiments 1 and 2, no additional food during food-limitation periods in experiment 3, 1 g per individual every 14 days in experiment 4, or 1.5 g per individual every 14 days in experiment 5. Experiment 1 and experiment 2 differed in the particle size of the supplied horse dung: dung was ground to less than 1 mm in experiment 1, whereas a finer grinding of less than 0.5 mm was used in experiment 2.

Once puberty was detected through the appearance of a fully developed clitellum, individuals initially monitored in experiment 1 and experiment 4 followed two different trajectories. Some remained isolated, whereas others were transferred to experiment 6, in which adults were grouped to investigate the effects of density on growth and reproduction. Grouped individuals were initially maintained in pairs and subsequently at higher densities, while the total amount of horse dung supplied to each vessel was adjusted according to the number of individuals. To distinguish these trajectories throughout the present study, the suffixes “1” and “2” were added to the original experiment identifiers. XP1_1 and XP4_1 refer to individuals maintained in isolation throughout the monitoring period, whereas XP1_2 and XP4_2 refer to individuals initially monitored in experiment 1 or experiment 4 and subsequently grouped as part of experiment 6.

The experiments reported by Bart et al. (2020) investigated the effects of two commercial fungicides on individuals exposed at three developmental ages, ranging from newly hatched individuals to 56-day-old juveniles. Only data from the untreated control groups were included in the present study. These controls were maintained individually under *ad libitum* feeding conditions, with 3 g of horse dung per individual every 14 days. Although this nominal food quantity was identical to that used in experiment 1, the dung supplied in Bart et al. (2020) was more finely ground, with a particle size below 0.5 mm. This difference in particle size may have affected food accessibility, particularly for small juveniles. In addition, some of the newly hatched control individuals reported by Bart et al. (2020) corresponded to individuals originally monitored as part of experiment 2 in Bart (2019).

Experiment identifiers used throughout the present study follow the numbering scheme of Bart (2019), complemented by the suffixes described above.

To complement existing datasets and better characterize density effects during juvenile development and the transition to reproduction, we conducted a new density experiment in which earthworms were reared at different densities from the juvenile stage onward. Each microcosm received the same total amount of food, irrespective of the number of individuals, to better reflect environmentally realistic conditions. As a result, increasing density reduced food availability per capita, allowing us to assess both density-dependent effects and resource-mediated competition on growth, maturation, and the onset of reproduction within a DEB framework.

Earthworms used in the original experiment of this study originated from a laboratory culture established from individuals collected between late 2023 and early 2024 in a permanent grassland located in Versailles (48°48′ N, 2°5′ E). The site has been free of pesticide applications for over three decades. Specimens were identified under a binocular microscope following standard taxonomic keys. The culture was maintained at 18 °C in 1 L vessels, with groups of five individuals per vessel. The rearing substrate consisted of loamy soil sampled from the same meadow and identical to that used in Bart (2019) and Bart et al. (2020), according to the texture classification of the Food and Agriculture Organization (FAO), to reproduce conditions close to those of the native habitat. The soil contained 3.26% organic matter (dry weight basis; see Supplementary Information Table 1.1 for soil characteristics). Soil was collected from the 0-20 cm layer, air-dried, and sieved to < 2 mm. Moisture was maintained at 60-70% of the soil’s water-holding capacity (WHC). Earthworms were fed monthly with approximately 6 g (dry weight) of horse dung per group of five individuals, adjusted to 60–80% WHC. The dung was collected long after any veterinary deworming treatment, frozen and thawed twice, and then ground to < 1 mm following the procedure of Lowe & Butt (2005). As recommended by Bart (2018), ten field-collected individuals were barcoded to verify lineage composition; results indicated two genetic lineages within *A. caliginosa* (see Supplementary Information Figure 1.1). To limit potential age-related variation in reproductive performance Hartenstein et al. (1979), individuals used in each reproduction test were less than two months apart in age.

To obtain age-synchronized cohorts, cocoons were retrieved from the breeding containers and then incubated at 18 °C in Petri dishes lined with moistened filter paper. Newly hatched juveniles were collected daily and transferred to soil stored at 4 °C to slow down their development until the start of the experiment. This procedure ensured that all hatchlings were at a comparable developmental stage at the experiment’s onset and allowed for random assignment of individuals to experimental groups.

To assess the effect of density on earthworm growth and reproduction from the newly hatched juvenile stage to the adult stage, four densities were tested: 1, 2, 5, and 7 individuals per cosm, each in four replicates (hereafter D1, D2, D5, and D7). An additional treatment (D2b) was included to evaluate the effect of food availability independently of density. For each replicate, the corresponding number of earthworms was placed in a cosm consisting of a plastic vessel (11 × 7.7 × 4.5 cm) containing the equivalent of 200 g dry soil humidified at WHC 70%. All cosms were maintained at 18 °C. Each cosm received the equivalent of 3 g of dry horse dung humidified at WHC 70% as food every 14 days, which corresponds to *ad libitum* conditions for a single earthworm (D1). In the D2b condition, this amount was doubled (6 g every 14 days). Soil was renewed every 28 days. Earthworms were weighed every 14 days, and soil moisture was checked and adjusted weekly. Once earthworms reached adulthood, cocoons were collected every 28 days during soil renewal by wet-sieving the soil through a 1-mm mesh, following Bart et al. (2018).

Statistical analyses were performed to evaluate the effect of population density on juvenile growth and reproductive output. Initial body mass was first compared among density treatments to verify the homogeneity of individuals at the beginning of the experiment. Individual juvenile growth rates were then estimated using a linear regression on the weight (*W*) through an allometric relationship with a 1/3 power scaling (Gollot et al., 2025). For each individual, a linear regression of structural length against time was then fitted, and the slope of this regression was used as an individual estimate of juvenile growth rate. The effect of population density on juvenile growth rate was tested using a one-way analysis of variance (ANOVA), with density treatment as a fixed factor. When a significant density effect was detected, pairwise comparisons between density treatments were performed using Tukey post hoc test. Reproductive output was analysed at the replicate level and compared among density treatments using the same statistical framework. Pairwise comparisons between the remaining density treatments were performed using Tukey post hoc tests.

### 2.2 DEB model formulation

Our model formulation is based on the standard DEB model (DEB std.) (Kooijman, 2009), using the extended model developed by Gergs et al. (2022) as a starting point (see Supplementary Information Section 2.2). Model notation and terminology follow the conventions defined in standard DEB theory (Kooijman, 2009). The standard DEB model describes four primary state variables at the individual level of the earthworm : (i) Structural length, *L*; (ii) Energy of the reserve, *E*; (iii) Maturity, *E*_*h*_; and (iv) Reproduction, *R*, corresponding to the cumulated number of offspring produced by the individual. Environmental state variables are also taken into account as inputs (temperature, organic matter content). Model parameters are detailed in Table 2, while state and intermediate variables are listed in Supplementary Information Table 2.1.

**Table 2:** Parameter description and their estimated values for the best-performing model. Results are expressed as the modes of the distributions and their respective credibility interval (95%). Fixed parameters are indicated with an asterisque.

| Symbol | Description | Unit | Value |
|---|---|---|---|
| *d<sub>E</sub>* | Density of reserve | g · J<sup>−1</sup> | 1.1e-9 [1.1e-9 ; 6.8e-7] |
| *d<sub>V</sub>* | Density of structure | g · cm<sup>−3</sup> | 1.21 [1.09 ; 1.26] |
| *E<sub>coc</sub>* | Energy in a cocoon | J | 57.8 [51.2 ; 70.0] |
| [*Ė<sub>G</sub>*] | Volume-specific costs of structure | J · cm<sup>−3</sup> | 4183* (standard value) |
| *E<sub>h</sub><sup>b</sup>* | Maturity at birth | J | 0.5* |
| *E<sub>h</sub><sup>p</sup>* | Maturity at puberty | J | 73.1 [55.9 ; 127.7] |
| [*Ḟ<sub>m</sub>*] | Structure mass-specific maximum searching rate | g · d<sup>−1</sup> · g<sup>−3</sup> | 3.9 [2.4 ; 8.8] |
| *K* | Slope of the normalized hyperbolic functional response | - | 0.06 [0.03 ; 0.17] |
| *k̇<sub>J</sub>* | Maturity maintenance rate coefficient | d<sup>−1</sup> | 0.002793* (Gergs et al., 2022) |
| *κ<sub>A</sub>* | Apparent allocation fraction to soma during the adult stage when individuals are grouped | - | 0.71 [0.63 ; 0.76] |
| *κ<sub>J</sub>* | Apparent allocation fraction to soma during the juvenile stage | - | 0.98 [0.97 ; 0.99] |
| *κ<sub>R</sub>* | Fraction of reproduction energy fixed in eggs (reproduction efficiency) | - | 0.475* (Gergs et al., 2022) |
| *κ<sub>X</sub>* | Fraction of food energy fixed in reserve (digestion efficiency) | - | 0.258* (Whalen & Parmelee, 1999) |
| *ν̇* | Energy conductance | cm · d<sup>−1</sup> | 0.23 [0.20 ; 0.26] |
| {*ṗ<sub>Am</sub>*} | Surface area-specific maximum assimilation rate | J · d<sup>−1</sup> · cm<sup>−2</sup> | 259.9 [234.8 ; 285.7] |
| [*ṗ<sub>M</sub>*] | Volume-specific somatic maintenance rate | J · d<sup>−1</sup> · cm<sup>−3</sup> | 182.2 [144.6 ; 212.3] |
| {*ṗ<sub>T</sub>*} | Surface area-specific somatic maintenance rate | J · d<sup>−1</sup> · cm<sup>−3</sup> | 0* (Gergs et al., 2022) (ectotherm species) |
| *τ* | Transition time between *κ<sub>J</sub>* and *κ<sub>A</sub>* | d | 11.9 [6.1 ; 20.4] |
|  | Soil organic matter parameters |  |  |
| *μ<sub>OM</sub>* | Soil organic matter energy content | J · g<sup>−1</sup> | 13,000* (Chastain, 2022; Sahu et al., 2016) |
| *r<sub>OM</sub>* | Fraction of energy in soil compared to horse dung organic matter | - | 0.029 [0.019 ; 0.045] |
|  | Metabolic response to temperature |  |  |
| *T<sub>A</sub>* | Arrhenius temperature | K | 7976* (Gergs et al., 2022) |
| *T<sub>A</sub><sup>H</sup>* | Arrhenius temperature for upper boundary | K | 28750* (Gergs et al., 2022) |
| *T<sup>H</sup>* | Upper boundary | K | 293.2* (Gergs et al., 2022) |
| *T*<sub>ref</sub> | Reference temperature | K | 293.15 (Gergs et al., 2022) |

Several alternative model formulations were evaluated to test key biological assumptions.

Our primary objective was to mechanistically link the quantity and quality of available organic matter to the functional response (*f*). Organic matter from soil and horse dung were treated separately due to differences in quality and bioavailability. Horse dung was assumed to contain 90% organic matter with an energy density of 3100 kcal/kg (13 000 J/g, *μ*_*OM*_ ) (Chastain, 2022; Sahu et al., 2016). In contrast, soil organic matter was assumed to provide less usable energy. To account for this difference, a scaling factor (*r*_*OM*_ ) was introduced to relate the energy content of soil organic matter to that of horse dung.

The ingestion rate was formulated as a function of the maximum surface-area-specific searching rate, 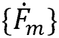, or the maximum mass-specific searching rate, 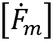, individual size, organic matter availability, and population density (Equation 1).

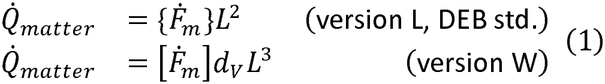

To prevent the ingestion of a quantity of soil greater than that corresponding to the maximum energy absorbable by a worm per day 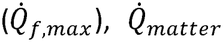 is capped at the soil quantity 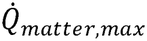 equivalent to this energy threshold (Equation 2).

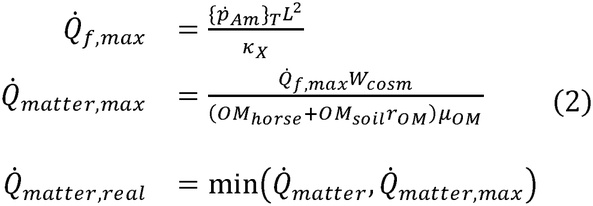

with 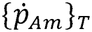, the temperature-corrected surface-specific maximum assimilation rate (J·d^-1^·cm^-2^); *κ*_*X*_, the digestion efficiency; *W*_*cosm*_, the dry mass of matter in the cosm (g); and *OM*_*horse*_ and *OM*_*soil*_ the dry mass of organic matter from horse dung and soil in the cosm, respectively (g).

The ingested energy then depends on the quantities of soil and organic matter in the cosm and their respective energetic contributions (Equation 3).

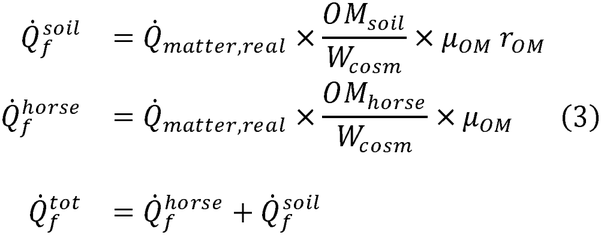

with 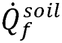, the amount of energy ingested by an earthworm from soil organic matter per day (J/d), and 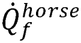, the amount of energy consumed by an earthworm from the horse dung organic matter per day (J/d). 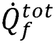 sums the two previous quantities.

Consumption by individuals was explicitly incorporated into the temporal dynamics of organic matter in the cosm with the calculation of the rates of consumption of horse dung and soil organic matter (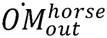 and 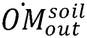 in g_OM_.d^−1^) depending on the number of individuals in the cosm (*n*_*ind*_) (Equation 4). If the available organic matter is insufficient to cover the requirements of all individuals, the quantity is distributed equally among them.

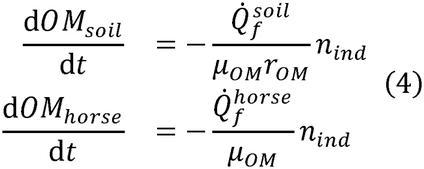

The functional response (*f*) was derived as a saturating function of the ratio between ingested energy and maximal ingestion capacity. Within the DEB framework, *f* represents the degree to which food availability limits assimilation, ranging from food limitation (*f* ≈ 0) to *ad libitum* conditions (*f* ≈ 1). A saturating relationship was therefore used to reflect the progressive increase in assimilated energy as ingestion approaches the maximal capacity of the organism. Two alternative formulations were tested (Equation 5): (i) a classical hyperbolic response, commonly used in DEB applications, in which *f* = 0.5 when ingested energy reaches half of its maximum value, and (ii) a normalized hyperbolic formulation constraining *f* between 0 and 1 such that *f* = 1 when ingestion reaches its maximal value. This formulation allows maximal ingestion to correspond biologically to *ad libitum* feeding conditions, where additional food no longer increases assimilation and life-history performance.

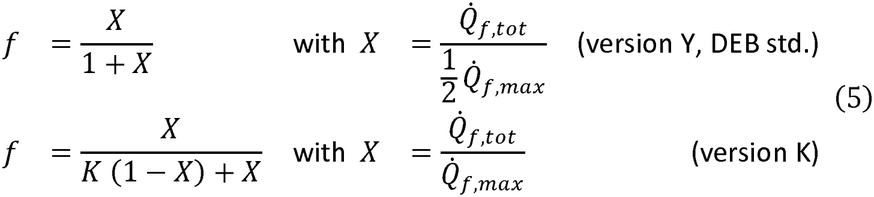

Reserve mobilization, growth, maturation, and reproduction follow standard DEB equations with temperature correction. A baseline formulation assuming a fixed allocation fraction throughout the life cycle was considered (equation version F), consistent with the standard DEB *κ*-rule. In addition, we introduced a model variant with a context-dependent allocation rule for *κ* to account for reproductive opportunities (equation version C, Equation 6). Specifically, energy allocation shifts when individuals reach maturity (at time *t*_*p*_), reflecting the biological constraint that reproduction requires the presence of conspecifics. This transition can occur progressively over a characteristic timescale *τ* (d).

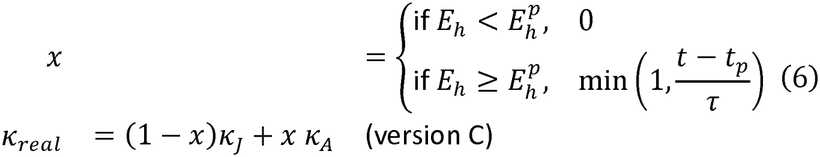

Finally, two alternative formulations were considered to relate structural size (*L*) to fresh body mass (*W*_*w*_), reflecting different assumptions regarding reserve (*E*) contribution to total body weight. In the first formulation, reserve contribution was assumed proportional to structural size, consistent with the weak homeostasis assumption of DEB theory, whereby reserve covaries with structure. In the second formulation, reserve contribution was represented independently of structural size, allowing fresh body mass to vary according to reserve dynamics independently of structural growth (Equation 7).

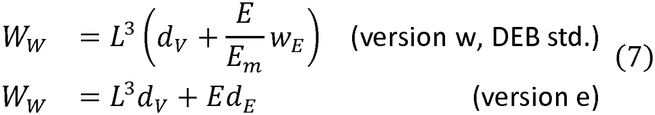

with *d*_*V*_ the density of structure (g·cm^-3^), *d*_*E*_ the density of reserve (g·J^-1^), *w*_*E*_ the contribution of reserve to body weight (g·cm^-3^) and *E*_*m*_ the maximum reserve (J).

Models are designated with a combination of letters corresponding to the different variants of equations.

### 2.3 Model parametrization and calibration

The DEB models were calibrated and evaluated using both literature datasets and the new density experiment conducted in this study. Together, these datasets cover multiple life stages and experimental conditions, including isolated individuals, grouped adults, and juveniles reared under different density and food availability conditions. The main characteristics of each dataset, including density treatment and feeding conditions are summarized in Table 1. This combination of datasets provides complementary information for characterizing growth, maturation, and reproduction processes across a range of environmental conditions (temperature, feeding, population density).

Model calibration was performed exclusively using datasets corresponding to juvenile individuals and adults maintained in groups. Data from isolated adults were excluded from the calibration procedure because reproduction cannot occur in the absence of mating partners, potentially affecting energy allocation patterns and biasing the estimation of reproductive parameters.

Model parameters were estimated within a Bayesian framework using largely weakly informative priors, while incorporating more constrained priors for parameters with available biological or physiological knowledge. The full set of prior distributions is detailed in Supplementary information Section 2.3. The models were implemented in the MCSim environment (Bois, 2009). Parameter inference was performed using Bayesian numerical calibration following Bois (2009). Likelihood functions were defined assuming normally distributed errors for body weight and Poisson-distributed counts for reproduction. Markov Chain Monte Carlo (MCMC) simulations were run with 3 chains for 30,000 iterations to approximate posterior distributions of model parameters which were estimated from the last 10,000 iterations of the MCMC chains. Point estimates were defined as the modes of the posterior distributions with their 95% credibility intervals.

Not all possible combinations of model assumptions were tested. Candidate formulations were selected sequentially based on biological plausibility and preliminary model performance. The standard DEB framework was used as a reference, while the stage-dependent energetic rules proposed by Bart (2019) motivated the exploration of alternative post-maturation allocation strategies. To assess the relevance of the hypothesis proposed by Bart (2019), which prescribed distinct energetic rules for juvenile and reproducing adult stages, the present formulations explicitly tested whether changes in resource acquisition or energy allocation (i.e. distinct κ values for the juvenile and adult stages) were required to reproduce observed life-history trajectories.

- L.Y.F.w: reference formulation closest to the standard DEB model, with a surface-area-specific maximum searching rate, a classical hyperbolic functional response, no change in *κ* after maturation, and reserve contribution to body mass proportional to structure.
- L.Y.F.e: similar to the reference formulation, but with reserve contribution to fresh body mass independent of structural size.
- L.K.F.e: formulation testing the normalized hyperbolic functional response while maintaining a fixed allocation rule.
- W.K.F.e: formulation testing a maximum searching rate proportional to structural mass, combined with a normalized functional response and fixed allocation.
- L.Y.C.e: formulation testing a progressive post-maturation change in *κ*, while retaining the classical hyperbolic functional response.
- L.K.C.e: formulation combining a progressive post-maturation change in *κ* with the normalized hyperbolic functional response.
- W.Y.C.e: formulation combining a structural-mass-specific maximum searching rate with a progressive post-maturation change in *κ*, while retaining the classical hyperbolic functional response.
- W.K.C.e: formulation combining a structural-mass-specific maximum searching rate, a normalized hyperbolic functional response, a progressive post-maturation change in *κ*, and reserve contribution independent of structural size.

This selection allowed the main biologically relevant deviations from the standard DEB model to be compared while limiting redundant or weakly supported combinations. Model comparison was based on the Bayesian Information Criterion (BIC), which balances goodness-of-fit and model complexity by penalizing models with a higher number of parameters, as well as on the RMSE calculated for each experiment. In addition, predicted-observed relationships were examined according to temperature, density, food availability, and developmental stage to assess whether model performance and prediction bias varied across experimental conditions.

A global sensitivity analysis was conducted on the best-performing model using the Sobol method with the Jansen estimator, implemented in the “sensitivity” R package (Ioss et al., 2026). Two complementary analyses were performed: one including the parameters governing temperature dependence and one excluding them, in order to distinguish the contribution of thermal correction from that of the remaining physiological and environmental parameters. Parameter values were varied independently within ±10% of their posterior estimates to quantify their relative influence on model outputs.

The sensitivity analysis was based on simulations of the Gollot2026_D2 experiment, in which two earthworms were maintained per cosm under moderate food availability. Body mass, reserve energy, and maturity were evaluated at both the juvenile stage (*t* = 50 days) and the adult stage (*t* = 140 days). Reproductive output at *t* = 140 days and the total amount of organic matter remaining in the cosm at *t* = 50 days were also included as endpoints. These endpoints were selected to characterize parameter influence on energy acquisition, individual state, life-history transitions, and reproductive performance at contrasting developmental stages.

Finally, the case of isolated adults was only explored through simulations to investigate the resulting patterns of energy allocation in the absence of reproductive opportunities. Two alternative formulations were considered: (i) maintaining the juvenile allocation fraction throughout adulthood (*κ*_*J*_), and (ii) introducing a transition toward the adult allocation fraction (*κ*_*A*_) after maturation, as implemented for grouped adults.

## 3. Results

### 3.1 Experiment

A total of 516 body-mass measurements and 64 reproduction measurements were collected over the 154-day monitoring period. Initial body mass was homogeneous across treatments (median = 10.4 mg, Q1 = 8.7 mg, Q3 = 11.7 mg). Growth rates of each individual were estimated using a linear regression on the structural length of the earthworm (*L* = *V*^1/3^) which is related to the weight (*W*) through an allometric relationship with a 1/3 power scaling (Gollot et al., 2025).

A significant effect of density on juvenile growth rate was detected (ANOVA, *p* = 0.02) (Figure 1, Table 3). However, post hoc comparisons (Tukey test) revealed that only the contrast between the two extremes of population densities was statistically significant (densities of 1 vs. 7 individuals per cosm, *p* = 0.016). No individual reached maturity at the highest population density and we were not able to keep population density constant due to mortality. As a result we excluded this treatment from the statistical analysis of reproduction data. A possible decrease in reproduction with population density was detected (-43% between density 2 and density 5) with high inter-replicate variability (Tukey test : *p* = 0.051, Figure 1).

**Figure 1:**
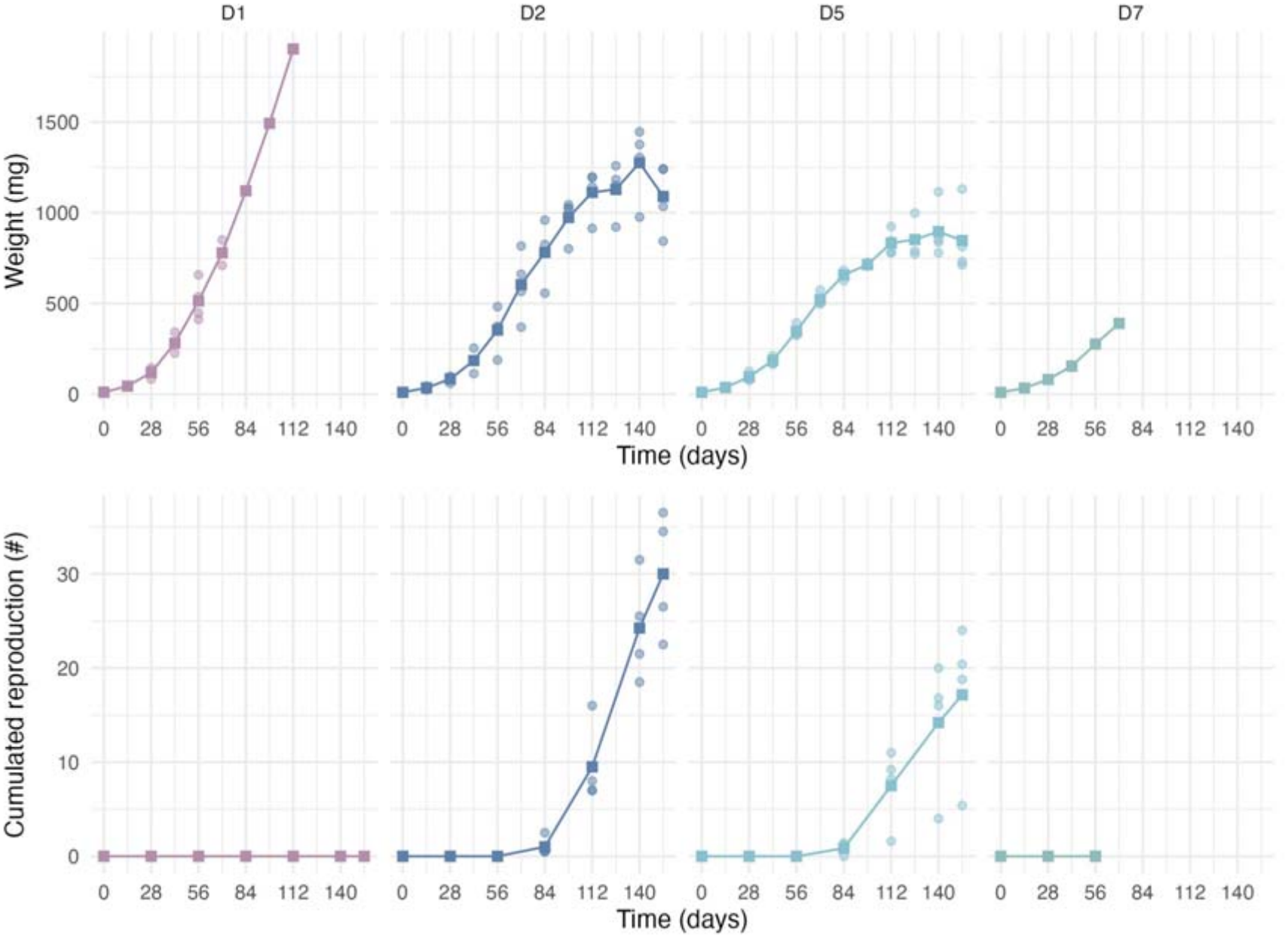
Growth curves and cumulative reproduction of earthworms across density treatments (cosm densities of 1, 2, 5, and 7 individuals). The cumulative reproduction corresponds to the mean cumulative number of cocoons produced per individual. Small points correspond to the mean weight of earthworm at the replicate level, bigger plain squares correspond to the mean weight at the condition level.

**Table 3:** Growth and reproduction properties of each condition of the density experiment.

| Condition | Average juvenile growth rate (mg<sup>1/3</sup>.d<sup>−1</sup>) | Average number of cocoons produced in 28 days per individual |
|---|---|---|
| D1 - one ind. | 0.0968 | 0 |
| D2 - two ind. | 0.0822 | 4.3 |
| D2 - two ind. (limiting food) | 0.0837 | 2.45 |
| D2b - two ind. (*ad libitum*) | 0.0758 | 2.1 |
| D7 - seven ind. | 0.0615 | - |

At the highest density (D7), one individual died in each replicate at different times (days 14, 28, 56, 70, and 84 depending on the replicate). The remaining individuals (*n* = 6 per replicate) survived until the end of the experiment (154 days). These replicates were excluded from the main analysis due to uncertainty regarding the exact timing of mortality.

Only two replicates yielded reproduction data in the D2b condition (density 2 with increased food supply), and these displayed contrasting dynamics (Figure 2). One replicate was monitored until day 154, whereas the second stopped at day 84, resulting in a visible discontinuity in cumulative reproduction after this time point. Prior to day 84, increasing food availability at constant density (D2b) resulted in only limited decreases in growth and similar reproduction compared with D2.

**Figure 2:**
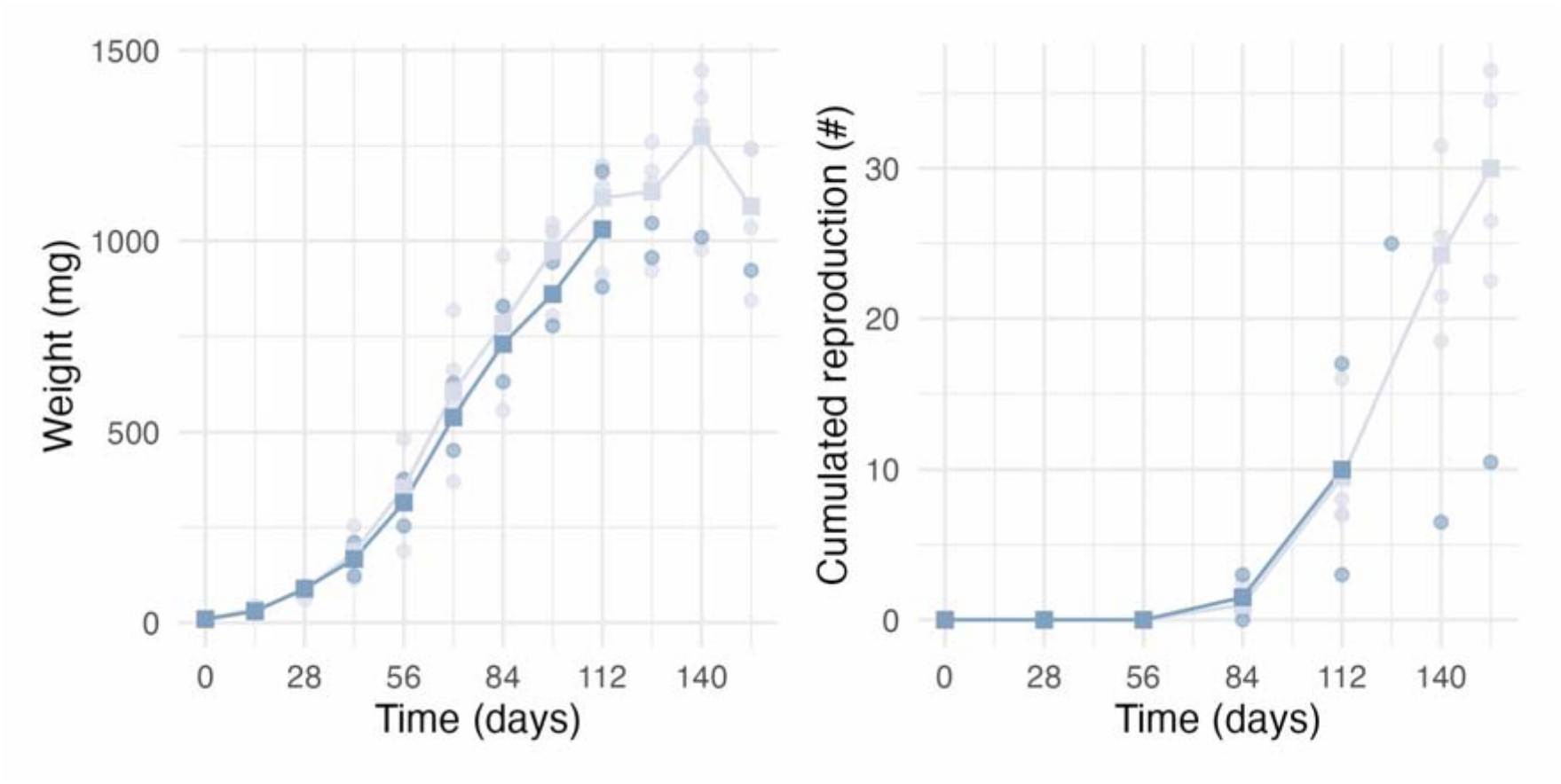
Comparison of growth curves and cumulative reproduction of earthworms under standard (D2, grey) and increased food supply (D2b, blue) at constant density (2 ind.). The cumulative reproduction corresponds to the mean cumulative number of cocoons produced per individual. Small points correspond to the mean weight of earthworm at the replicate level, bigger plain squares correspond to the mean weight at the condition level.

Overall, both growth and reproduction tends to decrease with increasing density.

### 3.2 DEB modeling

Calibration of all tested model formulations was achieved using three MCMC chains. Convergence diagnostics indicated satisfactory mixing and convergence overall, with chains converging toward similar posterior distributions and Gelman–Rubin statistics close to 1 (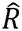; Supplementary Information Section 2). However, for some model formulations, posterior estimates of specific parameters approached the upper or lower bounds of their biologically constrained priors, suggesting limited parameter identifiability or weak support for these formulations. Model comparison based on BIC revealed substantial differences among formulations (Table 4; additional details in Supplementary Information Section 2).

**Table 4:** Tested models and their respective log-likelihood and BIC. L: Maximum surface-area-specific searching rate, W: Maximum structural-mass searching rate (Equation 3); Y : Hyperbolic functional response, K: Normalized hyperbolic functional response (Equation 5); F: No change in *κ*, C: Progressive change in *κ* once adulthood is reached (Equation 6); w: Reserve dependent to structure, e: Reserve independent to structure (Equation 7).

| Model | Log-likelihood | BIC | *Δ*BIC |
|---|---|---|---|
| W.Y.C.e | -247.6 | 551.5 | 505.5 |
| L.Y.C.e | -172.2 | 411.9 | 365.9 |
| L.Y.F.e | -107.9 | 283.3 | 237.3 |
| L.Y.F.w (DEB std.) | -49.5 | 160.8 | 114.8 |
| W.K.F.e | -35.5 | 127.3 | 81.3 |
| L.K.F.e | -18.8 | 99.5 | 53.5 |
| W.K.C.e | -9.6 | 92.2 | 46.2 |
| L.K.C.e | 13.6 | 46.0 | 0.0 |

Preliminary model comparisons supported the stepwise selection of candidate formulations. Models assuming a fixed allocation rule throughout the life cycle (F) systematically produced poorer fits and overestimated post-maturation growth in grouped adults, whereas formulations including a progressive transition in allocation after maturation (Equation 6, C) better reproduced the adult growth plateau (Supplementary information Section 2). Models using the classical hyperbolic functional response (Equation 5, Y) also yielded substantially higher BIC values than those using the normalized formulation (Equation 5, K), as predicted assimilation remained insufficient to reproduce observed growth trajectories across experiments. The formulation in which reserve contribution to fresh body mass scaled with structure (L.Y.F.w) was evaluated only once because this assumption was weakly supported by Bart2019_XP3. In this experiment, alternating between soil supplemented with horse dung and soil alone produced only limited changes in fresh body mass, whereas the structure-dependent formulation implied a stronger influence of reserve dynamics on body mass (Equation 7, w). Consistently, this formulation performed less well than those assuming that reserve contribution was independent of structural size (Equation 7, e). Subsequent comparisons therefore focused mainly on formulations combining a progressive allocation transition (Equation 6, C) with reserve independence (Equation 7, e), while retaining selected fixed energy allocation (F) formulations as reference models.

The two best-supported models shared three common characteristics: (i) a progressive change in energy allocation after maturation (Equation 6, C), (ii) a normalized hyperbolic functional response (Equation 5, K), and (iii) a formulation in which reserve contribution to fresh body mass was independent of structural size (Equation 7, e). The only difference between these two formulations concerned the scaling of the maximum searching rate, which was either structural-mass-specific (Equation 3, W) or surface-area-specific (Equation 3, L) : model W.K.C.e (BIC = 92.2) and model L.K.C.e (BIC = 46.0). whereas all other formulations had considerably higher BIC values (99-551).

Although the two best models had substantially different BIC values (*Δ*BIC = 46.2), both provided qualitatively similar predictions for most datasets. However, they greatly differed for the key experiment Bart2019_XP3, where earthworms were alternately fed with soil only and soil supplemented with horse dung. The model with a structural-mass-specific maximum searching rate (W.K.C.e) reproduced the observed growth trajectory more accurately during the final phase of the experiment. This difference was reflected by a lower weight RMSE for the W.K.C.e compared with L.K.C.e (0.035 vs. 0.071, respectively). Consequently, despite a higher overall BIC, W.K.C.e was retained for subsequent analyses because it provided a substantially better fit for Bart2019_XP3 while producing similar fits for the other experiments (Figure 3, see Supplementary Information Figure 2.28 for comparison).

**Figure 3:**
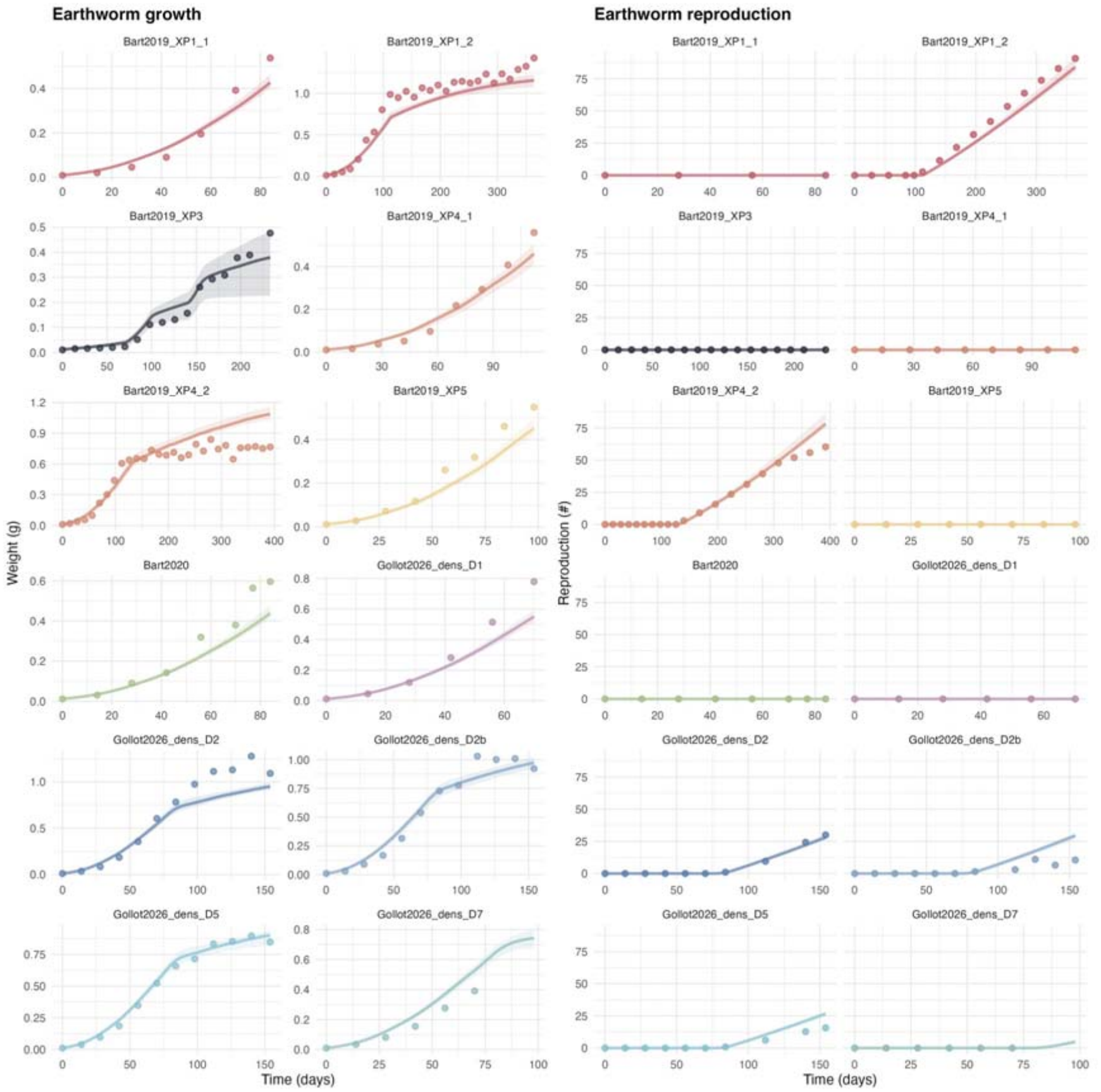
Observed and predicted growth and reproduction trajectories for each experiment obtained with the retained model (W.K.C.e). Points represent observed data, solid lines represent estimated model trajectories, and ribbons indicate the 95% credibility intervals.

Parameter estimates for the retained model are presented in Table 2. Parameter values were generally consistent between the structural-mass-specific vs the surface area-specific maximum searching rate formulations for the best model (W.K.C.e and L.K.C.e), with as expected, the main differences concerning the ingestion-related parameters 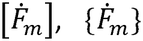 and *K*. For both formulations, posterior estimates of the maximum searching rate approached the upper bound of the prior distribution.

Although the retained model adequately reproduced the main growth and reproduction trajectories across experiments (Figure 3), some condition-specific deviations remained. For body mass, grouped individuals under low-food conditions (Bart2019_XP4_2) showed an overestimation of the adult plateau, whereas the adult plateau was well estimated for grouped individuals under high-food conditions (Bart2019_XP1_2). This pattern was also observed with the L.K.C.e model. In the density experiments at densities 2 and 5 (Gollot2026_D2 and Gollot2026_D5), the transition between juvenile growth and the adult plateau remained more abrupt in simulations than in observations, despite the introduction of a progressive allocation transition over the timescale parameter (*τ*). In contrast, this transition was more accurately reproduced for individuals at density 2 with increased food supply (Gollot2026_D2b).

For reproduction, the main deviations also corresponded to specific experimental conditions rather than to a general model bias. For grouped individuals under low-food conditions (Bart2019_XP4_2), observed reproduction decreased when density increased from three to six individuals per cosm, whereas the model predicted similar reproductive outputs between the two conditions. Reproduction was also slightly underestimated for grouped individuals at high-food conditions (Bart2019_XP1_2). For individuals at density 2 with increased food supply (Gollot2026_D2b), reproductive output was overestimated, with observed reproduction remaining substantially lower than predicted by the model.

The predicted-observed analysis was used to explore whether model fit showed consistent trends with temperature and density (Figure 4; Supplementary Information Tables 3.1 -3.6). These comparisons remain descriptive because the experimental factors were not orthogonal, particularly density and per-capita food availability.

**Figure 4:**
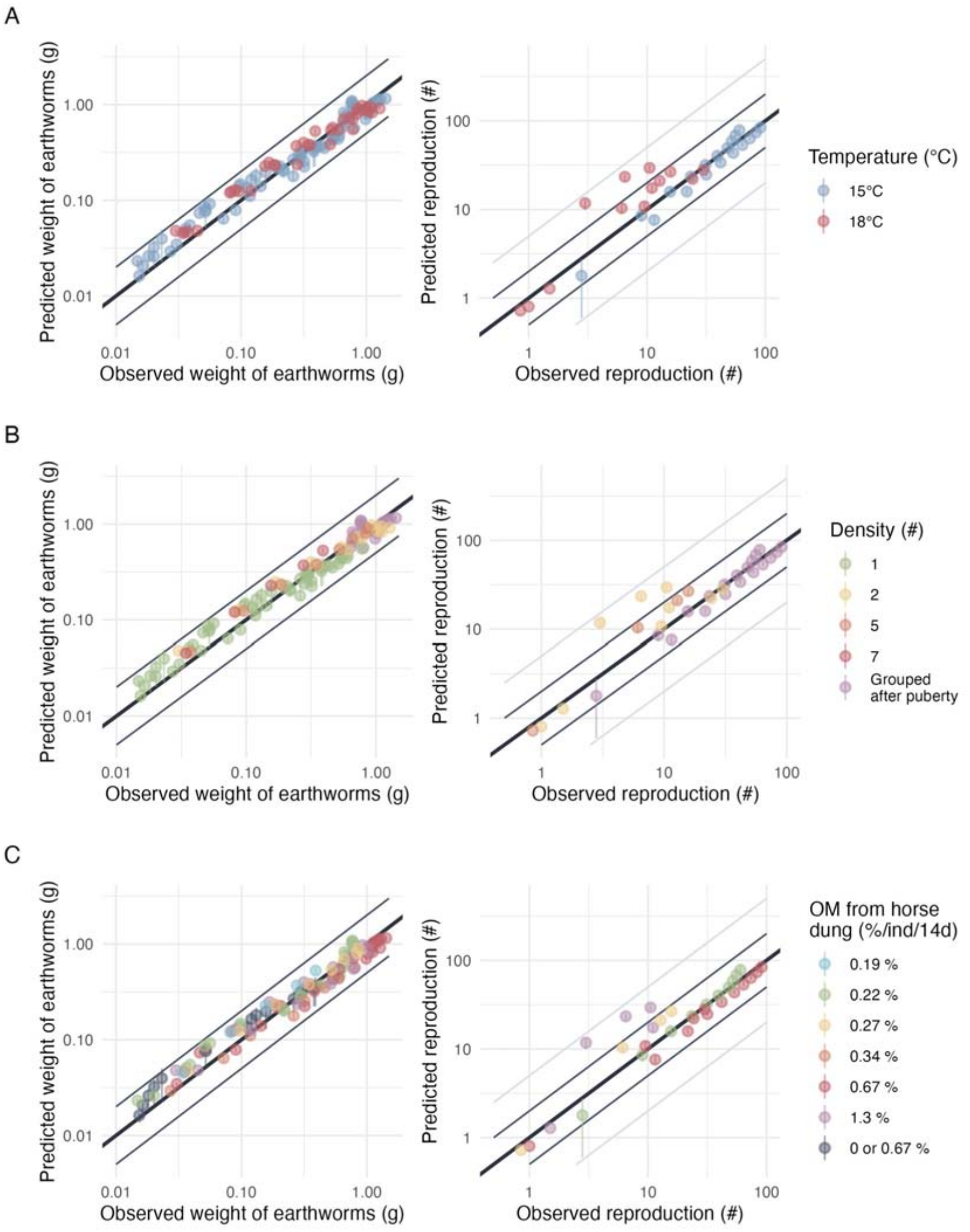
Predicted versus observed values of weight and reproduction according to different experimental conditions obtained with the best model (W.K.C.e). A: Experimental temperature; B: Density of individuals in the cosm; C: Grey and light-grey lines represent the 2-folds and 5-fold changes, respectively. The bold black line represents the identity line.

For body mass, fit quality was similar at 15 and 18 °C, with no clear temperature-specific bias. Across density treatments, fit quality varied without a strictly monotonic pattern, although the largest deviations were observed for juveniles at density 7, where body mass tended to be overestimated. Adult body mass was generally reproduced with limited bias across density conditions.

For reproduction, no general temperature-related pattern was identified, as the larger residuals at 18°C were mainly driven by specific experiments. Likewise, variation across density treatments was strongly experiment-dependent, with both over- and underestimation depending on the condition.

The global sensitivity analysis revealed that model outputs were strongly influenced by the parameters governing temperature correction when these were included in the analysis (Supplementary Information Figures 4.1, 4.2 and 4.3). Because *T*_ref_ is an arbitrary reference value used in the thermal correction, its high sensitivity was not interpreted biologically. Among the biologically meaningful thermal parameters, the temperature upper boundary (*T*_*H*_) contributed substantially to body mass, reserve energy, reproduction, and organic matter dynamics. Maturity-related endpoints remained primarily controlled by the juvenile allocation fraction (*κ*_*J*_), with additional contributions from thermal correction parameters. Differences between first-order and total-order indices indicated substantial interactions between temperature correction, energy allocation, and other physiological processes.

When temperature-related parameters were excluded, sensitivity patterns became more process-specific. Body mass, maturity, and reproduction were mainly governed by *κ*_*J*_, with juvenile body mass also influenced by *E*_*G*_, 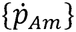, *d*_*V*_, and the ratio between 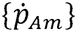 and 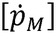. Reserve energy was primarily influenced by the energy conductance (*v*) and the surface-specific maximum assimilation rate 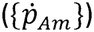. Total organic matter remaining in the cosm was mainly influenced by *κ*_*J*_, followed by 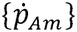, *E*_*G*_, and, to a lesser extent, 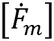, atio between 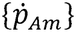 and 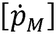, and *d*_*V*_. Overall, these results highlight the central role of energy allocation in life-history predictions, while environmental resource dynamics depend on a broader combination of allocation, assimilation, growth, and food-acquisition processes.

### 3.3 Case of isolated adults

The formulation maintaining the juvenile allocation fraction throughout adulthood (*κ*_*J*_) reproduced the observed growth trajectories of isolated adults more accurately than the formulation including a transition toward the adult allocation fraction (*κ*_*A*_), which systematically underestimated growth after maturation (Figure 5). This result suggests that isolated adults maintain growth patterns closer to those of juveniles than to those of grouped reproducing adults.

**Figure 5:**
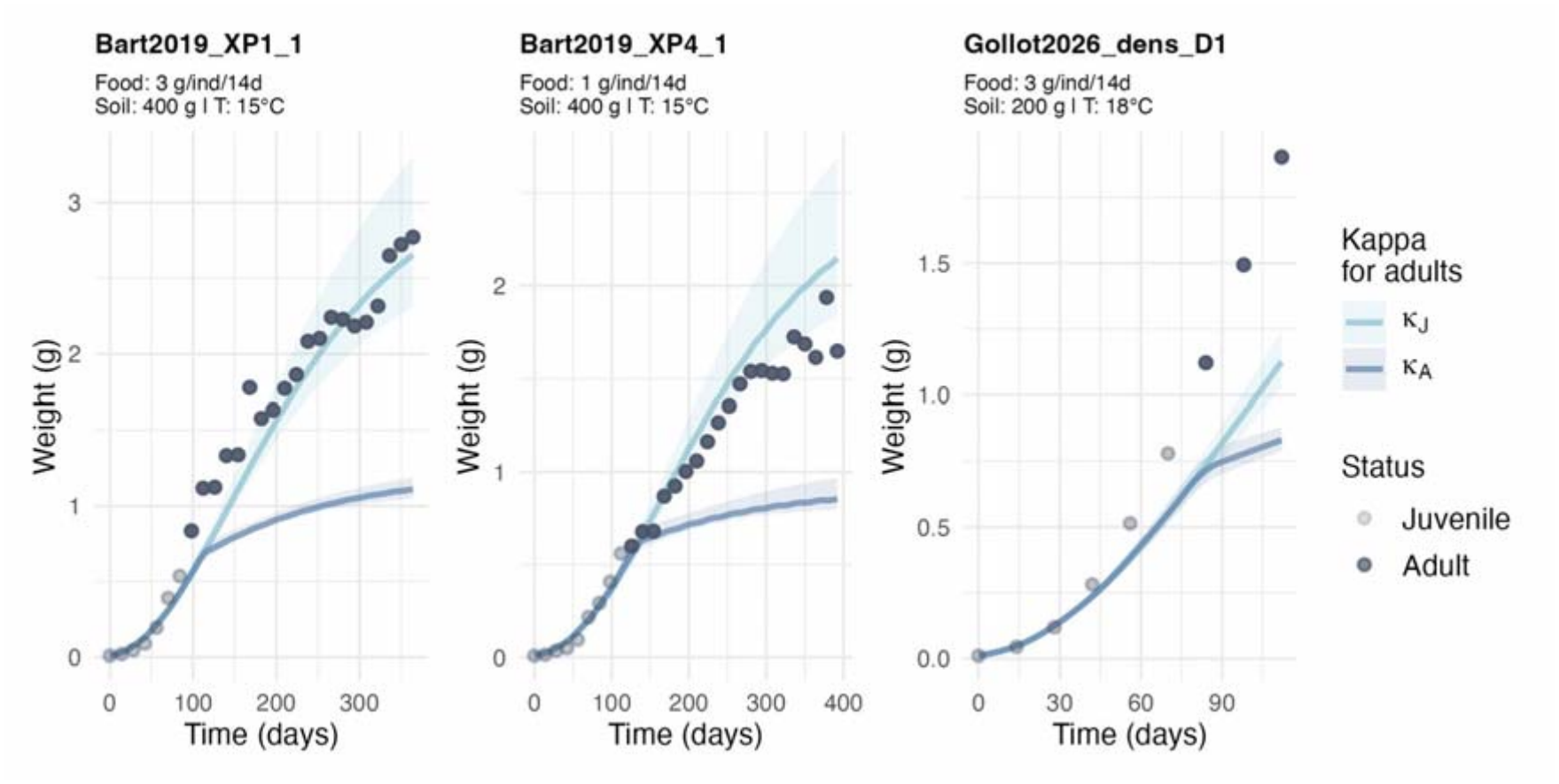
Observed and predicted growth trajectories for isolated adults simulated with the retained model (W.K.C.e) under formulations with either a constant juvenile allocation fraction (*κ*_*J*_, light blue lines) or a transition toward an adult allocation fraction (*κ*_*A*_, dark blue lines). Solid lines correspond to estimated model trajectories. Transparent points represent observations from the juvenile stage, whereas filled points represent observations from the adult stage.

However, despite the absence of observed cocoon production in isolated adults, both formulations still predicted a non-zero allocation of energy toward reproduction after maturation (see Supplementary Information Figure 2.30). This discrepancy highlights the need to further investigate the energetic fate of the reproduction flux not allocated to egg production. This energy may be redirected towards maturation maintenance or other physiological processes or may instead be required to maintain reproductive function itself. These alternative mechanisms are not adequately represented in the current model formulation.

## 4 Discussion

The present study combined literature datasets and new density-dependent experiments to develop a mechanistic DEB model for *A. caliginosa* linking growth, maturation, and reproduction to food availability and population density. By extending previous experiments to the juvenile stage under different density conditions, this work provides new insights into the mechanisms underlying density dependence in earthworms and their representation within a DEB framework.

### 4.1 Resource sharing and apparent density effects on growth and reproduction

The density experiment confirmed that increasing the number of individuals per cosm reduced juvenile growth, adult body mass, and reproductive output. However, because all microcosms received the same total amount of food irrespective of the number of individuals, increasing density simultaneously reduced food availability per individual. Under these experimental conditions, the observed reduction in performance therefore reflects primarily a resource-sharing effect rather than density dependence *sensu stricto*.

Consistent with this interpretation, the DEB model reproduced juvenile growth without an explicit density-dependent process, as treatment differences emerged from variation in per-capita access to organic matter. Model simulations further supported this interpretation, showing lower food availability and functional response at higher densities (Figure 6), and indicating that differences in resource acquisition explained much of the variation in growth and maturation among treatments. The predicted-observed analysis did not reveal a monotonic decline in fit quality with density. However, the largest deviations were observed at the highest juvenile density (D7), where body mass tended to be overestimated. This discrepancy may reflect the assumption of homogeneous individuals and equal resource sharing within each cosm. In every D7 replicate, one individual remained consistently smaller than the others and eventually died, thereby lowering the observed mean body mass relative to the homogeneous trajectory predicted by the model. This suggests that, under high-density conditions, individual heterogeneity and asymmetric access to resources may become important, even though resource sharing explains the overall density-related pattern.

**Figure 6:**
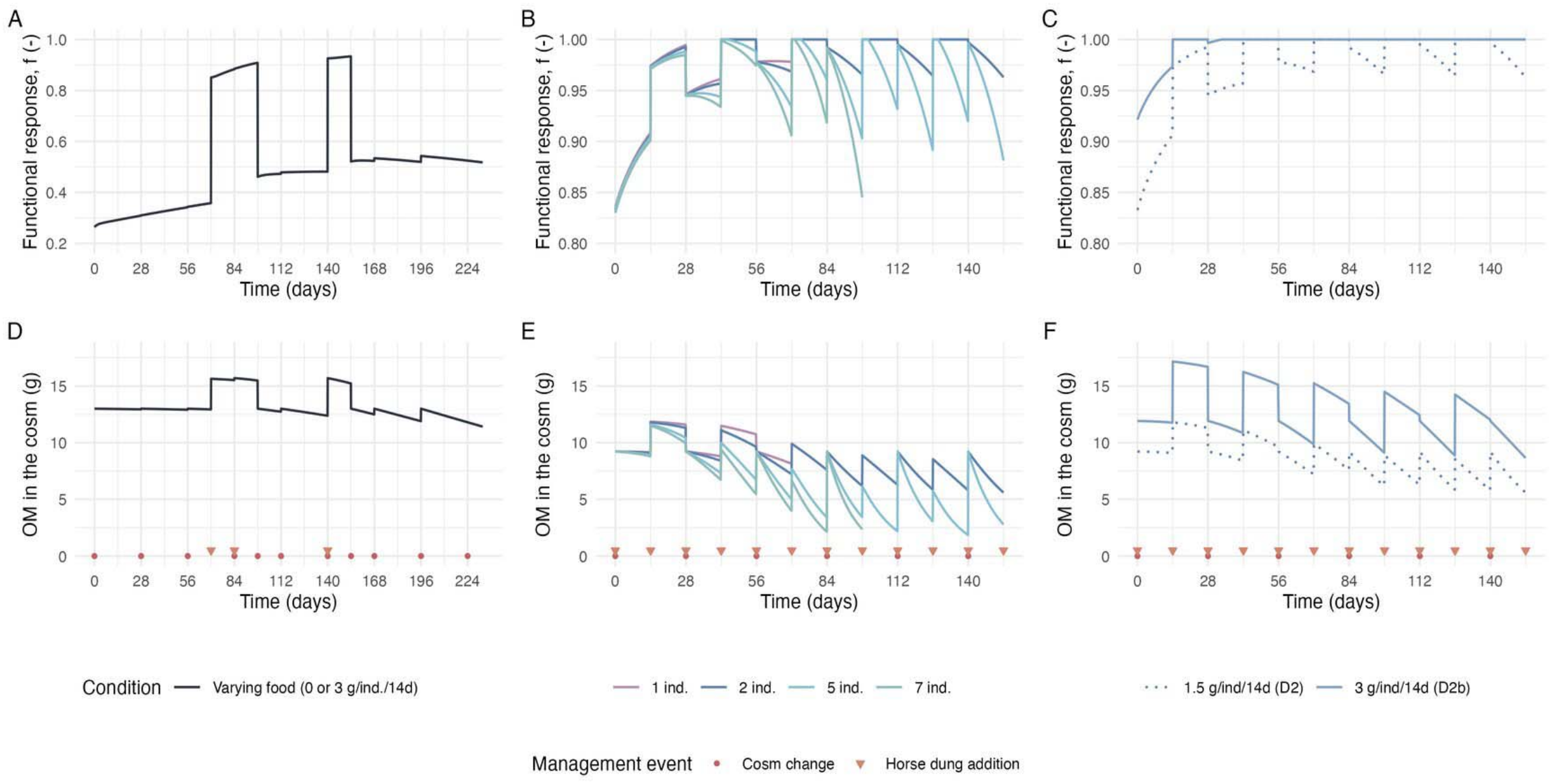
Predicted functional response and total organic matter in the cosm (model W.K.C.e). Panels A and D represent Bart2019_XP3, in which earthworms were kept individually under alternating soil-only and soil-plus-horse-dung feeding conditions. Panels B and E represent the density experiment, with treatments differing in the number of individuals per cosm (D1, D2, D5, and D7), while panels C and F represent treatments differing only in horse dung input at constant density (D2 and D2b). In the density experiment, cosms were renewed every 28 days, with soil replacement and fresh horse dung addition, and additional horse dung was supplied 14 days after each renewal.

This result differs somewhat from previous earthworm studies that reported density-dependent effects even under apparently non-limiting food conditions. For example, Klok (2007) observed delayed maturation and reduced cocoon production at high densities despite surplus food availability and interpreted these effects as reduced ingestion caused by spatial interference among individuals. Similarly, Rakel et al. (2020) reproduced density-related reductions in growth in *E. fetida* through crowding effects affecting food acquisition. In contrast, the present results indicate that much of the variation observed here can be explained without invoking an explicit crowding effect, suggesting that reduced access to food was the dominant mechanism under our experimental conditions.

The comparison between D2 (food restriction conditions) and D2b (*ad libitum* conditions) provides additional support for this interpretation. Doubling food input at density 2 produced only limited increases in growth and reproduction despite substantially greater horse dung availability. Model simulations indicate that the functional response in D2 was already close to saturation (*f* ≈ 1), implying that additional food yielded little energetic benefit (Figure 6). Under these conditions, D2 may already approximate *ad libitum* feeding, making D2b of limited physiological benefit despite greater food supply. Moreover, because the cosms were renewed every 28 days, the remaining organic matter was periodically removed and reset, particularly reducing the excess organic matter accumulated in D2b. Cosm renewal therefore limited the persistence of differences in resource availability between treatments. Overall, once food acquisition approaches saturation, increasing organic matter input does not necessarily translate into greater assimilation and may instead alter the physical or microbial environment of the cosm. From a practical perspective, these results also suggest that standard feeding conditions similar to D2 (3 g/ind/14 days) may already be sufficient to maintain near-maximal growth and reproduction, while requiring substantially less horse dung.

Although the present design does not allow complete separation of resource-mediated and density-dependent effects, it highlights the importance of explicitly accounting for per-capita food availability when interpreting earthworm density experiments. Future experiments manipulating density while maintaining equivalent per-capita food conditions (e.g., a high-density treatment with *ad libitum* food availability) would help determine whether crowding effects independent of resource limitation emerge in *A. caliginosa*.

The density experiments conducted here also improve the estimation of age at maturity compared with previous experimental designs. In Bart et al. (2020), individuals were isolated during the juvenile stage and paired only once adulthood was visually detected. Because maturity checks occurred at discrete time intervals, the true age at maturity may have been overestimated by up to one observation interval. In contrast, earthworms in the present density experiment were maintained in groups from the beginning of the experiment, ensuring continuous reproductive opportunity once maturity was reached. This design removes the observational delay between physiological maturation and effective reproduction and therefore provides more reliable data for calibrating life-history transitions within the DEB model.

### 4.2 Energy assimilation and functional response

A major objective of this study was to mechanistically relate the functional response (*f*) to the quantity and quality of organic matter available in the environment. Unlike several previous earthworm DEB studies such as Rakel et al. (2020) and Gergs et al. (2022), where the functional response was estimated independently for each experiment, the present model explicitly links assimilated energy to measurable environmental variables, namely the amounts of horse dung and soil organic matter present in the cosm.

The model comparison strongly supported formulations using a normalized hyperbolic function relating ingestion to the functional response. In classical hyperbolic formulations (David et al., 2018; Gergs et al., 2022; Kooijman, 2009), the functional response asymptotically approaches 1 but never reaches it even when ingestion reaches its maximum value. The normalized formulation avoids this inconsistency by constraining the function between 0 and 1 while maintaining a flexible curvature through parameter *K*.

The results also support a strong difference in energetic quality between horse dung and soil organic matter. The low estimated value of *r*_*OM*_ (0.03) indicates that soil organic matter contributed little to assimilated energy relative to horse dung, consistent with the negligible growth observed under soil-only conditions in Bart2019_XP3 (Figure 6). Such low energetic contribution of soil organic matter likely reflects the limited accessibility and digestibility of native soil carbon relative to fresh organic amendments. Differences in biochemical quality and decomposability among organic matter sources are well documented in soils, with fresh organic amendments generally providing more labile and energetically accessible compounds than stabilized soil organic matter (Lorenz et al., 2024).

Nevertheless, quantifying ingestion and assimilation in endogeic earthworms remains particularly difficult because these organisms live directly within their food matrix. Unlike aquatic or surface-feeding organisms, ingestion cannot easily be measured without disturbing the animals and modifying their behaviour. Consequently, most available estimates rely on indirect approaches such as defecation rates, gut transit measurements, or nitrogen assimilation efficiencies. For example, Barley (1959) showed that smaller *A. caliginosa* individuals ingesting proportionally more material than heavier ones. Similarly, Whalen & Parmelee (1999) estimated organic matter consumption indirectly from nitrogen assimilation efficiencies, while Taylor & Taylor (2014) used fungal spores as natural tracers to estimate gut transit time and daily egestion rates. Together, these studies illustrate that energy acquisition in earthworms results from multiple interacting processes, including burrowing activity, ingestion, digestion, gut transit, and assimilation efficiency. Consequently, the effective acquisition of assimilable energy may not scale solely with structural surface area.

Experiment Bart2019_XP3 was particularly informative in this regard because earthworms were alternately maintained on soil alone and on soil supplemented with horse dung. This experimental condition generated strong temporal variations in both the quantity and quality of available organic matter, providing a stringent test of how food acquisition should scale with body size under changing feeding conditions. Under these circumstances, the formulation in which the maximum searching rate scaled with structural mass provided a better fit than the formulation based on structural surface area. However, this result should be interpreted cautiously. The estimated value of 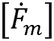 reached approximately 4 g_soil_.d^-1^.g_worm_^-1^, which is far above available estimates of soil processing rates. For instance, Barley (1959) reported defecation rates of approximately 0.32 g dry faeces g^-1^ (fresh weigh).d^-1^ in small individuals and 0.22 g dry faeces g^-1^ (fresh weight).d^-1^ in larger individuals. Interpreted literally, the estimated 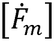 would therefore imply unrealistically high soil ingestion rates. This discrepancy suggests that 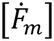 should not be interpreted as a direct measure of ingestion capacity. In the current formulation, ingestion depends on the average organic matter density in the cosm, whereas earthworms may selectively exploit organic-rich microsites, mucus-enriched soil, microbial biomass, or partially decomposed dung particles rather than processing soil homogeneously. In addition, the energetic value of horse dung was fixed from experimental calorimetric measurement (Chastain, 2022; Sahu et al., 2016), although its actual assimilable energy may vary with decomposition state and microbial activity.

Compared with Gergs et al. (2022), the present model yielded markedly different parameter estimates, particularly for the maximum surface-area-specific assimilation rate, 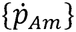, and the maximum ingestion rate, 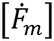. However, these parameters cannot be compared independently of the relationship between structural length and fresh body mass. The two formulations also differ in the initial energy allocated to each cocoon, estimated at 131 J by Gergs et al. (2022) and 57.8 J in the present model. For a 0.5 g earthworm under *ad libitum* feeding, the resulting maximum assimilation fluxes are approximately 146 J·d^-1^ in the present model and 106 J·d^-1^ in Gergs et al. (2022). These differences highlight the importance of evaluating DEB parameterizations not only from their fit to life-history data, but also from their consistency with independent physiological measurements and the amount of energy available in the experimental system. In contrast, the present model did not include the movement module describing the effect of soil moisture on earthworm movement and food acquisition of Gergs et al. (2022). This choice was justified by the experimental context, as the datasets used here were generated under controlled and constant soil and moisture conditions. In addition, the raw data underlying the moisture-dependent movement experiments of Gergs et al. (2022) were not available, and the published information on the experimental design and soil properties was insufficient to reliably re-implement and recalibrate this module. Consequently, the present model focused on the processes directly supported by the available data, namely energy acquisition from organic matter, growth, maturation, reproduction, and density-related resource sharing.

Parameter compensation and identifiability issues are common in DEB model calibration, particularly for ingestion- and assimilation-related parameters that integrate multiple physiological processes (Lika & Kooijman, 2011). In the present model, this issue is particularly relevant for the parameters governing energy acquisition. The digestion efficiency (*κ*_*X*_) was fixed based on nitrogen assimilation efficiencies reported by Whalen & Parmelee (1999), but this value remains uncertain and may vary with the type and quality of ingested organic matter. Moreover, *κ*_*X*_ is mathematically closely linked to the maximum searching rate 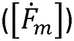, since both parameters determine the amount of energy ultimately assimilated from ingested material. As a result, these parameters may partly compensate each other during calibration. Consistent with this interpretation, a strong posterior correlation was observed between 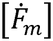 and the slope of the normalized hyperbolic functional response, *K* (Supplementary Information Figure 2.16 & Figure 2.17), indicating that the maximum searching rate and the curvature of the functional response also partly compensate each other.

Together, these results suggest that 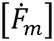, *κ*_*X*_, and *K* should be interpreted cautiously as coupled descriptors of overall energy acquisition rather than as independent direct measurements of ingestion, digestion, or assimilation processes. This highlights the need for additional experimental data on ingestion, egestion, gut transit time, organic matter selection, and digestion efficiency to better constrain the mechanistic link between environmental organic matter and assimilated energy. The sensitivity analysis further showed that uncertainty in energy acquisition propagates beyond individual-level endpoints to environmental resource dynamics. Under the selected scenario, the amount of organic matter remaining in the cosm was influenced by several parameters governing allocation, assimilation, growth, and food acquisition, notably the fraction of energy allocated to soma during the juvenile phase (*κ*_*J*_), the surface-specific maximum assimilation rate 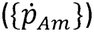, the cost of structure (*E*_*G*_), the structure weight-specific maximum searching rate 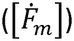, and the ratio between 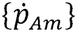 and 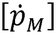. This broad sensitivity profile indicates that organic matter depletion integrates both resource acquisition and the resulting energetic demand of the organism, rather than reflecting ingestion alone.

The present results also suggest that reserve contribution to fresh body mass is likely to be very limited. The formulation assuming reserve mass independent of structural size consistently outperformed alternatives where reserve contribution scaled proportionally with structure. Similar formulations have been used in other DEB applications to better represent body mass dynamics under variable feeding conditions (Dortel et al., 2020). In addition, experiment Bart2019_XP3 showed little decrease in fresh body mass during periods where reserves were expected to decline, suggesting that reserve depletion contributes only weakly to total wet mass under the tested conditions.

### 4.3 Energy allocation and the *κ*-rule

The model comparison strongly supported formulations including a progressive transition in energy allocation after maturation. Models assuming a fixed allocation rule throughout the life cycle systematically produced poorer fits and resulted in unrealistic estimates for the energy content of cocoons. In contrast, introducing a gradual transition in allocation over a characteristic timescale *τ* substantially improved model performance. The low estimated somatic maintenance costs were also consistent with the assumption of negligible maintenance during growth proposed by Bart et al. (2019), although the present formulation retained maintenance processes within the DEB framework.

Previous earthworm models have proposed different explanations for the reduction in growth observed after maturation or grouping. Johnston et al. (2014) argued that reproduction should take priority over growth in adults and therefore rejected the standard DEB assumption of a constant allocation fraction. Similarly, the energy-based model developed by Bart et al. (2019) assumed that energy was primarily allocated to reproduction in grouped adults, consistent with the contrasting growth trajectories observed between isolated and reproducing individuals. In contrast, Rakel et al. (2020) showed that the standard DEB model could reproduce growth and reproduction in *E. fetida* when competition for resources and crowding effects were explicitly represented. More recently, Gergs et al. (2022) reproduced the growth plateau observed when adults were grouped by introducing different functional response values between juvenile and grouped-adult phases, effectively modifying energy assimilation after grouping. These approaches therefore differ in whether reduced adult growth is represented through changes in energy acquisition, allocation, or both.

Our results suggest that a strictly constant allocation fraction does not capture the observed dynamics. The *κ*_*J*_ estimated value of 0.98 [0.97–0.99] indicates that nearly all mobilized energy is allocated to soma during the juvenile stage as hypothesized by Bart et al. (2019). In contrast, this fraction decreases to 0.71 [0.63 ; 0.76] in adults, highlighting a substantial shift in energy allocation following maturation. This shift seems to be progressive transition introduced here allowed the model to better reproduce the smoother growth trajectories observed in the new density experiments, where juveniles were maintained in groups from the beginning of the experiment. In contrast, experiments from Bart (2019) displayed a sharper transition between juvenile growth and adult plateau, likely because adults were grouped only after maturity had been detected. Consequently, some individuals could remain isolated after reaching physiological maturity, delaying the onset of reproductive interactions. In the present model, this situation is represented by maintaining the juvenile allocation fraction (*κ*_*J*_) until grouping occurs, after which a progressive transition toward the adult allocation fraction (*κ*_*A*_) is initiated. Importantly, the success of this formulation does not exclude changes in resource acquisition after grouping, but indicates that changes in allocation provide a better description of the available growth and reproduction data within the tested model formulations.

More generally, these results are consistent with the view that energy allocation may shift during ontogeny as organisms transition from growth-dominated juvenile stages to reproductive adult stages. Such stage-dependent allocation patterns have been documented in other organisms, for instance in *D. magna*, where age affects the balance between somatic growth and reproductive investment (Glazier & Calow, 1992). These shifts also fit within the broader framework of life-history trade-offs, in which organisms allocate limited resources among competing functions such as growth, maintenance, and reproduction (Zera & Harshman, 2001). In *A. caliginosa*, the progressive transition in *κ* may therefore reflect both physiological changes associated with maturation and delays associated with the establishment of reproductive interactions.

The sensitivity analysis further highlighted the importance of allocation, with *κ*_*J*_ strongly influencing body mass, maturity, and reproduction when temperature-related parameters were excluded. However, this sensitivity does not independently demonstrate a physiological change in *κ*. Rather, the inferred allocation transition represents a mechanistic hypothesis supported by the comparison of alternative formulations, whose physiological basis remains to be investigated.

Simulations of isolated adults highlighted limitations in the current representation of post-maturation energy allocation. Maintaining the juvenile allocation fraction throughout adulthood for the isolated adults (*κ*_*J*_) reproduced the observed growth trajectories more accurately than introducing a transition toward the adult allocation fraction (*κ*_*A*_), which systematically underestimated growth after maturation. However, both formulations predicted a non-zero reproductive flux despite the absence of observed cocoon production. This raises the question of whether energy normally allocated to reproduction can be redirected towards somatic growth, reserve accumulation, or increased maturity maintenance costs, reflecting plasticity in energy allocation, or whether it is instead dissipated when reproductive opportunities are absent. Distinguishing these alternatives would require additional information on reserve dynamics and reproductive energy expenditure.

Although the frequency of prolonged adult isolation under natural conditions remains uncertain, such situations cannot be excluded, particularly at low local population densities or when encounters between reproductive partners are limited. Isolated-adult experiments therefore provide valuable information on the relationship between physiological maturity and reproductive activity. Their main contribution here is to help distinguish the energetic consequences of maturation from those associated with the establishment of reproductive interactions.

### 4.4 Model limitations and perspectives

Despite generally good agreement between simulations and observations, some systematic discrepancies remained. Growth plateaus were under or overestimated in some grouped adult experiments, and the transition between juvenile and adult growth remained more abrupt in several density treatments than in observations.

The model also did not reproduce the reduction in reproductive output observed for grouped individuals under low-food conditions (Bart2019_XP4_2) when density increased from three to six individuals per cosm under non-*ad libitum* feeding conditions. However, this effect was observed in only a single experimental condition, preventing robust incorporation of an explicit density-dependent reproductive process into the model. Reproductive output was also overestimated for individuals at density 2 with increased food supply (Gollot2026_D2b), where observed reproduction remained lower than predicted despite high food availability. This suggests that increasing food availability does not necessarily translate into proportional increases in reproduction and that additional processes, such as reproductive timing, individual variability, or microenvironmental effects, may influence cocoon production. As discussed above, the underestimation of juvenile growth at high population densities suggests that the assumption of homogeneous resource sharing may be too simplistic.

Overall, these discrepancies likely reflect processes that are not explicitly represented in the current formulation. First, effects of density may not be exclusively mediated by resource limitation. Behavioural interactions, spatial interference, or asymmetric competition may influence ingestion and reproduction. Second, variability among individuals in maturation timing may smooth the population-level transition between juvenile and adult stages, whereas the current model assumes homogeneous transition dynamics. Third, the quantification of ingestion and assimilation processes in endogeic earthworms remains highly uncertain because individuals feed directly within the soil matrix. Consequently, the ingestion-related parameters likely integrate multiple processes, including soil exploration, ingestion, digestion, gut transit, and assimilation efficiency.

The sensitivity analysis also highlighted the strong influence of temperature correction on model predictions. When thermal parameters were included, *T*_ref_ and *T*_*H*_ dominated the sensitivity of most endpoints, and total-order indices were frequently much larger than first-order indices. This indicates substantial interactions between temperature correction, energy allocation, and other physiological processes. Accurate characterization of thermal dependence is therefore essential before applying the model across variable temperature regimes.

Future work should therefore focus on improving the mechanistic representation of energy acquisition and the thermal dependence of physiological rates in earthworms. In particular, experiments manipulating both the quantity and energetic quality of organic matter sources would help disentangle the respective roles of food quantity, food quality, and resource accessibility. Characterizing the energetic value of different organic amendments and soil organic matter fractions could further improve the mechanistic representation of assimilation processes and the estimation of functional response parameters. Simultaneous monitoring of organic matter depletion, ingestion, defecation, and cocoon production would also provide valuable constraints for assimilation-related parameters and the functional response.

## 5 Conclusion

This study developed a Dynamic Energy Budget model for *A. caliginosa* integrating the effects of food availability, organic matter quality, and population density on growth, maturation, and reproduction. By combining literature datasets with new density experiments performed from the juvenile stage onward, the model was calibrated across a broader range of life stages and environmental conditions than previous earthworm bioenergetic and DEB studies.

The results indicate that reduced juvenile growth at higher densities can largely be explained by lower per-capita resource availability and food acquisition, without requiring an explicit density-dependent effect on energy assimilation. In contrast, the best-performing formulations also showed that post-maturation energy allocation cannot be adequately described by a strictly constant allocation rule throughout the life cycle. Introducing a progressive transition in energy allocation after maturation substantially improved the description of adult growth and reproduction trajectories, suggesting that reproductive opportunities shape energetic allocation in adult earthworms.

A major contribution of this work is the mechanistic linkage established between the functional response and environmental organic matter availability. The model explicitly distinguishes the energetic contribution of horse dung and soil organic matter, highlighting the limited assimilable energetic value of native soil organic matter relative to fresh organic amendments. The study also emphasizes the methodological difficulties associated with quantifying ingestion and assimilation processes in endogeic earthworms, which remain important limitations for mechanistic modelling approaches.

Overall, the proposed framework improves the ecological realism of DEB modelling for soil invertebrates by strengthening the links between environmental variability and individual energetics. This work provides a robust basis for future developments integrating multiple stressors, including pesticides and climate-related constraints, within DEB-TKTD modelling approaches for earthworms.

## Acknowledgments

The authors thank, A. Bamière, V. Etievant, L. Frattaroli and C. A. T. Sarr for their technical support.

