## Supplementary Information for "Predicting Energy Assimilation from Ressource Quantity and Quality: A Mechanistic DEB Approach for *A. caliginosa*"

### Table of contents



| | | |
|---|---|---|
| **1** | **Earthworm culture** | **3** |
| 1.1 | Breeding soil | 3 |
| 1.2 | DNA barcoding | 3 |
| **2** | **Models** | **5** |
| 2.1 | Model State and variables | 5 |
| 2.2 | Standard DEB model | 7 |
| 2.3 | Priors used | 10 |
| 2.4 | Model L.Y.F.w | 11 |
| 2.5 | Model L.Y.F.e | 14 |
| 2.6 | Model L.K.F.e | 16 |
| 2.7 | Model W.K.F.e | 19 |
| 2.8 | Model W.Y.C.e | 22 |
| 2.9 | Model W.K.C.e | 25 |
| 2.10 | Model L.Y.C.e | 32 |
| 2.11 | Model L.K.C.e | 34 |
| 2.12 | Summary | 39 |
| 2.13 | Isolated adults | 42 |
| **3** | **Trends over experimental conditions** | **43** |
| **4** | **Sensitivity analysis of best model** | **46** |
| **5** | **References** | **50** |

### 1 Earthworm culture

#### 1.1 Breeding soil

The soil used in the culture of earthworms is collected from the top 10 cm of a meadow in Versailles called “Les Closeaux”. It is then dried then milled at < 2 mm.

Table 1.1: **Main characteristics of the breeding soil from Versailles.** Table from Bart et al. (2017).

| Characteristics | Value |
| --- | --- |
| Clay ( < 2 µm, g/kg) | 226.0 |
| Fine silt (2-20 µm, g/kg) | 174.1 |
| Coarse silt (20-50 µm, g/kg) | 298.9 |
| Fine sand (50-200 µm, g/kg) | 239.1 |
| Coarse sand (200-2000 µm, g/kg) | 47.9 |
| $CaCO_3$ total (g/kg) | 23.3 |
| Organic matter (g/kg) | 32.6 |
| $P_2O_5$ (g/kg) | 0.1 |
| Organic carbon (g/kg) | 18.9 |
| Total nitrogen (N) (g/kg) | 1.5 |
| C/N | 12.5 |
| pH | 7.5 |
| Total $Cu$ (mg/kg) | 25.2 |

#### 1.2 DNA barcoding

*Aporrectodea caliginosa* is a cryptic species complex comprising three lineages. Our earthworm culture is known to include individuals from two closely related lineages (2 and 3, see **?@fig-DNABC**). While these lineages could potentially exhibit differences in sensitivity, previous research on *Gammarus roeselii* has shown that tolerance within cryptic species complexes is not always lineage dependent (Kabus et al., 2024).

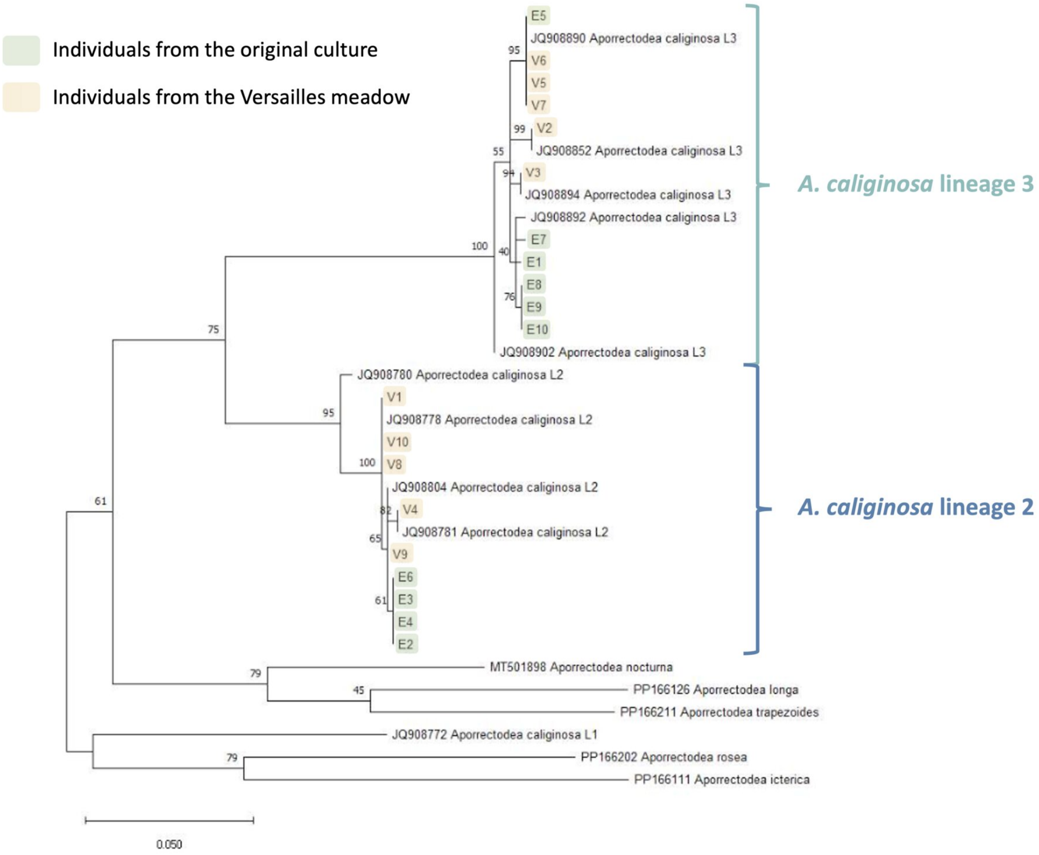


Figure 1.1: Results of the DNA barcoding of 10 individuals from the culture (highlighted in green)

The phylogenetic tree was realised thanks to maximum likelyhood bootstrap method (1000 simulations) with the Tamura-Nei model (nucleotides). Bootstrap frequency is indicated on each branch.

### 2 Models

#### 2.1 Model State and variables

Table 2.1: **Model state and intermediate variables.**

| Symbol | Description | Unit |
|---|---|---|
| **Environmental state variables** | | |
| $OM_{horse}$ | Horse dung organic matter mass | $\mathrm{g_{OM}}$ |
| $OM_{soil}$ | Soil organic matter mass | $\mathrm{g_{OM}}$ |
| $W_{soil}$ | Dry mass of soil in the cosm | $\mathrm{g_{soil}}$ |
| $W_{cosm}$ | Dry mass of matter in the cosm | $\mathrm{g_{soil}}$ |
| **Organism state variables** | | |
| $E$ | Energy reserve | J |
| $E_h$ | Maturity | J |
| $L$ | Volumetric structural length | cm |
| $R$ | Cumulated reproduction | # |
| $W_w$ | Wet weight | g |
| **Intermediate variables** | | |
| $E_m$ | $\dfrac{\{\dot{p}_{Am}\}}{v}$ | $\mathrm{J.cm^{-1}}$ |
| $f$ | Scaled functional response | $-$ |
| $g$ | $\dfrac{[E_G]}{\kappa_{real} E_m}$ | $\mathrm{cm^{-2}}$ |
| $\dot{k}_M$ | $\dfrac{[\dot{p}_M]_t}{[E_G]}$ | $\mathrm{d^{-1}}$ |
| $\kappa_{real}$ | Allocation fraction to soma | $-$ |
| $L_m$ | $\dfrac{v_t}{\dot{k}_M g}$ | cm |
| $\dot{OM}_{out}^{horse}$ | Rate of consumption of horse dung organic matter | $\mathrm{g_{OM}.d^{-1}}$ |
| $\dot{OM}_{out}^{soil}$ | Rate of consumption of soil organic matter | $\mathrm{g_{OM}.d^{-1}}$ |

| Symbol | Description | Unit |
| --- | --- | --- |
| $\dot{p}_C$ | Flux of mobilized energy from reserve | $J.d^{-1}$ |
| $\dot{p}_R$ | Energy flux allocated to maturity / reproduction | $J.d^{-1}$ |
| $\dot{Q}_{f,max}$ | Maximum rate of ingested energy | $J.d^{-1}$ |
| $\dot{Q}_{matter}$ | Rate of matter ingestion | $J.d^{-1}$ |
| $\dot{Q}_{matter,max}$ | Maximum rate of matter ingestion | $J.d^{-1}$ |
| $\dot{Q}_{horse}$ | Rate of horse dung organic matter ingestion | $J.d^{-1}$ |
| $\dot{Q}_{soil}$ | Rate of soil organic matter ingestion | $J.d^{-1}$ |
| $\dot{Q}_f^{horse}$ | Rate of energy ingested through horse dung | $J.d^{-1}$ |
| $\dot{Q}_f^{soil}$ | Rate of energy ingested through soil | $J.d^{-1}$ |

#### 2.2 Standard DEB model

**Reserve energy dynamic**

$$\frac{\mathrm{d}E}{\mathrm{d}t} = \frac{\{\dot{p}_{Am}\}_T}{L} \ \left( f - \frac{E \ \nu_T}{\{\dot{p}_{Am}\}_T} \right)$$

with :

- $E$ : Energy in the reserve ($J$)
- $\{\dot{p}_{Am}\}_T$ : maximal surface-specific assimilation rate at temperature $T_{exp}$ ($\mathrm{J.d^{-1}.cm^{-2}}$)
- $f$ : functional response (-)
- $\nu_T$ : Energy conductance at temperature $T_{exp}$ ($cm.d^{-1}$)

**Growth**

$$\frac{\mathrm{d}L}{\mathrm{d}t} = \frac{\nu_T}{3 \ (\frac{E}{E_m} + g)} \left( \frac{E}{E_m} - \frac{L}{L_m} \right)$$

$$\begin{aligned}
\dot{k}_M &= \frac{[\dot{p}_M]_T}{[E_G]} \\
E_m &= \frac{\{\dot{p}_{Am}\}_T}{\nu_T} \\
g &= \frac{[E_G]}{\kappa \ E_m} \\
L_m &= \frac{\nu_T}{\dot{k}_M \ g}
\end{aligned}$$

with :

- $L$ : Structural volumetric length ($cm$)
- $[\dot{p}_M]_T$ : Volume-specific maintenance rate at temperature $T_{exp}$ ($J.d^{-1}.cm^{-3}$)
- $[E_G]$ : Volume-specific cost for structure ($J.cm^{-3}$)
- $\kappa$ : Energy allocation fraction to soma (-)
- $\dot{k}_M$ : coefficient de maintenance somatique ($\mathrm{d}^{-1}$)
- $E_m$ : maximum reserve (J)
- $L_m$ : maximal structural length (cm)
- $g$ : energy investment ratio (-)

$$W_W = L^3 \left(1 + \frac{E}{E_m} w\right)$$

with :

- $W_W$ : Wet weight of the earthworm ($g$)
- $w$ : Contribution of reserve to body weight ($g.cm^{-3}$)

**Maturity and reproduction**

$$\dot{p}_C = \frac{g \ E}{g + \frac{E}{E_m}} (\nu_t \ L^2 + \dot{k}_M \ L^3)$$

with :

- $\dot{p}_C$ : Mobilized energy flux from reserve ($J.d^{-1}$)

$$\dot{p}_R = (1 - \kappa) \ \dot{p}_C - \dot{k}_{J_T} \ E_h$$

with :

- $\dot{p}_R$ : Allocated energy flux to reproduction ($J.d^{-1}$)
- $\dot{k}_{J_T}$ : Maturity maintenance rate at temperature $T_{exp}$ ($d^{-1}$)

$$\frac{\mathrm{d}E_H}{\mathrm{d}t} = \begin{cases} E_H \leq E_H^p, & \dot{p}_R \\ E_H > E_H^p, & 0 \end{cases}$$

with :

- $E_h$ : Maturity ($J$)
- $E_h^p$ : Maturity at puberty ($J$)

$$\frac{\mathrm{d}R}{\mathrm{d}t} = \begin{cases} E_H \leq E_H^p, & 0 \\ E_H > E_H^p, & \kappa_R \ \frac{\dot{p}_R}{E_0} \end{cases}$$

with :

- $R$ : Cumulated reproduction (#)
- $\kappa_R$ : Reproduction efficiency (-)
- $E_0$ : Energy cost for an egg ($J$)

##### Effect of temperature on rates

$$
\begin{aligned}
s_A &= \exp(\frac{T_A}{T_{ref} - \frac{T_A}{T_{exp}+273.15}}) \\
s_{rH} &= \frac{1 + \exp(\frac{T_A^H}{T^H} - \frac{T_A^H}{T_{ref}+273.15})}{1 + \exp(\frac{T_A^H}{T^H} - \frac{T_A^H}{T_{exp}+273.15})} \\
T_c &= \begin{cases} \text{if } T_{exp} + 273.15 \geq T_{ref}, & s_A \\ \text{if } T_{exp} + 273.15 < T_{ref}, & s_{rH} \end{cases}
\end{aligned}
$$

$$
\begin{aligned}
\{\dot{p}_{Am}\}_t &= \{\dot{p}_{Am}\} \ T_c \\
[\dot{p}_{M,t}] &= [\dot{p}_M] \ T_c \\
\nu_t &= \nu \ T_c \\
\dot{k}_{J,t} &= \dot{k}_J \ T_c
\end{aligned}
$$

with :

- $T_A$ : Arrhenius temperature (K)
- $T_A^H$ : Arrhenius temperature for upper boundary (K)
- $T^H$ : Upper boundary (K)
- $T_{ref}$ : Reference temperature (K)
- $T_{exp}$ : Experimental temperature (°C)

#### 2.3 Priors used

Priors are the same between models :

- Distrib (Fm, LogUniform, 0.0001, 1);
- Distrib (pAm, TruncNormal_cv, 100, 0.2, 40, 2000);
- Distrib (r_pAm_pM, TruncNormal_cv, 0.8, 0.1, 0.1, 2);
- Distrib (v, TruncNormal_cv, 0.18505, 0.1, 0.001, 2);
- Distrib (kap, Uniform, 0, 1);
- Distrib (kapJ, Uniform, 0, 1);
- Distrib (kapA, Uniform, 0, 1);
- Distrib (Ehp, TruncNormal_cv, 100, 0.2, 20, 300);
- Distrib (E_coc, TruncNormal_cv, 30, 0.2, 1, 300);
- Distrib (rOM_ClxHorse, LogUniform, 0.00001, 0.3);
- Distrib (K, Uniform, 0.0001, 1);
- Distrib (dv, TruncNormal_cv, 1, 0.05, 0, 4);
- Distrib (wE, LogUniform, 1, 1000);
- Distrib (de, LogUniform, 0.000000001, 0.1);
- Distrib (tau, TruncNormal_cv, 7, 0.5, 0, 50);

Log-Likelihood calculations :

- Distrib (Sigma_W, TruncNormal, 5, 1, 0.01, 100);
- Likelihood (Weight, Normal, Prediction(Weight), Sigma_W);
- Likelihood (Reproduction, Poisson, Prediction(Reproduction));

For the maximum ingestion rate, we imposed a biologically realistic constraint based on the assumption that an earthworm cannot ingest more than its own body weight per day. This constraint was used to bound the parameter $[\dot{F}_m]$.

An estimate of cocoon energy content was required to parameterize reproduction in the DEB model for *A. caliginosa*. As no direct measurements are available for this species, we relied on published calorimetric data for *Lumbricidae* reported by Cumminns & Wuycheck (1971), who measured the energy density of whole individuals across developmental stages. Reported mean energy densities were 5,690 $cal.g^{-1}$ dry weight ($n = 3$), corresponding to 19,098 $J.g^{-1}$, and 782 $cal.g^{-1}$ wet weight ($n = 1$), corresponding to 3,268 $J.g^{-1}$. Although these measurements do not specifically target cocoons, they provide a reasonable order-of-magnitude estimate for annelid biomass. Assuming a mean cocoon fresh mass of 10 mg, this yields an approximate energy content of 33 J per cocoon. Comparable values have been reported for soil invertebrates in other calorimetric studies (e.g., Driver et al. (1974); Eggleton & Schramm (2004)), supporting the use of this approximation as a prior for egg energy content.

#### 2.4 Model L.Y.F.w

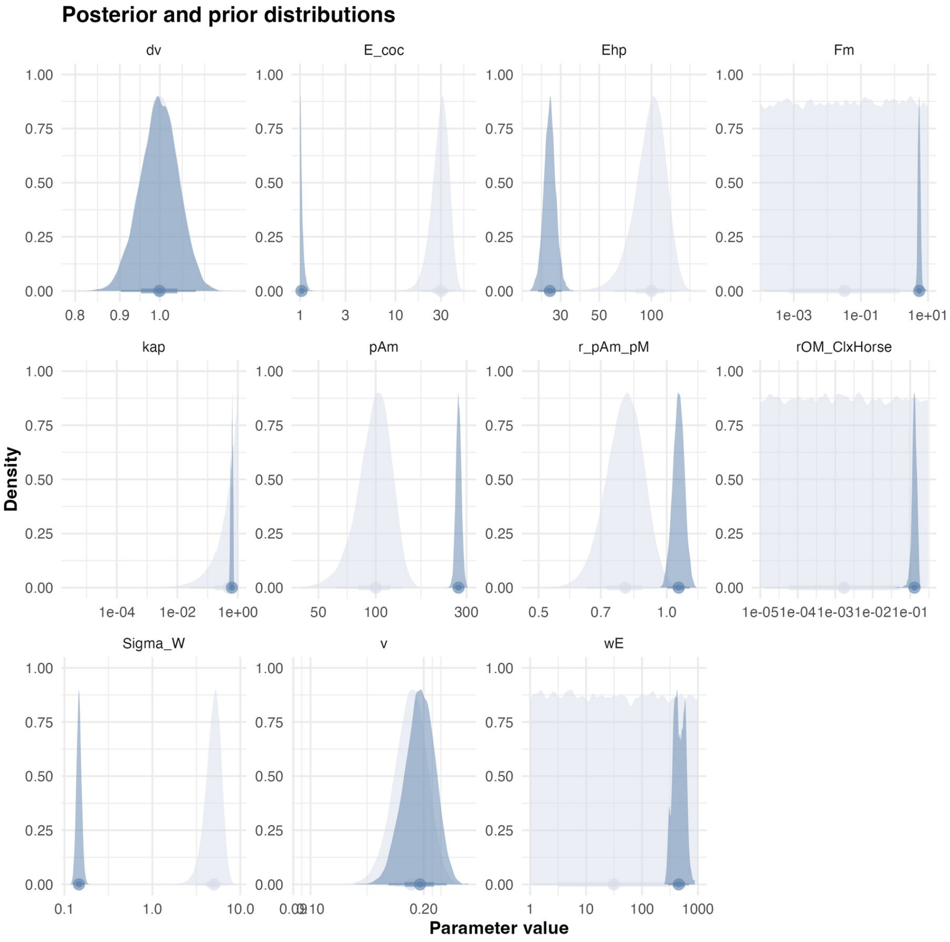


Figure 2.1: **Estimated posterior distributions for each parameter (Model L.Y.F.w).** Prior and posterior distributions are represented in light and dark blue, respectively.

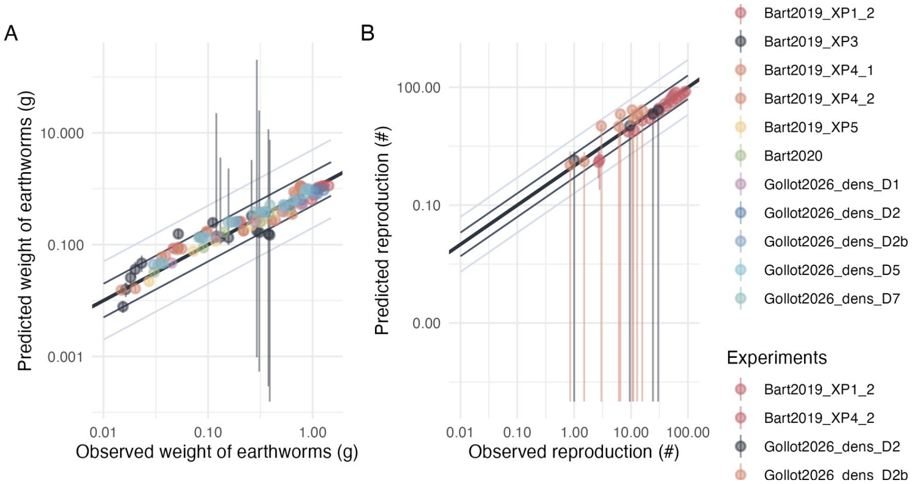


Figure 2.2: **Predicted versus observed values of weight and reproduction (Model L.Y.F.w).** Points are colored by experimental conditions. Grey and light-grey lines represent the 2-folds and 5-fold changes, respectively. The bold black line represents the identity line.

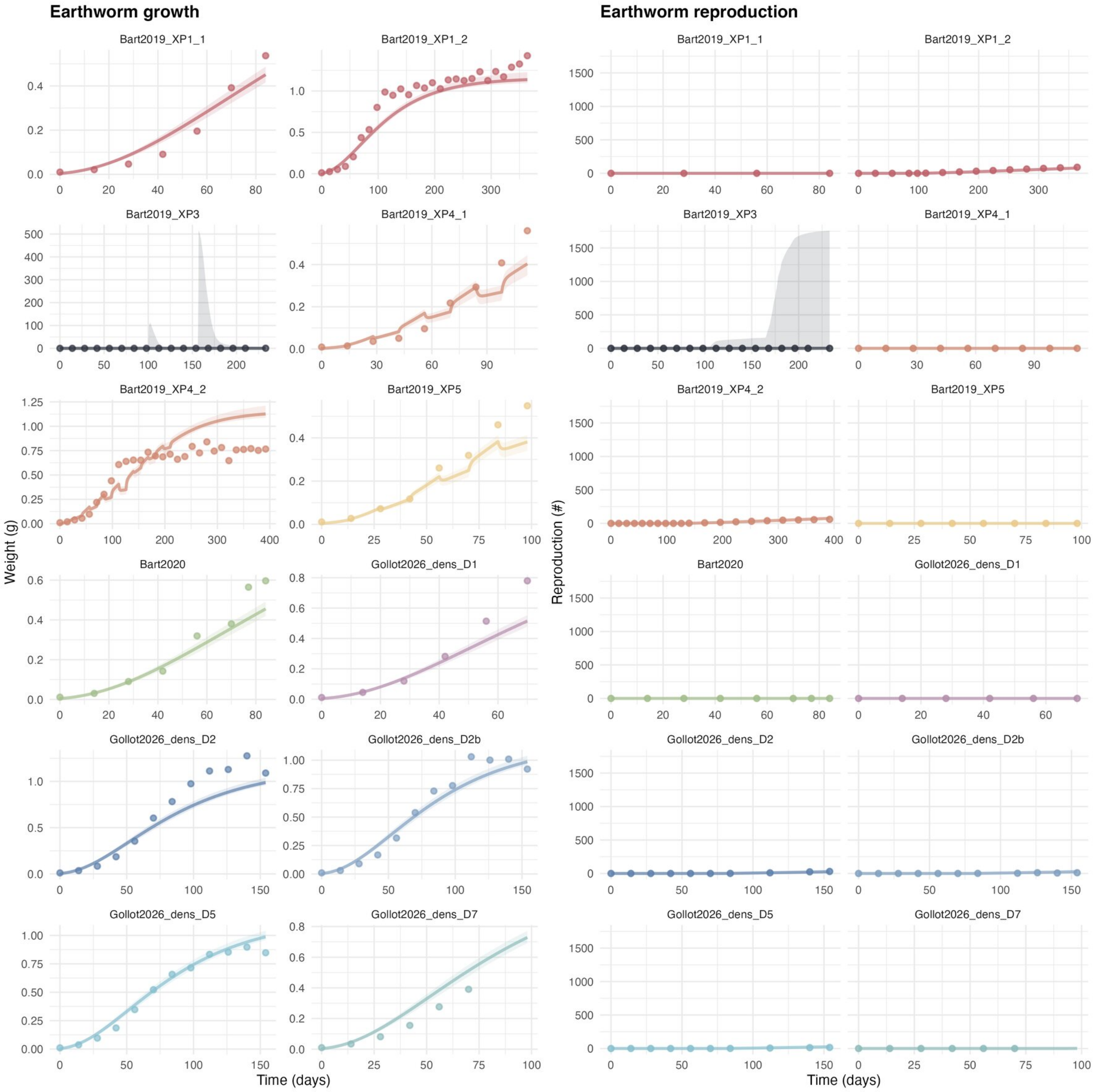


Figure 2.3: **Observed and predicted growth and reproduction trajectories for each experiment (Model L.Y.F.w).** Points represent observed data, solid lines represent estimated model trajectories, and ribbons indicate the 95% credibility intervals.

#### 2.5 Model L.Y.F.e

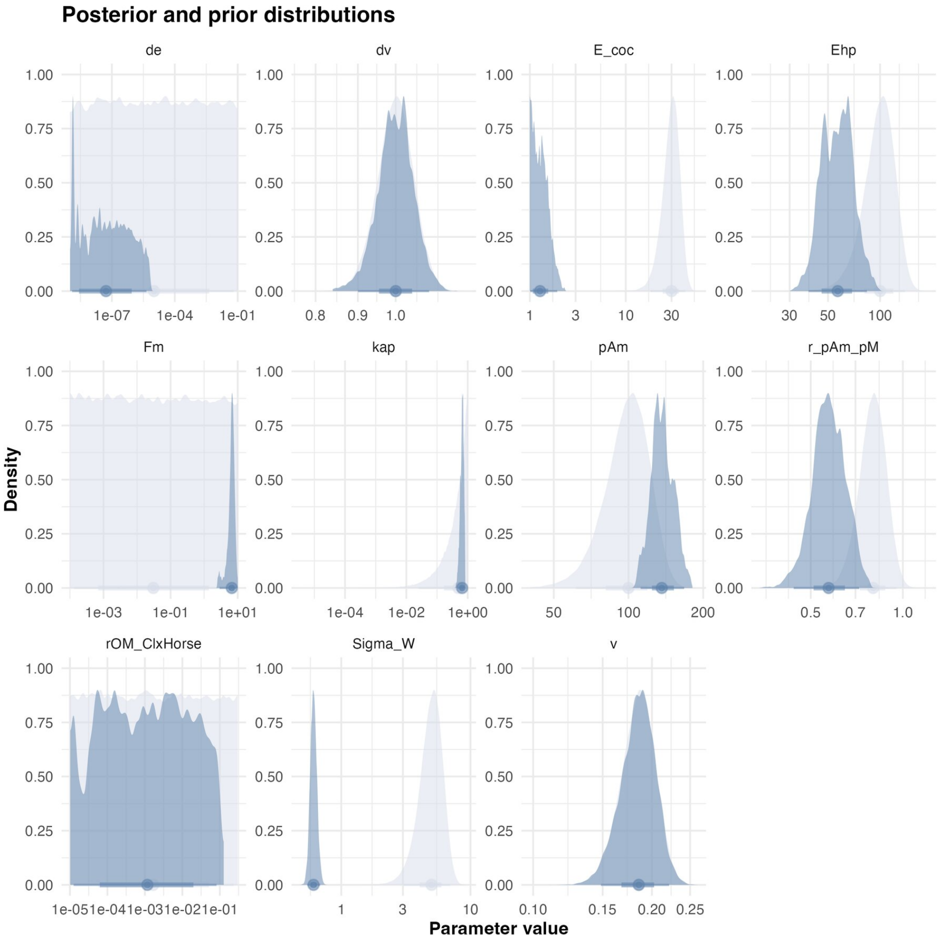


Figure 2.4: **Estimated posterior distributions for each parameter (Model L.Y.F.e).** Prior and posterior distributions are represented in light and dark blue, respectively.

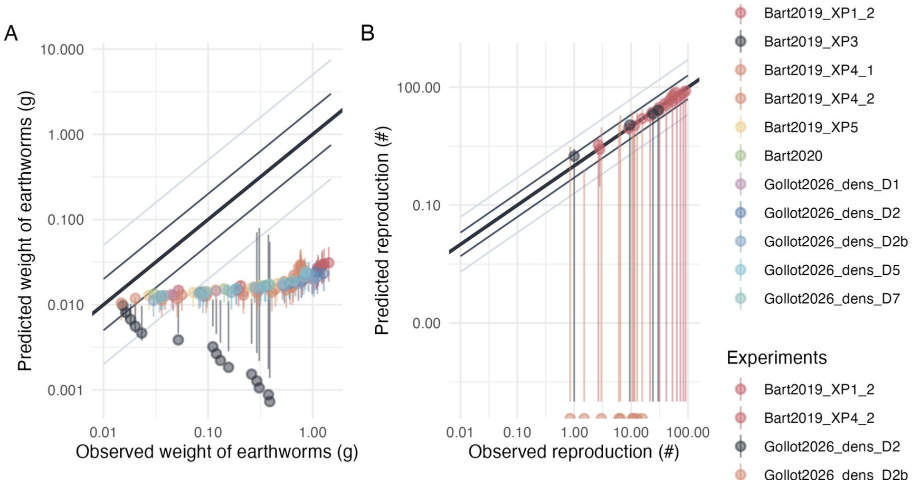


Figure 2.5: **Predicted versus observed values of weight and reproduction (Model L.Y.F.e).** Points are colored by experimental conditions. Grey and light-grey lines represent the 2-folds and 5-fold changes, respectively. The bold black line represents the identity line.

#### 2.6 Model L.K.F.e

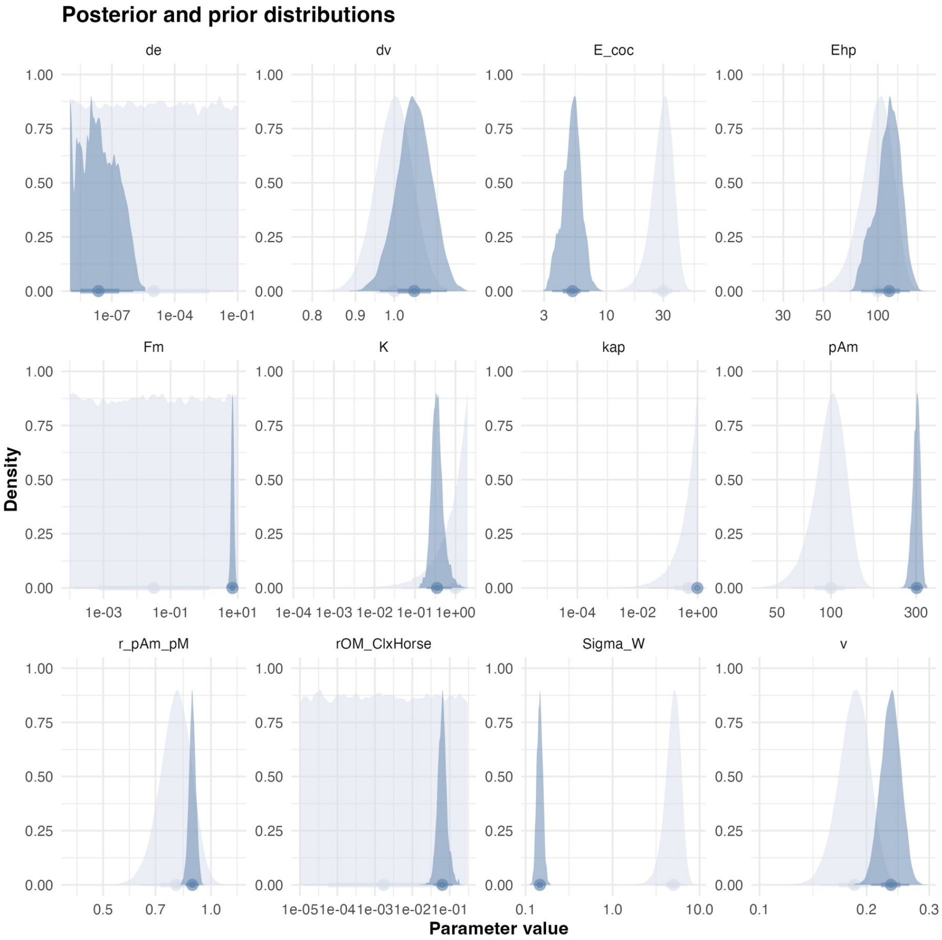


Figure 2.6: **Estimated posterior distributions for each parameter (Model L.K.F.e).** Prior and posterior distributions are represented in light and dark blue, respectively.

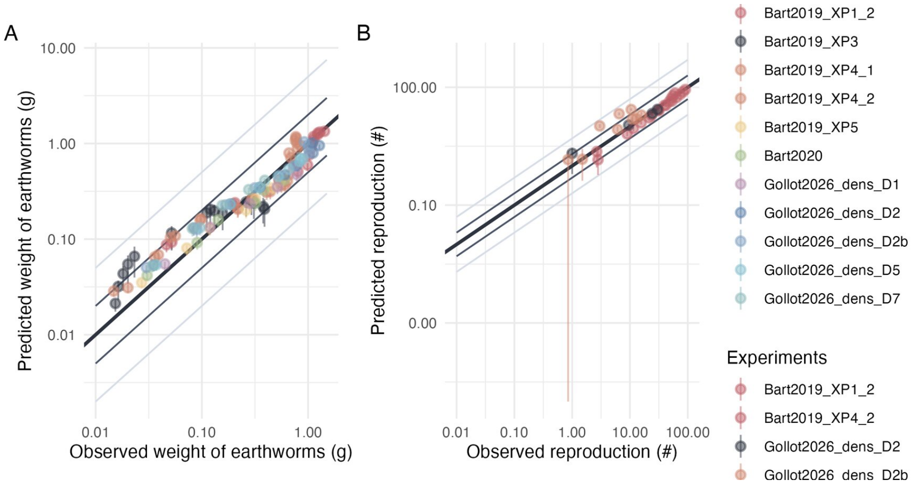


Figure 2.7: **Predicted versus observed values of weight and reproduction (Model L.K.F.e).** Points are colored by experimental conditions. Grey and light-grey lines represent the 2-folds and 5-fold changes, respectively. The bold black line represents the identity line.

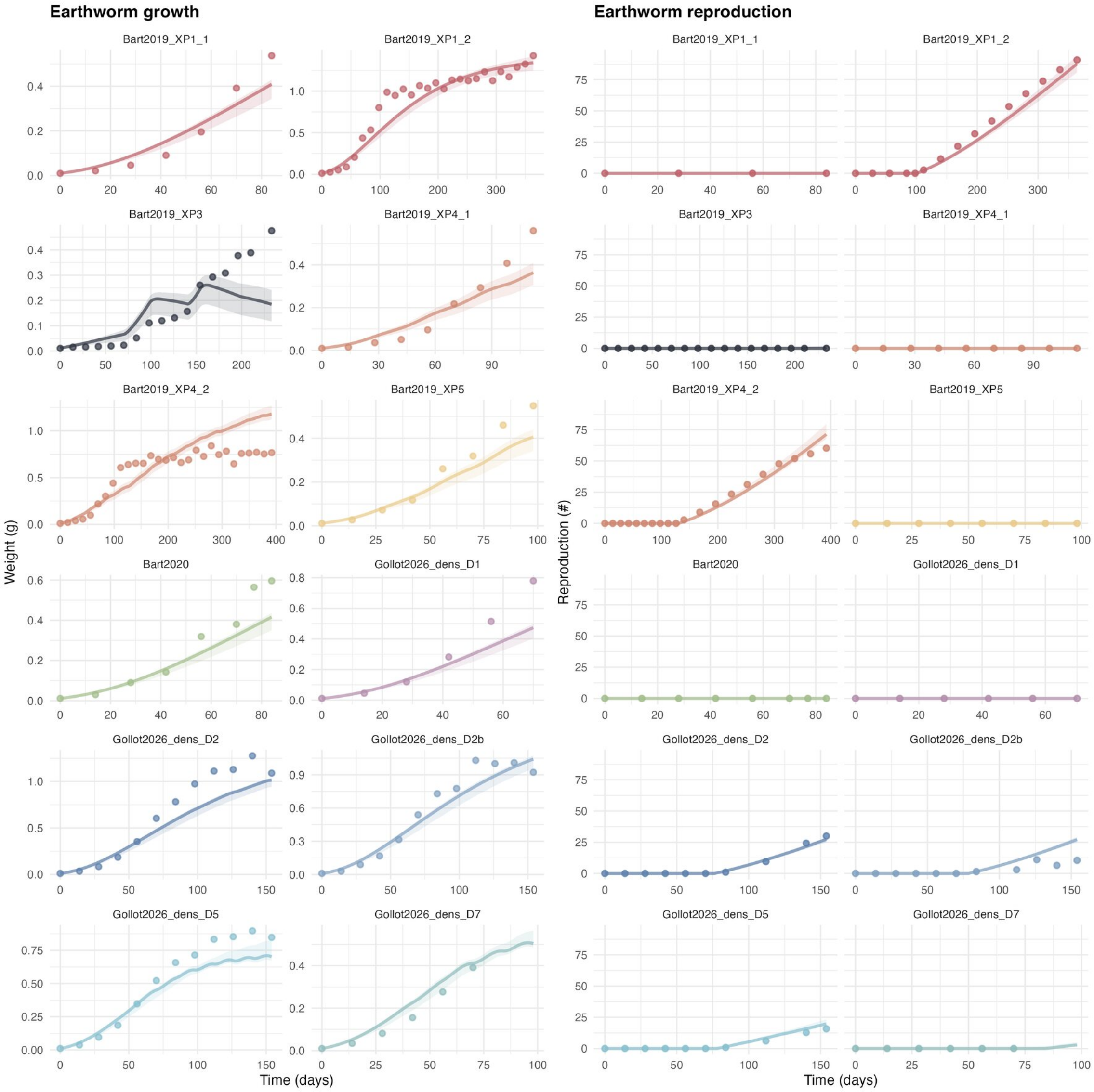


Figure 2.8: **Observed and predicted growth and reproduction trajectories for each experiment (Model L.K.F.e).** Points represent observed data, solid lines represent estimated model trajectories, and ribbons indicate the 95% credibility intervals.

#### 2.7 Model W.K.F.e

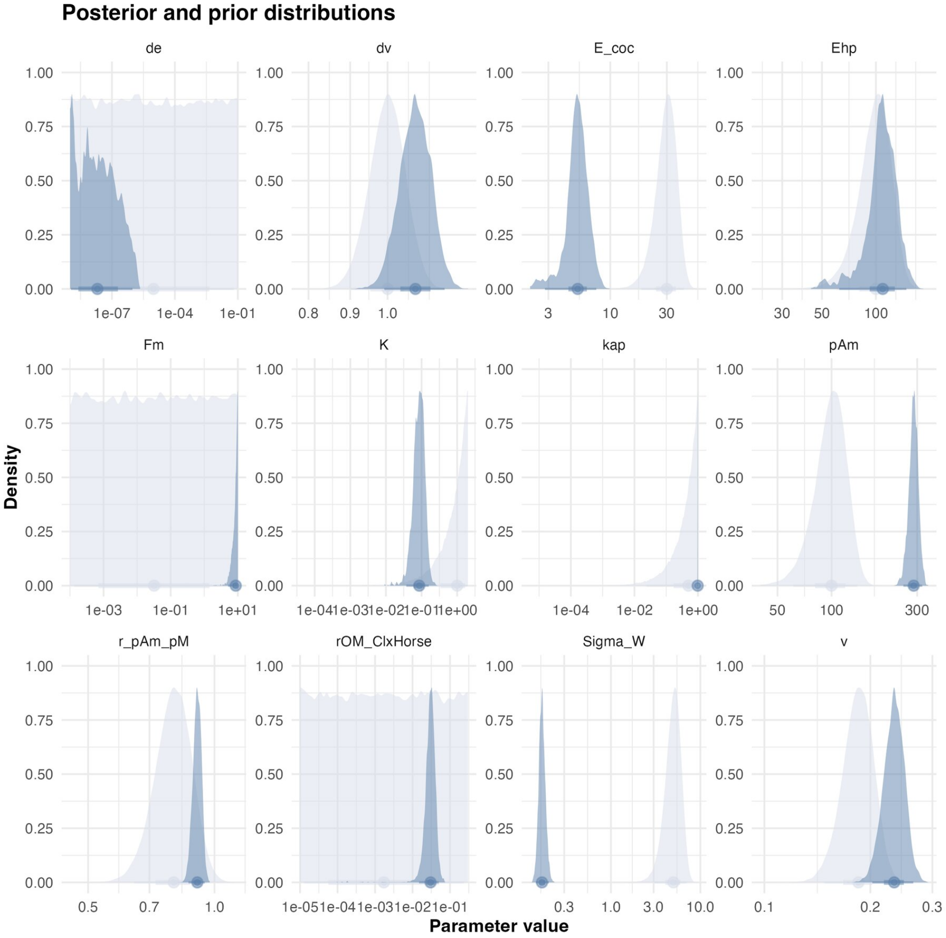


Figure 2.9: **Estimated posterior distributions for each parameter (Model W.K.F.e).** Prior and posterior distributions are represented in light and dark blue, respectively.

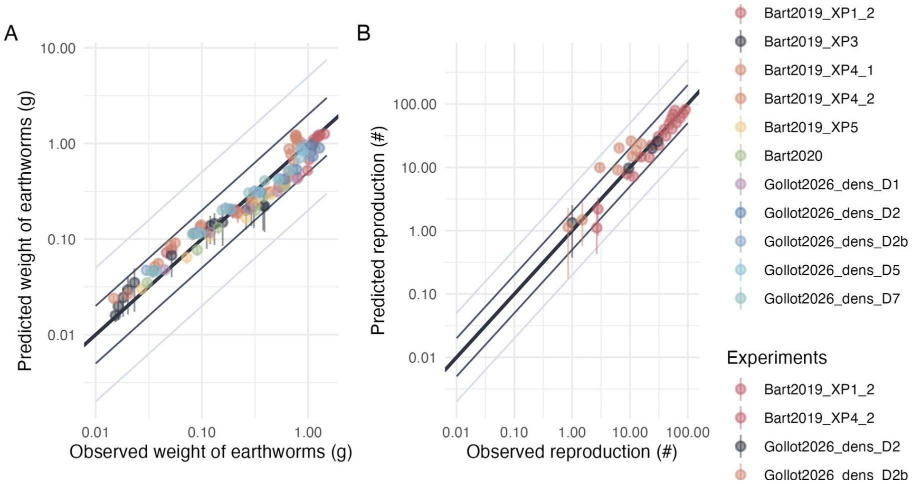


Figure 2.10: **Predicted versus observed values of weight and reproduction (Model W.K.F.e).** Points are colored by experimental conditions. Grey and light-grey lines represent the 2-folds and 5-fold changes, respectively. The bold black line represents the identity line.

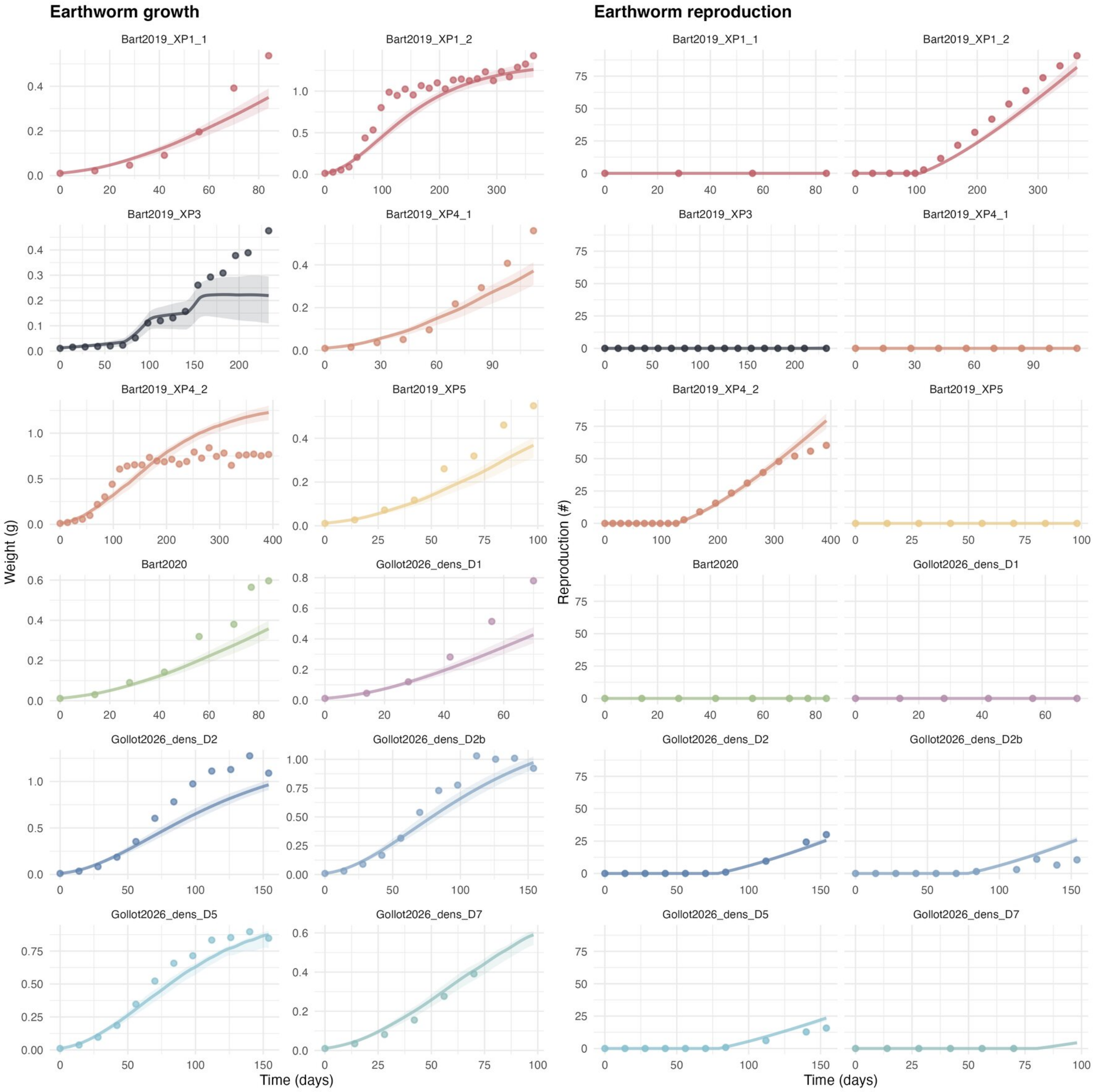


Figure 2.11: **Observed and predicted growth and reproduction trajectories for each experiment (Model W.K.F.e).** Points represent observed data, solid lines represent estimated model trajectories, and ribbons indicate the 95% credibility intervals.

#### 2.8 Model W.Y.C.e

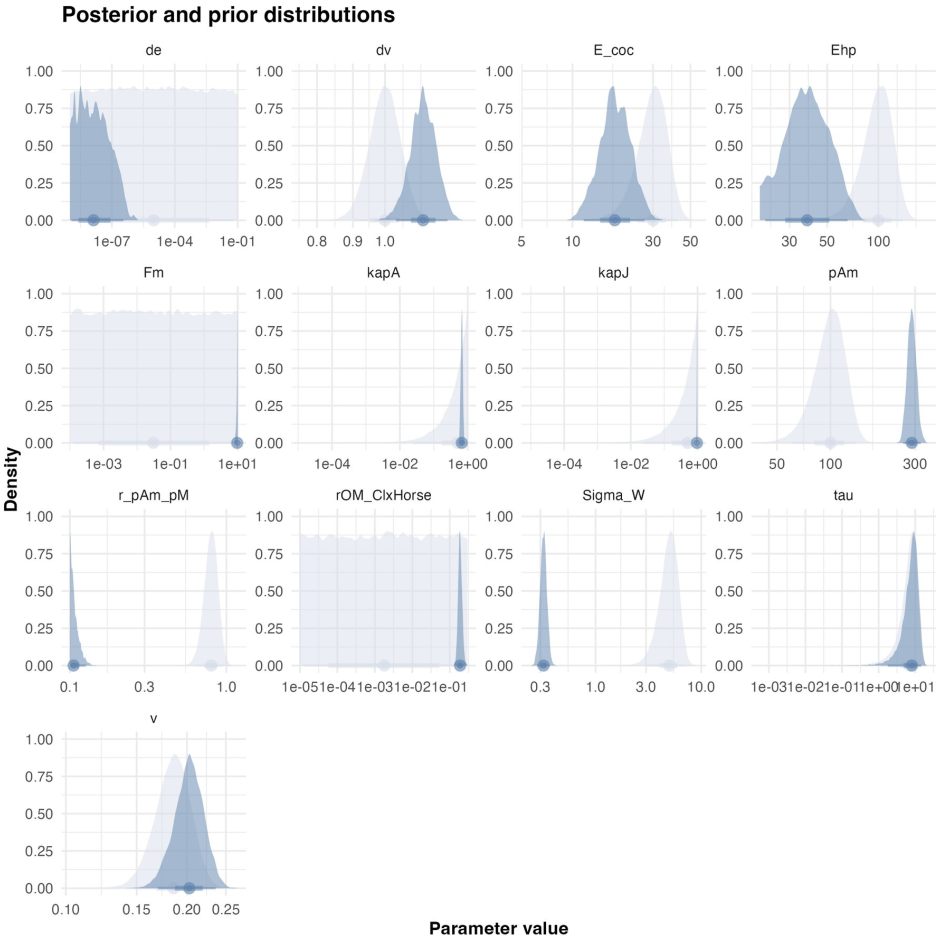


Figure 2.12: **Estimated posterior distributions for each parameter (Model W.Y.C.e).** Prior and posterior distributions are represented in light and dark blue, respectively.

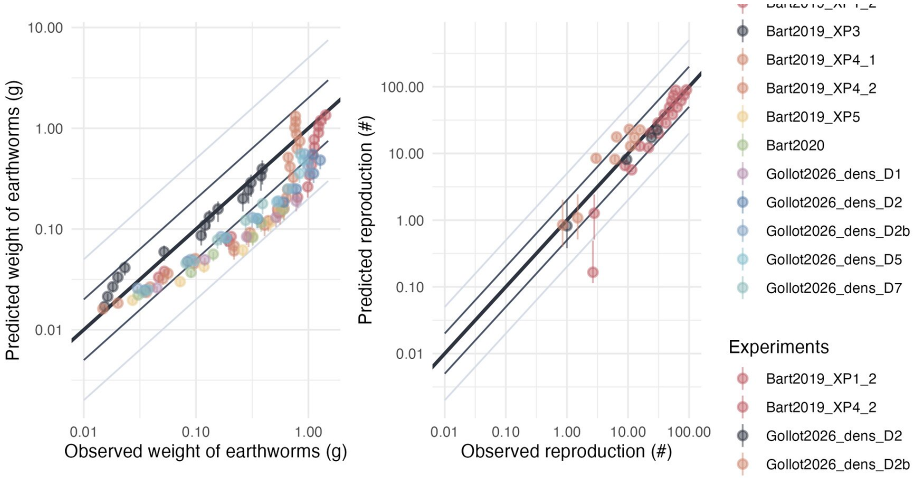


Figure 2.13: **Predicted versus observed values of weight and reproduction (Model W.Y.C.e).** Points are colored by experimental conditions. Grey and light-grey lines represent the 2-folds and 5-fold changes, respectively. The bold black line represents the identity line.

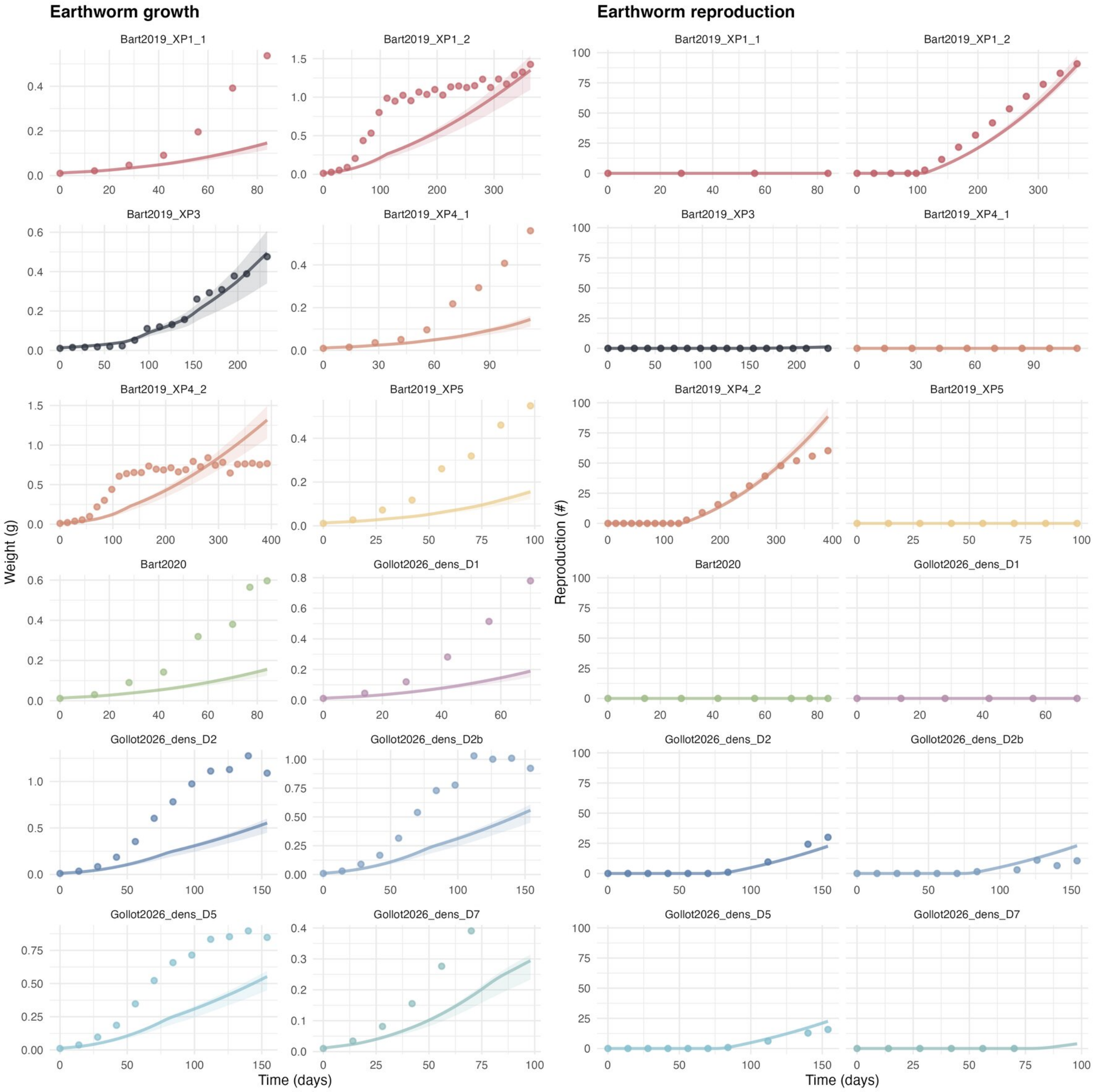


Figure 2.14: **Observed and predicted growth and reproduction trajectories for each experiment (Model W.Y.C.e).** Points represent observed data, solid lines represent estimated model trajectories, and ribbons indicate the 95% credibility intervals.

#### 2.9 Model W.K.C.e

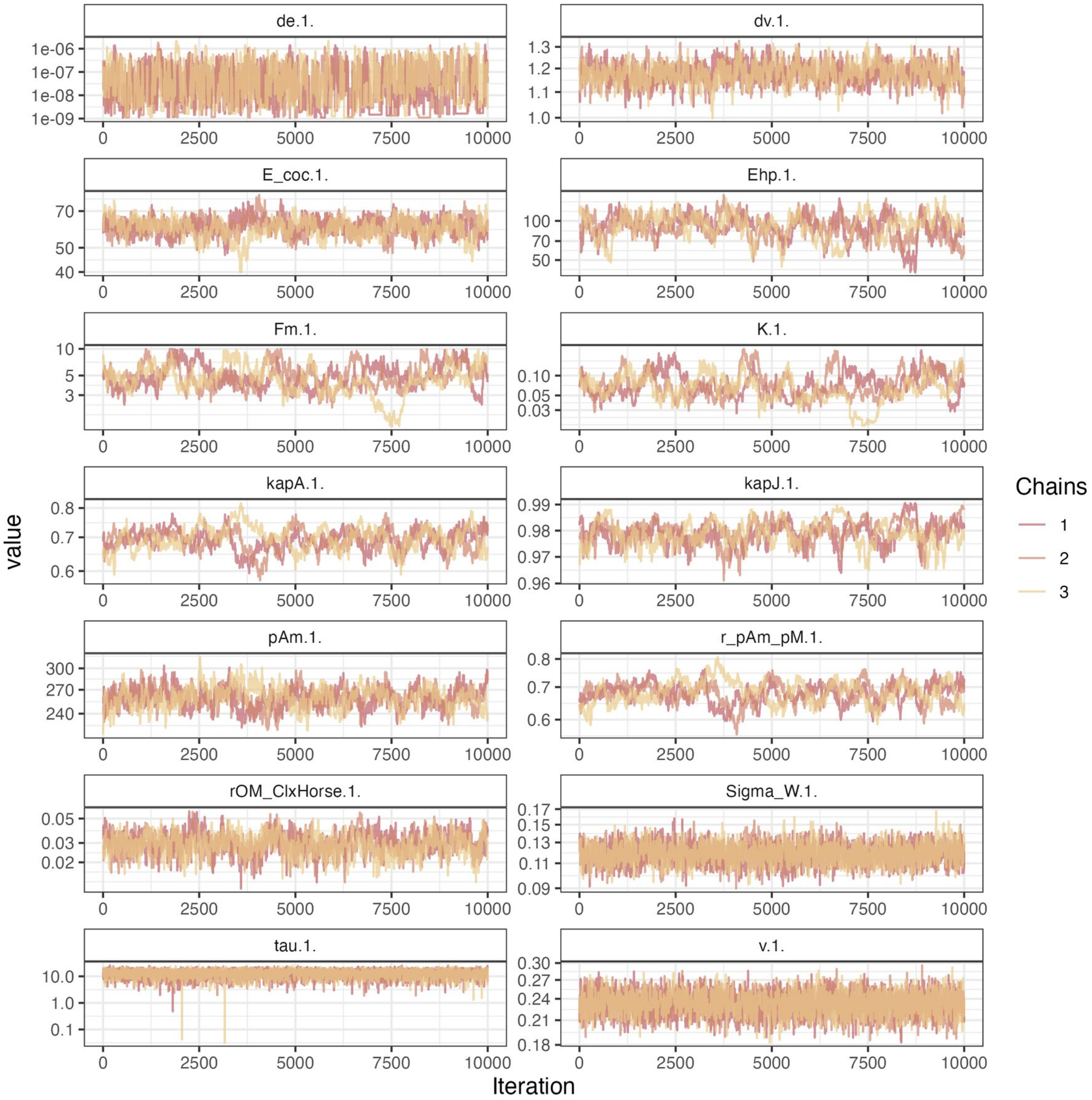


Figure 2.15: **Model chains (Model W.K.C.e).**

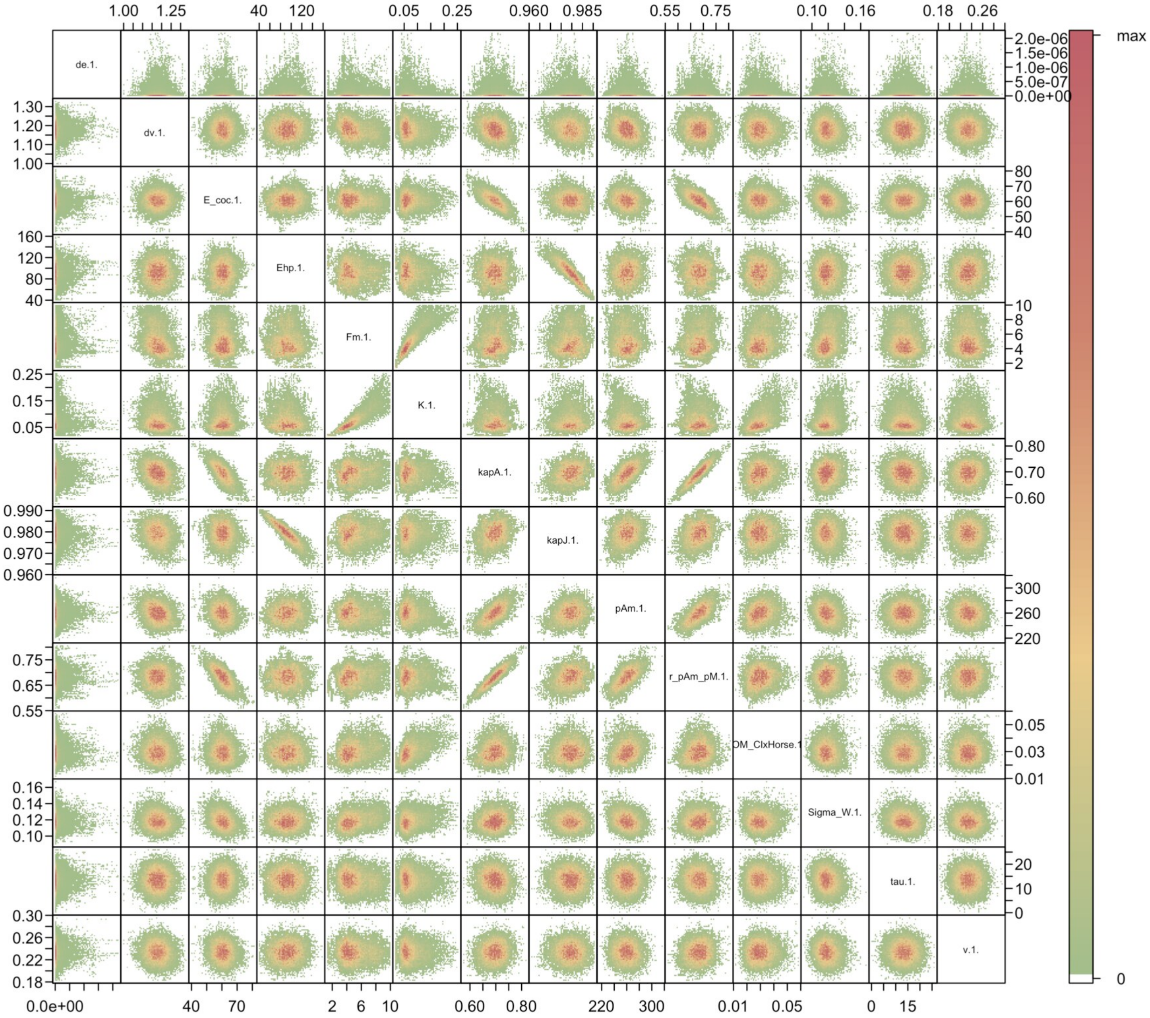


Figure 2.16: **Chains correlations (Model W.K.C.e).**

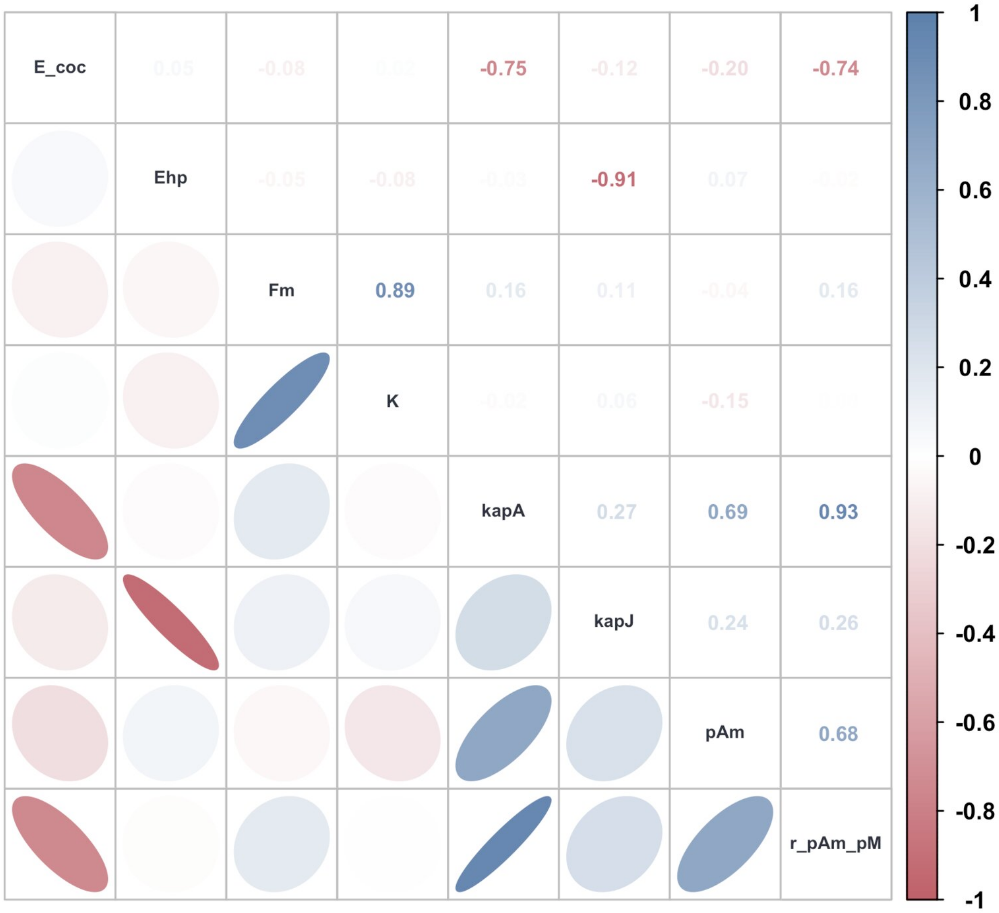


Figure 2.17: **Correlation matrix of posterior parameter estimates for the best formulation model (W.K.C.e).** Ellipses in the lower triangle represent the strength and direction of pairwise correlations between parameters, while numerical correlation coefficients are shown in the upper triangle. The color gradient indicates negative to positive correlations. E_coc : energy in a cocoon, $E_{coc}$ ; Ehp : maturity at puberty, $E_h^p$ ; Fm : structure-mass-specific ingestion rate, $[\dot{F}_m]$ ; K : slope of the nomalized hyperbolic functional response, $K$ ; kapA : allocation fraction to soma after puberty when earthworm are grouped, $\kappa_A$ ; kapJ : allocation fraction to soma of juveniles, $\kappa_J$ ; pAm : surface-specific maximum assimilation rate, $\{\dot{p}_{Am}\}$ ; r_pAm_pM : ratio between surface-specific maximum assimilation rate and volume-specific maintenance rate, $\frac{[\dot{p}_M]}{\{\dot{p}_{Am}\}}$

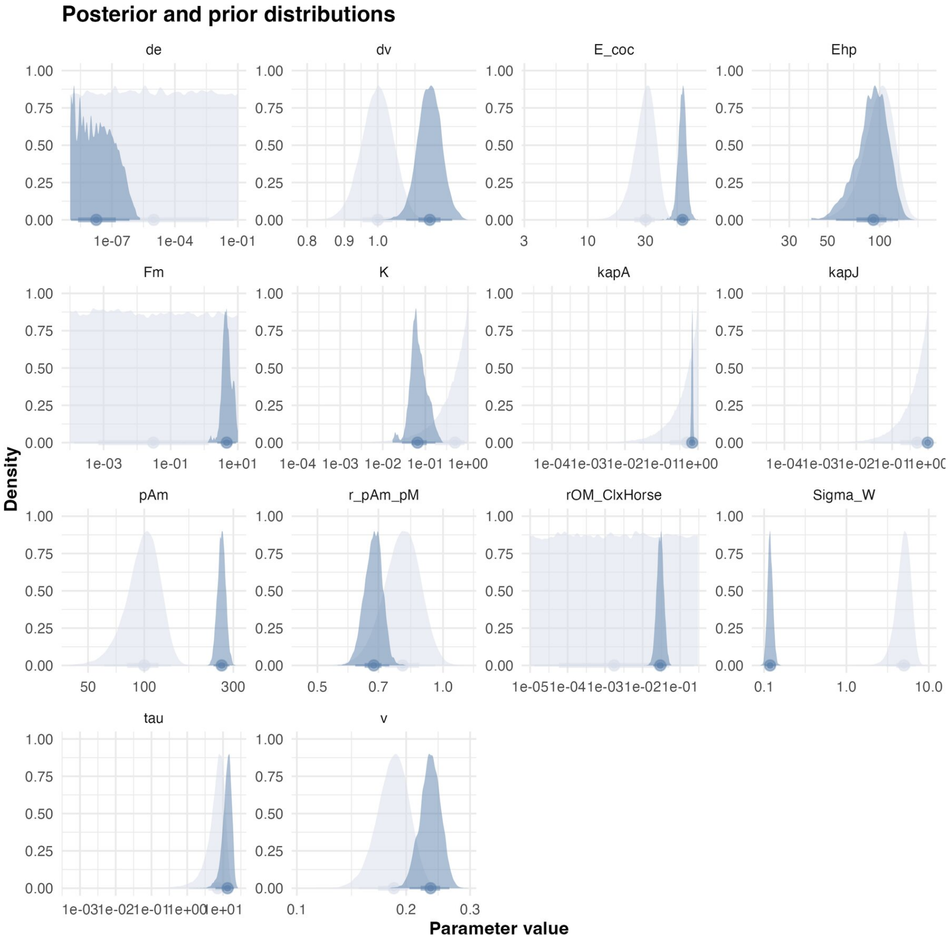


Figure 2.18: **Estimated posterior distributions for each parameter (Model W.K.C.e).** Prior and posterior distributions are represented in light and dark blue, respectively.

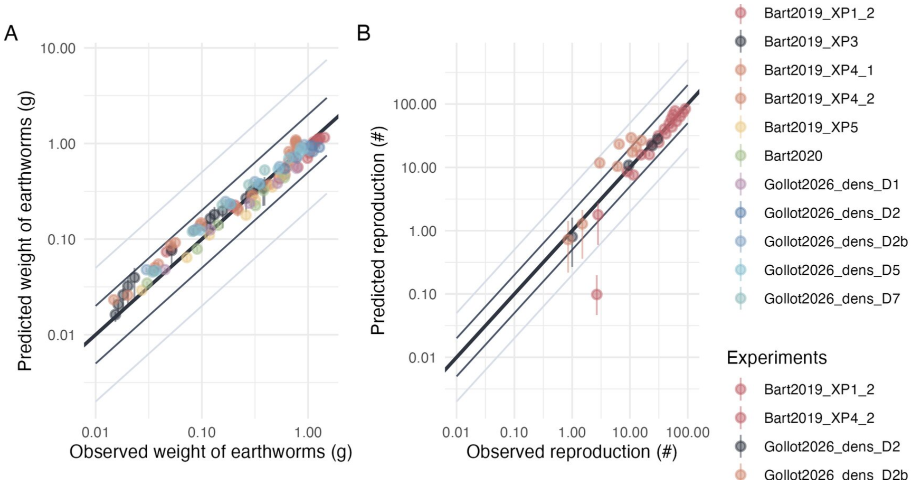



Figure 2.19: **Predicted versus observed values of weight and reproduction (Model W.K.C.e).** Points are colored by experimental conditions. Grey and light-grey lines represent the 2-folds and 5-fold changes, respectively. The bold black line represents the identity line.

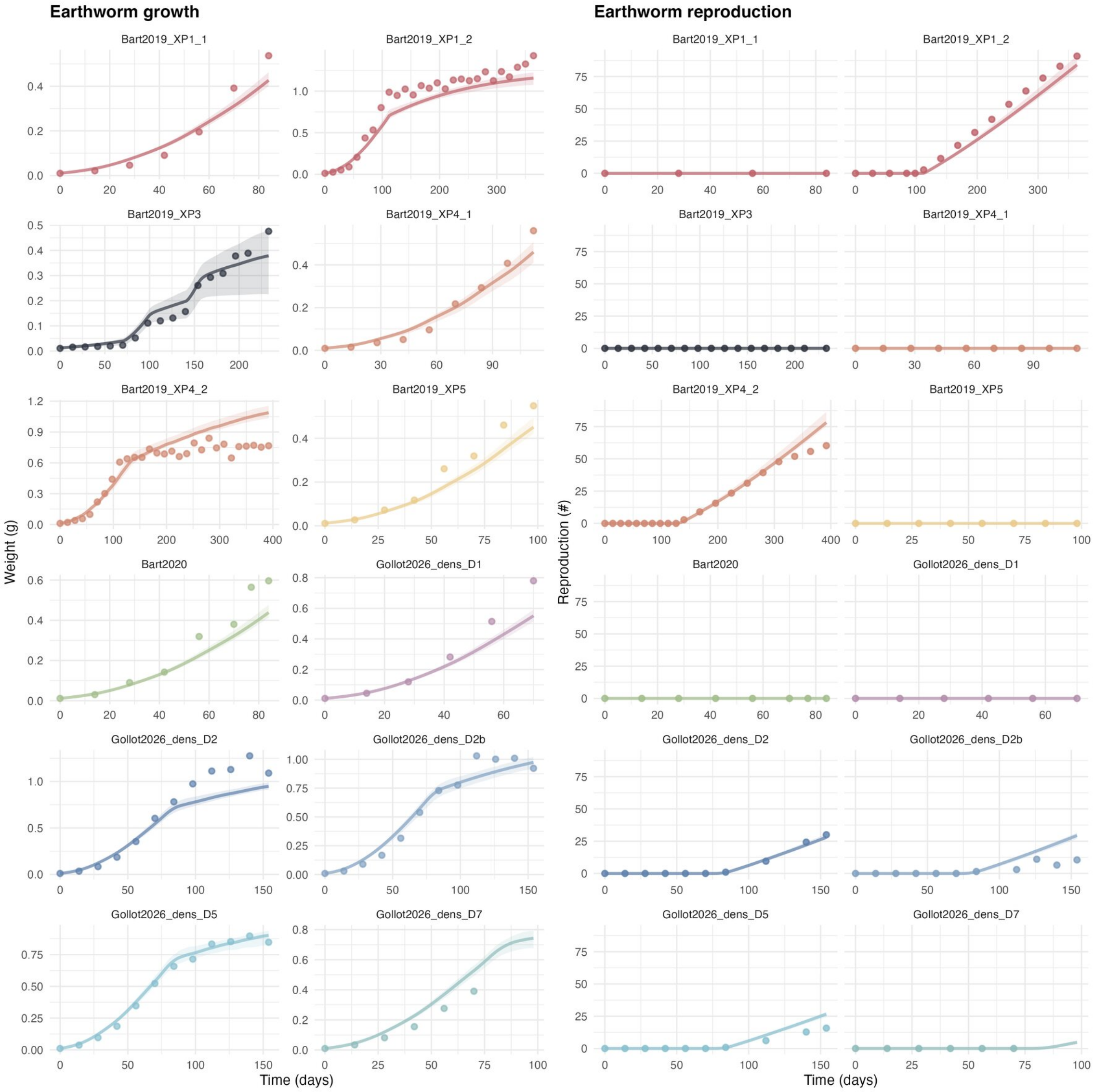



Figure 2.20: **Observed and predicted growth and reproduction trajectories for each experiment (Model W.K.C.e).** Points represent observed data, solid lines represent estimated model trajectories, and ribbons indicate the 95% credibility intervals.

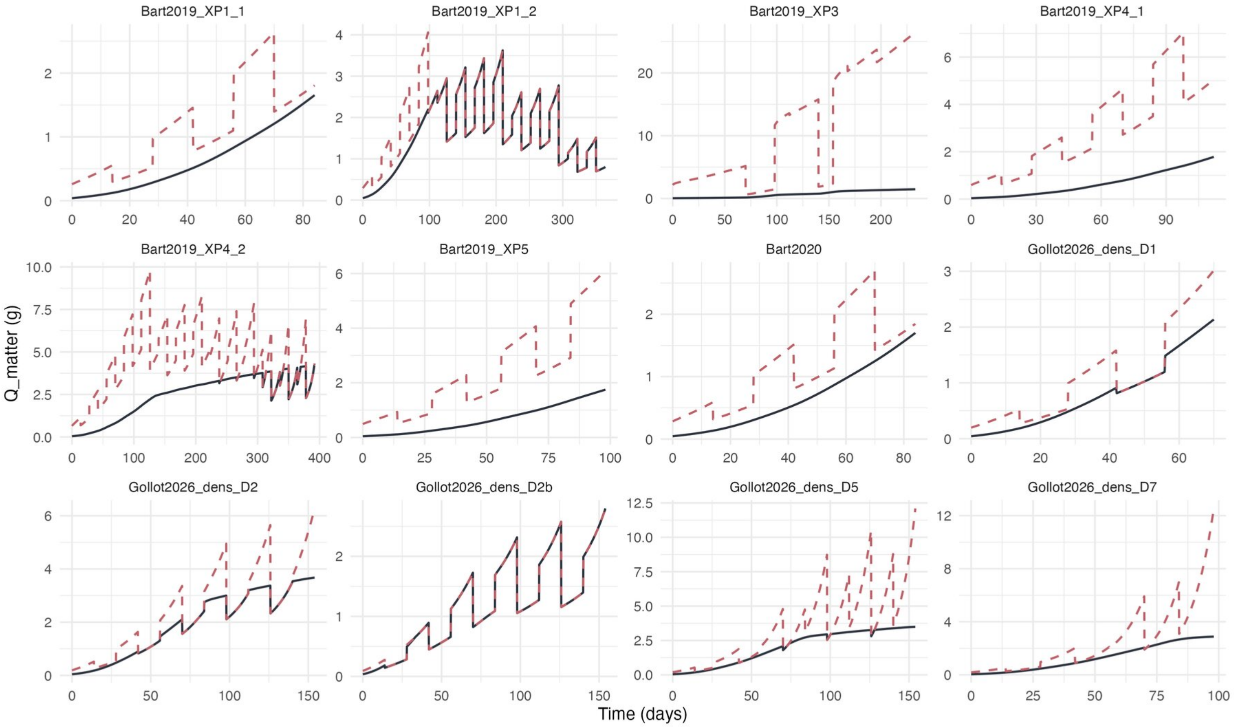


Figure 2.21: **Predicted quantity of matter ingested by an earthworm per day, $\dot{Q}_{matter}$ (Model W.K.C.e).** The red dashed lines correspond to $\dot{Q}_{matter,max}$.

#### 2.10 Model L.Y.C.e

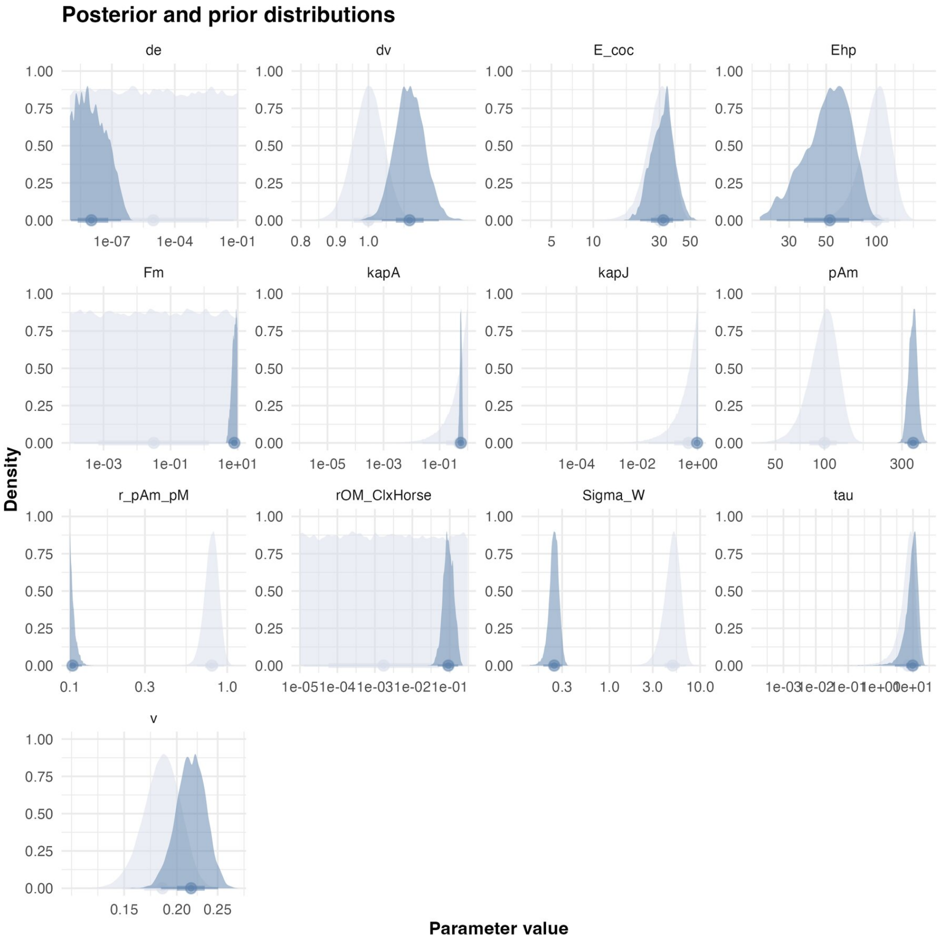


Figure 2.22: **Estimated posterior distributions for each parameter (Model L.Y.C.e).** Prior and posterior distributions are represented in light and dark blue, respectively.

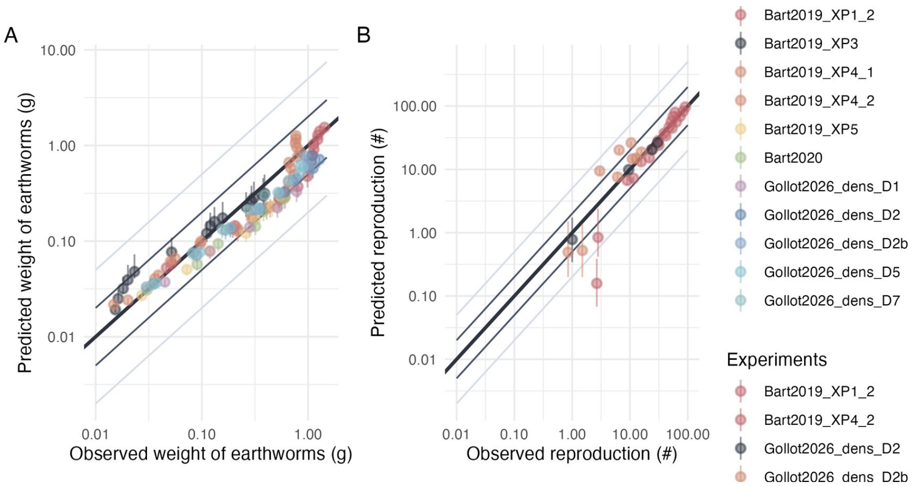


Figure 2.23: **Predicted versus observed values of weight and reproduction (Model L.Y.C.e).** Points are colored by experimental conditions. Grey and light-grey lines represent the 2-folds and 5-fold changes, respectively. The bold black line represents the identity line.

#### 2.11 Model L.K.C.e

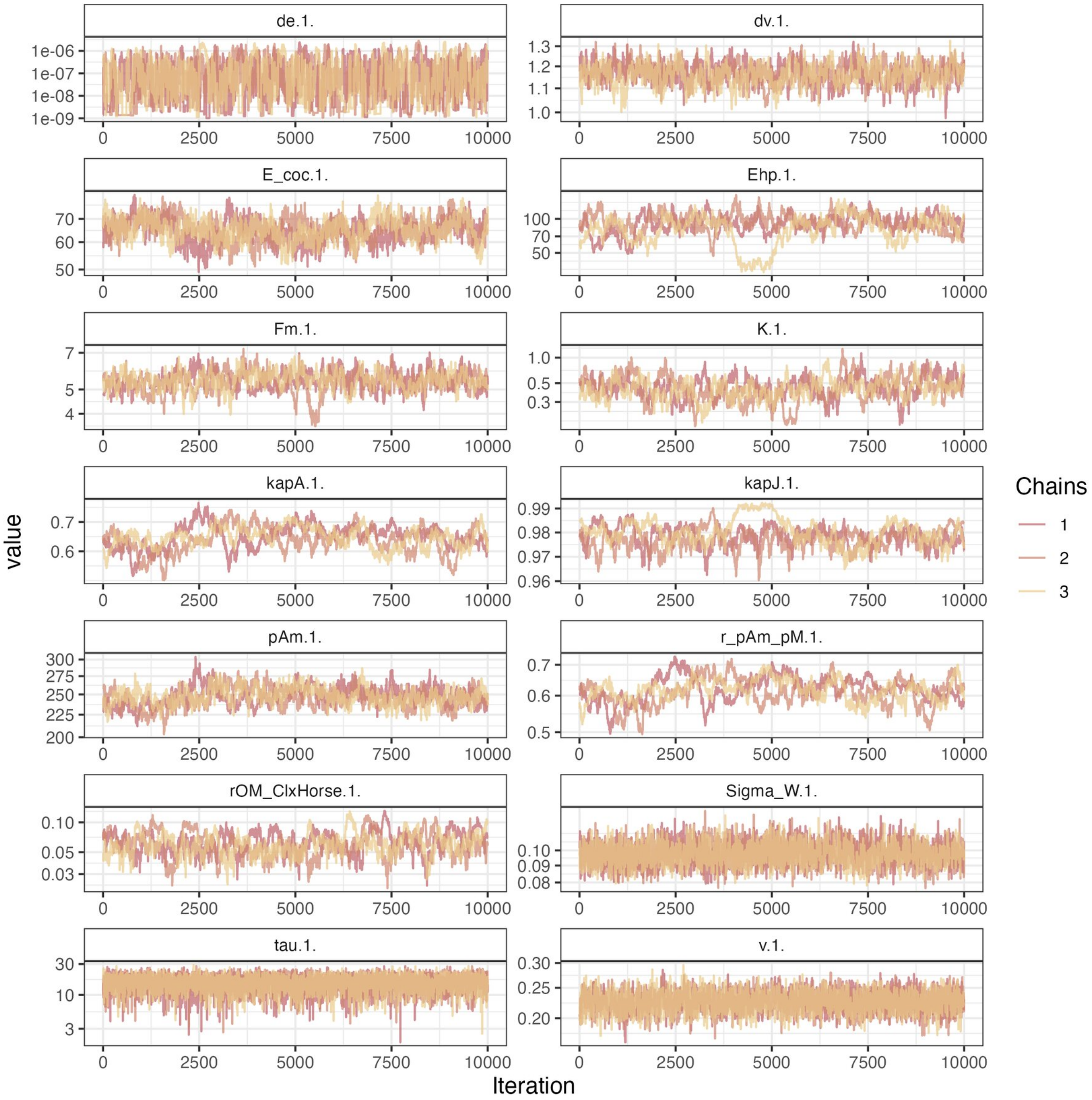


Figure 2.24: **Model chains (Model L.K.C.e).**

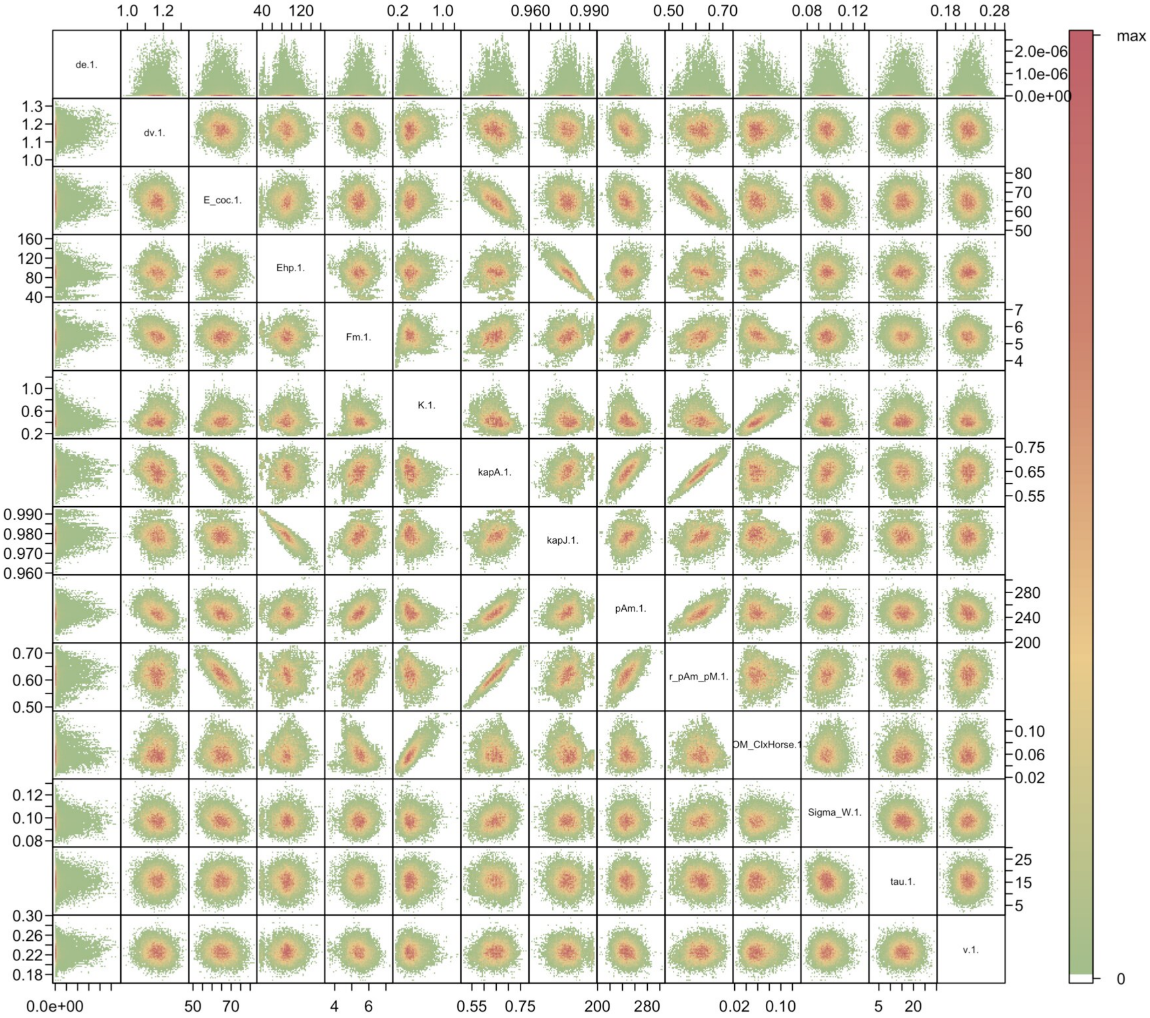


Figure 2.25: **Chains correlations (Model L.K.C.e).**

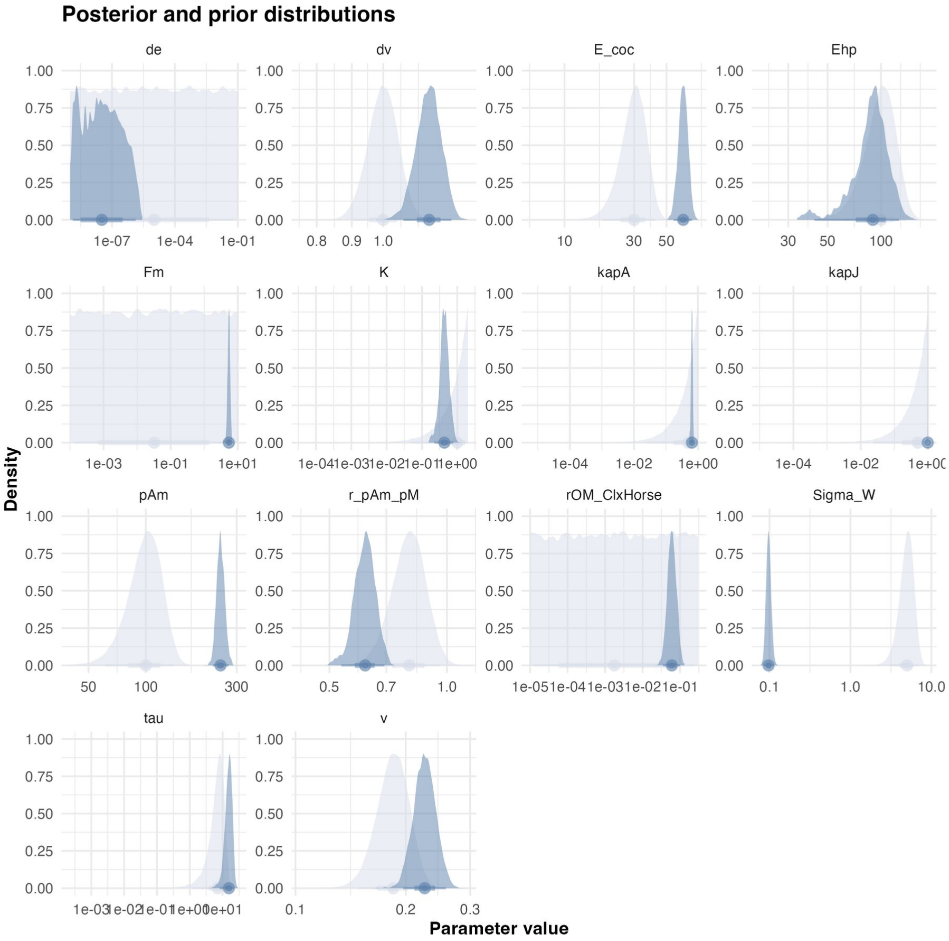


Figure 2.26: **Estimated posterior distributions for each parameter (Model L.K.C.e).** Prior and posterior distributions are represented in light and dark blue, respectively.

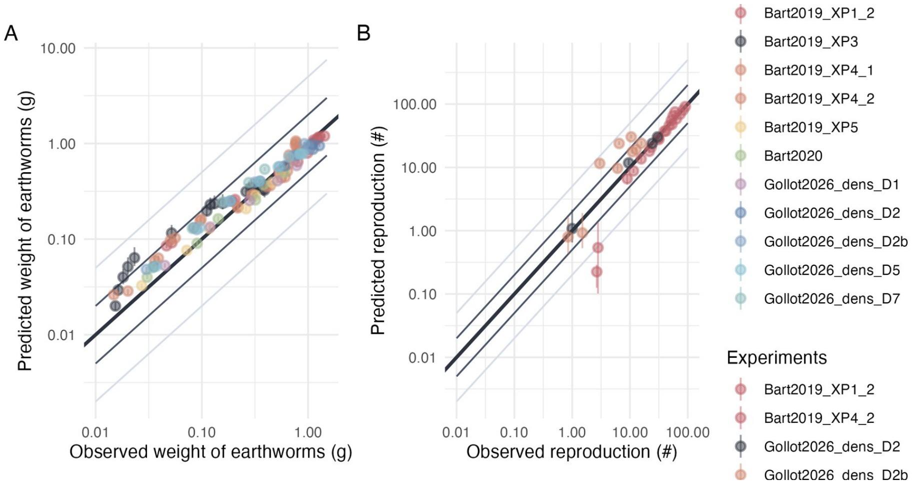



Figure 2.27: **Predicted versus observed values of weight and reproduction (Model L.K.C.e).** Points are colored by experimental conditions. Grey and light-grey lines represent the 2-folds and 5-fold changes, respectively. The bold black line represents the identity line.

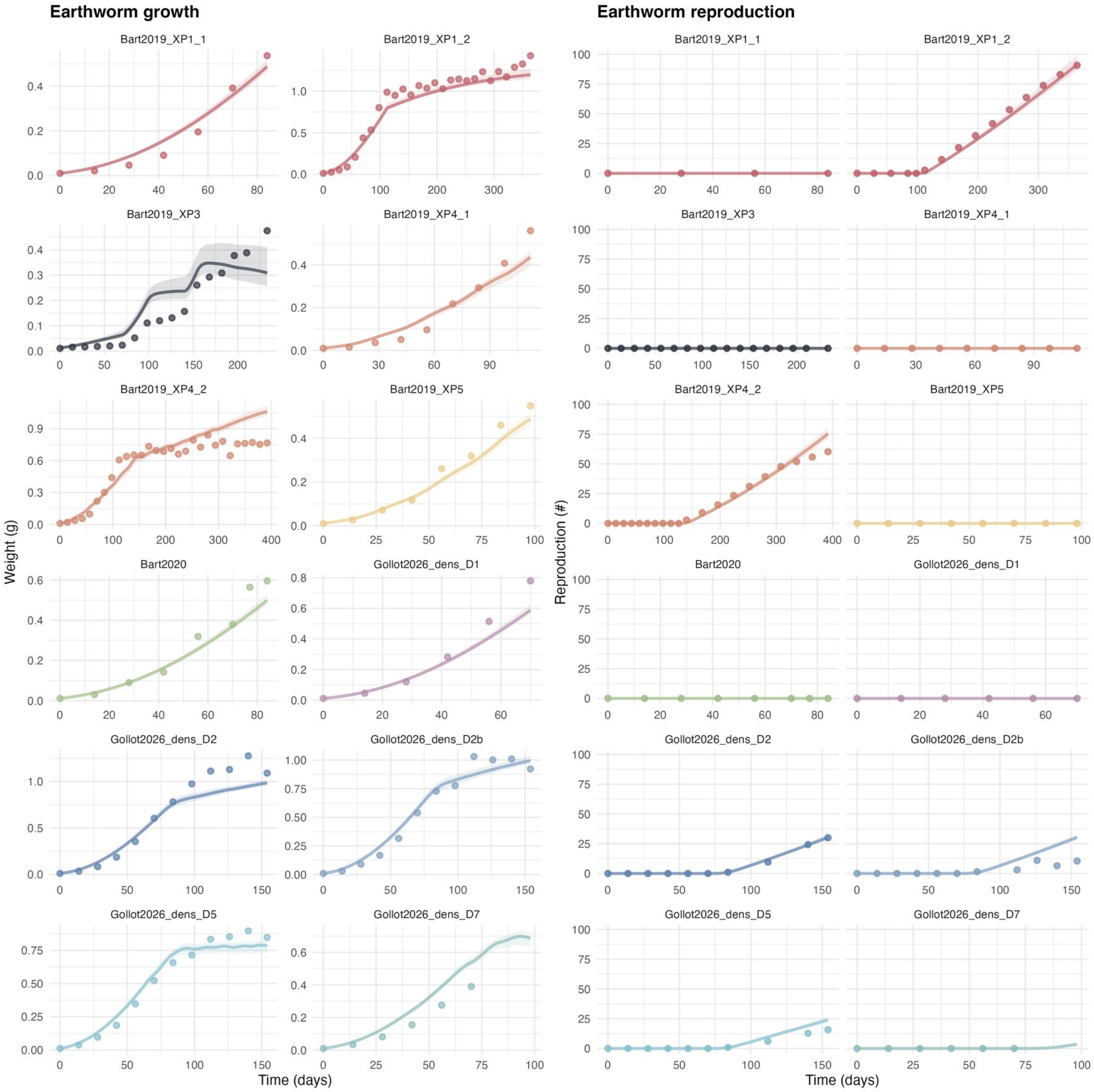


Figure 2.28: **Observed and predicted growth and reproduction trajectories for each experiment (Model L.K.C.e).** Points represent observed data, solid lines represent estimated model trajectories, and ribbons indicate the 95% credibility intervals.

#### 2.12 Summary

Table 2.2: **Estimate summary of each models and their respective log-likelihood and BIC.**

| Parameter | L.Y.F.w | L.Y.F.e | W.Y.C.e | W.K.C.e | L.Y.C.e | L.K.C.e | L.K.F.e | W.K.F.e |
|---|---|---|---|---|---|---|---|---|
| $\{\dot{p}_{Am}\}$ | 269.454 [255.810 ; 290.922] | 134.034 [111.975 ; 167.618] | 285.406 [257.196 ; 322.668] | 259.953 [234.819 ; 285.688] | 381.112 [310.988 ; 394.341] | 248.606 [225.069 ; 272.375] | 304.838 [270.338 ; 327.819] | 287.333 [251.241 ; 319.901] |
| $[\dot{p}_M]/\{\dot{p}_{Am}\}$ ratio | 1.094 [1.003 ; 1.132] | 0.662 [0.440 ; 0.719] | 0.100 [0.100 ; 0.126] | 0.701 [0.616 ; 0.743] | 0.100 [0.100 ; 0.119] | 0.629 [0.537 ; 0.692] | 0.887 [0.848 ; 0.927] | 0.915 [0.867 ; 0.948] |
| $\{\dot{F}_m\}$ or $[\dot{F}_m]$ | 5.199 [4.636 ; 6.623] | 7.504 [2.880 ; 9.012] | 9.592 [8.321 ; 9.986] | 3.876 [2.442 ; 8.775] | 9.951 [5.299 ; 9.894] | 5.645 [4.486 ; 6.351] | 7.183 [5.611 ; 8.551] | 7.600 [5.110 ; 9.943] |
| $r_{OM}$ | 0.139 [0.092 ; 0.169] | 0 [0 ; 0.081] | 0.181 [0.151 ; 0.242] | 0.029 [0.019 ; 0.045] | 0.064 [0.047 ; 0.167] | 0.057 [0.035 ; 0.101] | 0.061 [0.036 ; 0.120] | 0.027 [0.015 ; 0.050] |
| $K$ | NA | NA | NA | 0.055 [0.028 ; 0.173] | NA | 0.418 [0.225 ; 0.772] | 0.352 [0.196 ; 0.808] | 0.069 [0.037 ; 0.159] |
| $v$ | 0.199 [0.161 ; 0.230] | 0.184 [0.148 ; 0.221] | 0.203 [0.170 ; 0.236] | 0.231 [0.204 ; 0.263] | 0.219 [0.184 ; 0.251] | 0.221 [0.197 ; 0.257] | 0.237 [0.206 ; 0.264] | 0.232 [0.203 ; 0.265] |
| $\kappa$ | 0.643 [0.540 ; 0.724] | 0.665 [0.478 ; 0.807] | NA | NA | NA | NA | 0.978 [0.970 ; 0.986] | 0.977 [0.966 ; 0.988] |
| $\kappa_J$ | NA | NA | 0.968 [0.922 ; 0.975] | 0.983 [0.970 ; 0.988] | 0.964 [0.932 ; 0.982] | 0.976 [0.970 ; 0.990] | NA | NA |
| $\kappa_A$ | NA | NA | 0.658 [0.584 ; 0.762] | 0.708 [0.627 ; 0.759] | 0.519 [0.472 ; 0.669] | 0.654 [0.561 ; 0.718] | NA | NA |

| Parameter | L.Y.F.w | L.Y.F.e | W.Y.C.e | W.K.C.e | L.Y.C.e | L.K.C.e | L.K.F.e | W.K.F.e |
|---|---|---|---|---|---|---|---|---|
| $\tau$ | NA | NA | 9.085 [1.783 ; 14.621] | 11.953 [6.151 ; 20.390] | 9.175 [2.760 ; 17.381] | 16.768 [8.145 ; 22.801] | NA | NA |
| $E_h^p$ | 25.402 [22.192 ; 30.493] | 54.759 [38.542 ; 83.962] | 28.330 [21.593 ; 65.826] | 73.100 [55.907 ; 127.749] | 58.331 [25.268 ; 83.760] | 100.008 [42.173 ; 126.363] | 119.167 [81.084 ; 150.347] | 111.160 [62.413 ; 147.791] |
| $E_{coc}$ | 1.000 [1.001 ; 1.186] | 1.119 [1.009 ; 1.928] | 19.168 [11.665 ; 26.757] | 57.834 [51.235 ; 69.959] | 40.061 [21.764 ; 44.724] | 64.372 [55.934 ; 74.843] | 5.496 [3.503 ; 7.150] | 5.230 [2.808 ; 7.610] |
| $d_V$ | 0.999 [0.902 ; 1.099] | 1.014 [0.900 ; 1.098] | 1.133 [1.037 ; 1.227] | 1.214 [1.094 ; 1.265] | 1.176 [1.045 ; 1.262] | 1.164 [1.070 ; 1.257] | 1.057 [0.962 ; 1.155] | 1.101 [0.991 ; 1.175] |
| $d_E$ | NA | $3.8 \cdot 10^{-9}$ [$1.3 \cdot 10^{-9}$ ; $4.5 \cdot 10^{-6}$] | $1.7 \cdot 10^{-9}$ [$1.2 \cdot 10^{-9}$ ; $3.5 \cdot 10^{-7}$] | $1.1 \cdot 10^{-9}$ [$1.1 \cdot 10^{-9}$ ; $6.8 \cdot 10^{-6}$] | $1.4 \cdot 10^{-9}$ [$1.1 \cdot 10^{-9}$ ; $2.7 \cdot 10^{-6}$] | $1.4 \cdot 10^{-9}$ [$1.4 \cdot 10^{-9}$ ; $1.3 \cdot 10^{-6}$] | $1.2 \cdot 10^{-9}$ [$1.1 \cdot 10^{-9}$ ; $1.0 \cdot 10^{-6}$] | $1.2 \cdot 10^{-9}$ [$1.1 \cdot 10^{-9}$ ; $9.5 \cdot 10^{-6}$] |
| $w_E$ | 458.967 [293.703 ; 688.048] | NA | NA | NA | NA | NA | NA | NA |
| $\sigma_W$ | 0.141 [0.129 ; 0.167] | 0.598 [0.546 ; 0.687] | 0.312 [0.278 ; 0.369] | 0.118 [0.103 ; 0.138] | 0.215 [0.186 ; 0.303] | 0.102 [0.085 ; 0.112] | 0.140 [0.126 ; 0.171] | 0.169 [0.145 ; 0.202] |
| Log-likelihood | -35.51 | -247.61 | -172.20 | -9.55 | -107.91 | 13.56 | -18.83 | -49.49 |
| BIC | 127.26 | 551.47 | 411.89 | 92.21 | 283.30 | 45.98 | 99.53 | 160.84 |

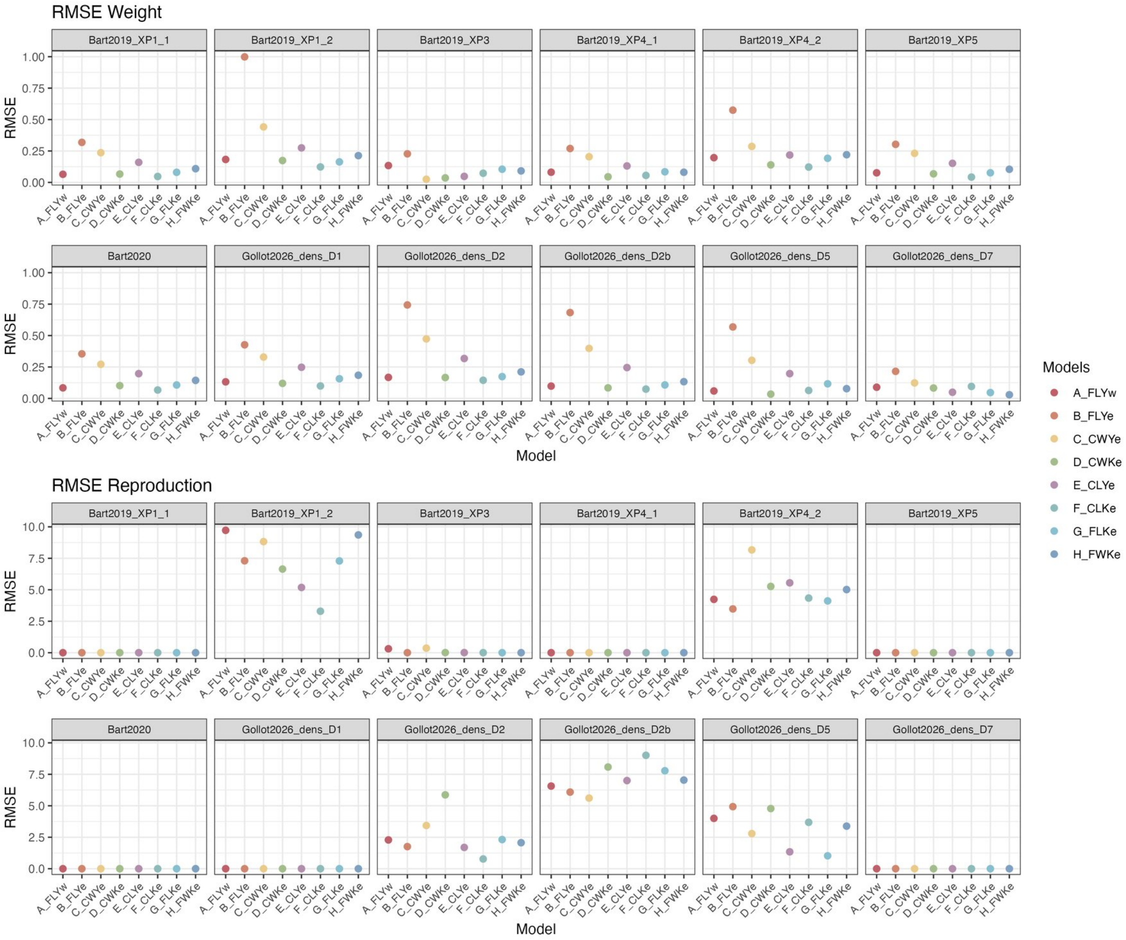


Figure 2.29: **RMSE for Weight and Reproduction per experiment for each tested model.**

#### 2.13 Isolated adults

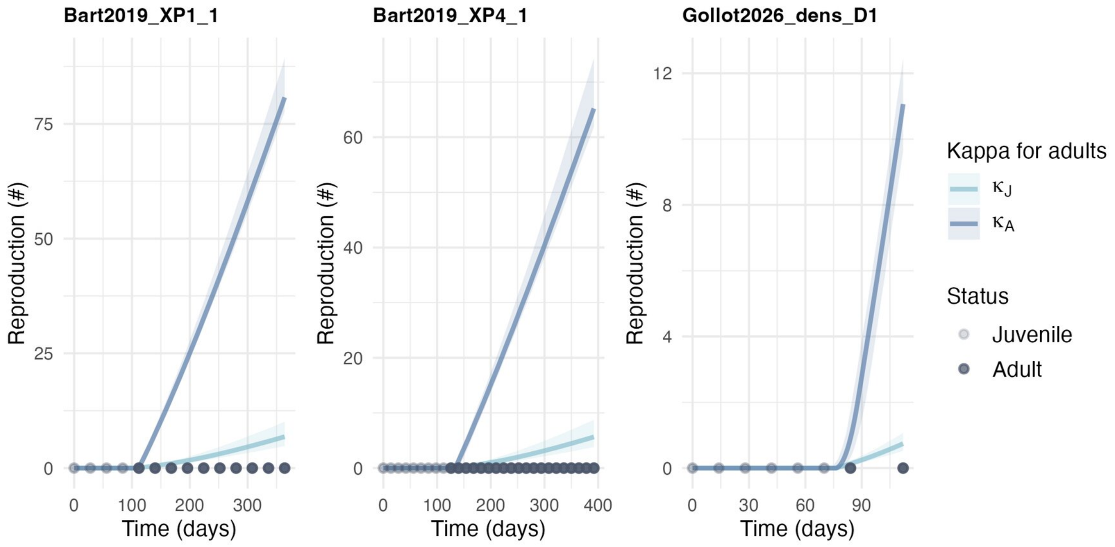


Figure 2.30: **Observed and predicted reproduction trajectories for isolated adults simulated with the retained model (W.K.C.e) under formulations with either a constant juvenile allocation fraction ($\kappa_J$, light blue lines) or a transition toward an adult allocation fraction ($\kappa_A$, dark blue lines).** Solid lines correspond to estimated model trajectories with transparent ribbons corresponding to the 95% credibilitty intervals. Transparent points represent observations from the juvenile stage, whereas filled points represent observations from the adult stage.

### 3 Trends over experimental conditions

$$\text{Fold} = \begin{cases} Y_{Observed} \geq Y_{Predicted}, & \frac{Y_{Observed}}{Y_{Predicted}} \\ Y_{Observed} < Y_{Predicted}, & \frac{Y_{Predicted}}{Y_{Observed}} \end{cases}$$

Table 3.1: **Quality of fit for weight and its bias according to experimental temperature.**

| Experimental temperature (°C) | Mean fold | Mean Log(Pred./Obs.) | exp(Mean Log(Pred./Obs.)) |
| --- | --- | --- | --- |
| 15 | 1.25 | 0.04 | 1.04 |
| 18 | 1.23 | 0.08 | 1.08 |

Table 3.2: **Quality of fit for reproduction and its bias according to experimental temperature.**

| Experimental temperature (°C) | Mean residual |
| --- | --- |
| 15 | -0.47 |
| 18 | 0.98 |

Table 3.3: **Quality of fit for weight and its bias according to the number of individuals in the cosm and their observed developmental status.**

| Density (#/cosm) | Status | Mean fold | Mean Log (Pred./Obs.) | exp(Mean Log(Pred./Obs.)) |
| --- | --- | --- | --- | --- |
| 1 | Juvenile | 1.27 | 0.05 | 1.05 |
| 2 | Juvenile | 1.30 | 0.24 | **1.27** |
| 2 | Adult | 1.16 | -0.13 | 0.87 |
| 5 | Juvenile | 1.18 | 0.16 | 1.17 |
| 5 | Adult | 1.04 | 0.02 | 1.01 |
| 7 | Juvenile | 1.39 | -.33 | **1.39** |
| Grouped after puberty | Adult | 1.20 | -0.02 | 0.97 |

Table 3.4: **Quality of fit for reproduction and its bias according to the number of individuals in the cosm and their observed developmental status.**

| Density (#/cosm) | Status | Mean residual |
|---|---|---|
| 1 | Juvenile | 0.0006 |
| 2 | Juvenile | 0.0 |
| 2 | Adult | 1.6 |
| 5 | Juvenile | 0.0 |
| 5 | Adult | 5.8 |
| 7 | Juvenile | 0.0 |
| Grouped after puberty | Adult | -1.6 |

Table 3.5: **Quality of fit for weight and its bias according to percentage of organic matter (OM) from horse dung given every 14 days per individual and the observed developmental status of earthworms.**

| OM from horse dung (%/ind/14 d) | Status | Mean fold | Mean Log(Pred./Obs.) | exp(Mean Log(Pred./Obs.)) |
|---|---|---|---|---|
| 0.19 | Juvenile | 1.39 | 0.3 | **1.39** |
| 0.22 | Juvenile | 1.31 | 0.14 | 1.15 |
| 0.22 | Adult | 1.19 | 0.14 | 1.15 |
| 0.27 | Juvenile | 1.18 | 0.16 | **1.18** |
| 0.27 | Adult | 1.05 | 0.02 | 1.01 |
| 0.34 | Juvenile | 1.21 | -0.17 | **0.84** |
| 0.67 | Juvenile | 1.26 | 0.01 | 1.01 |
| 0.67 | Adult | 1.22 | -0.20 | **0.82** |
| 1.3 | Juvenile | 1.29 | 0.08 | 1.08 |
| 1.3 | Adult | 1.09 | -0.07 | 0.93 |
| 0 or 0.67 | Juvenile | 1.27 | 0.17 | **1.19** |

Table 3.6: **Quality of fit for reproduction and its bias according to percentage of organic matter (OM) from horse dung given every 14 days per individual and the observed developmental status of earthworms.**

| OM from horse dung (%/ind/14 d) | Status | Mean residual |
|---|---|---|
| 0.19 | Juvenile | 0.0 |
| 0.22 | Juvenile | 0.0 |
| 0.22 | Adult | 3.55 |
| 0.27 | Juvenile | 0.0 |

| OM from horse dung (%/ind/14 d) | Status | Mean residual |
|---|---|---|
| 0.27 | Adult | 5.8 |
| 0.34 | Juvenile | 0.0 |
| 0.67 | Juvenile | 0.0 |
| 0.67 | Adult | -7.01 |
| 1.3 | Juvenile | 0.0 |
| 1.3 | Adult | 9.03 |
| 0 or 0.67 | Juvenile | 0.002 |

The predicted-observed analysis highlighted condition-specific patterns in model fit and prediction bias. These comparisons remain descriptive because the experimental factors were not orthogonal, particularly density and per-capita food availability.

For body mass, fit quality was similar between temperatures, with mean fold values of 1.25 at 15 °C and 1.23 at 18 °C. The exponentiated mean log predicted-to-observed ratios were also close to 1 at both temperatures (1.04 and 1.08, respectively), providing no clear evidence of a marked temperature-specific bias. The higher reproduction residual observed at 18 °C was mainly driven by individuals at density 2 with increased food supply (Gollot2026_D2b) and therefore reflected a condition-specific overestimation rather than a general temperature effect.

For juveniles, fit quality varied across densities without a strictly monotonic pattern, with mean fold values ranging from 1.18 at density 5 to 1.39 at density 7. Mean log predicted-to-observed ratios were positive at all juvenile densities and increased from 0.045 at density 1 to 0.328 at density 7, indicating an overall tendency to overestimate juvenile body mass, particularly at the highest density. Adult body mass was underestimated at density 2 but was reproduced with little bias at density 5, whereas individuals grouped after puberty were also reproduced with limited bias, with a mean fold of 1.20 and a mean log predicted-to-observed ratio close to zero (-0.024).

Reproduction showed greater condition-specific variation than body mass. The model reproduced the trajectory observed in D2 reasonably well, but overestimated reproductive output in individuals at density 2 with high food (Gollot2026_D2b) and individuals at density 5 (Gollot2026_D5). Among individuals grouped after puberty, model performance varied across experiments, with a good reproduction of the overall trajectory in Bart2019_XP1_2 but an incomplete representation of the density-related reduction observed in Bart2019_XP4_2.

### 4 Sensitivity analysis of best model

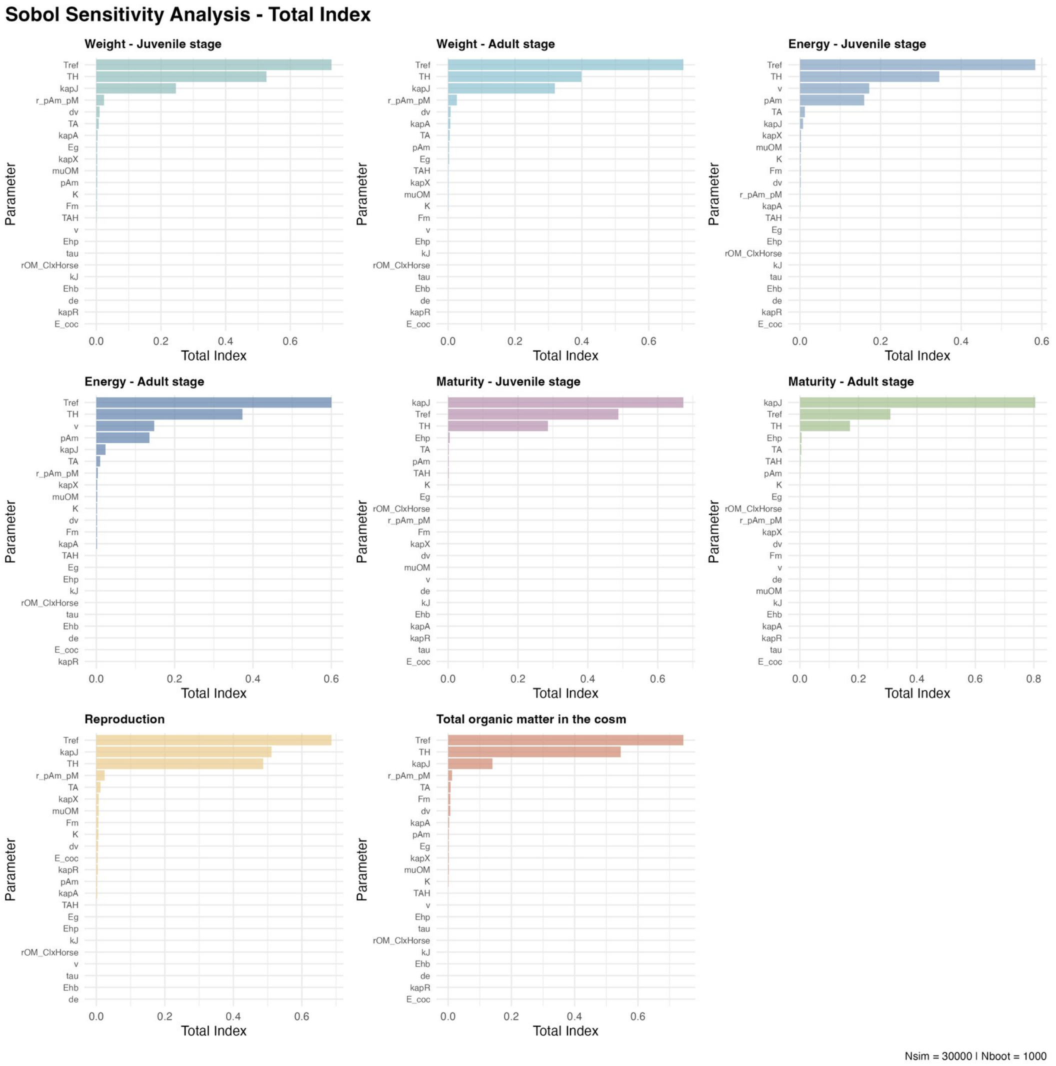


Figure 4.1: **Global Sobol sensitivity analysis of the retained DEB model (W.K.C.e) including temperature-related parameters.** Total-order sensitivity indices are shown for body mass, reserve energy, maturity, reproduction, and total organic matter remaining in the cosm. Endpoints were evaluated at the juvenile stage ($t = 50$ days) and adult stage ($t = 140$ days) using the Gollot2026_D2 simulation scenario (two earthworm per cosm with moderate food). Higher indices indicate a greater contribution of the parameter, including both its direct effect and its interactions with other parameters. 30,000 simulations (Nsim) and 1,000 bootstrap replicates (Nboot) were used.

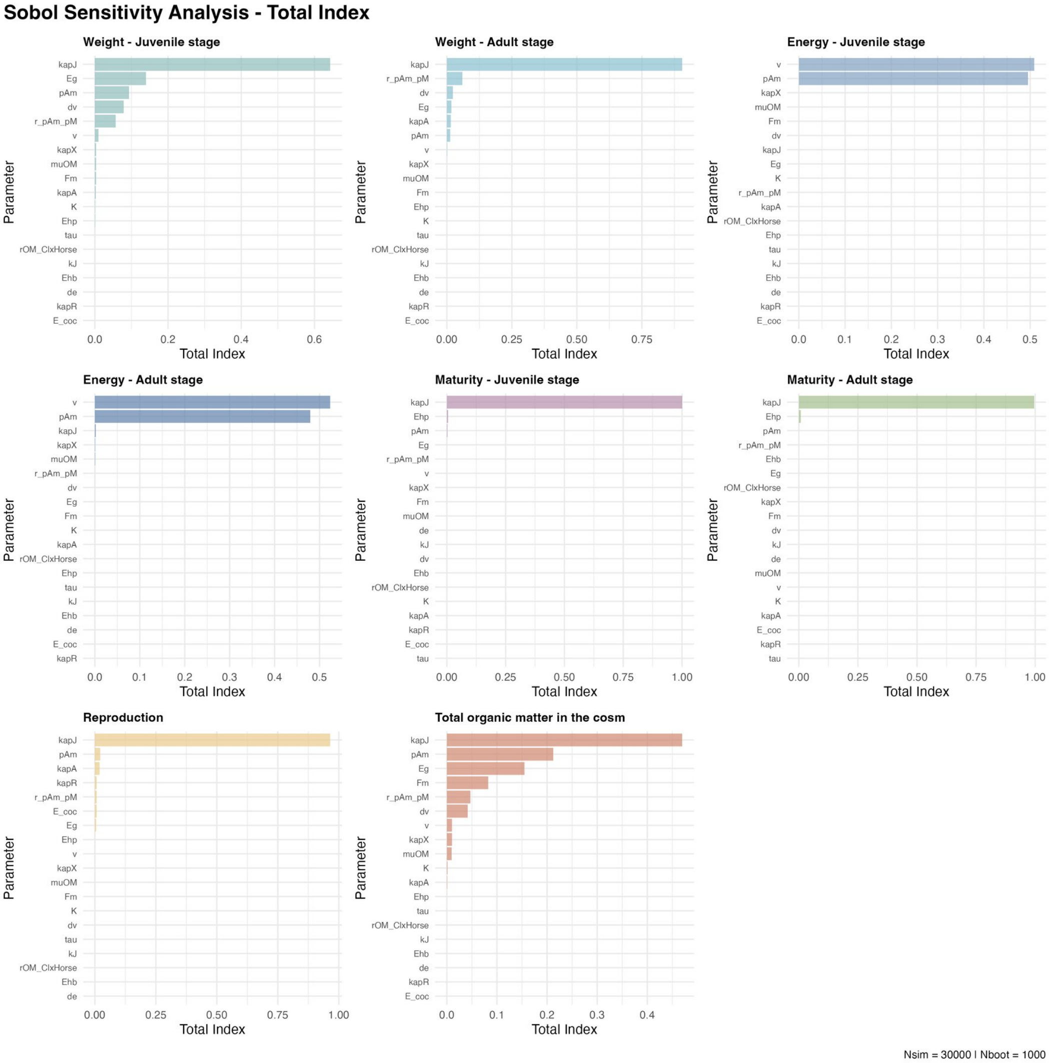


Figure 4.2: **Global Sobol sensitivity analysis of the retained DEB model (W.K.C.e) excluding temperature-related parameters.** Total-order sensitivity indices are shown for body mass, reserve energy, maturity, reproduction, and total organic matter remaining in the cosm. Endpoints were evaluated at the juvenile stage ($t = 50$ days) and adult stage ($t = 140$ days) using the Gollot2026_D2 simulation scenario (two earthworm per cosm with moderate food). Excluding thermal parameters allowed the relative influence of physiological, ingestion-related, and allocation parameters to be examined independently of temperature correction. 30,000 simulations (Nsim) and 1,000 bootstrap replicates (Nboot) were used.

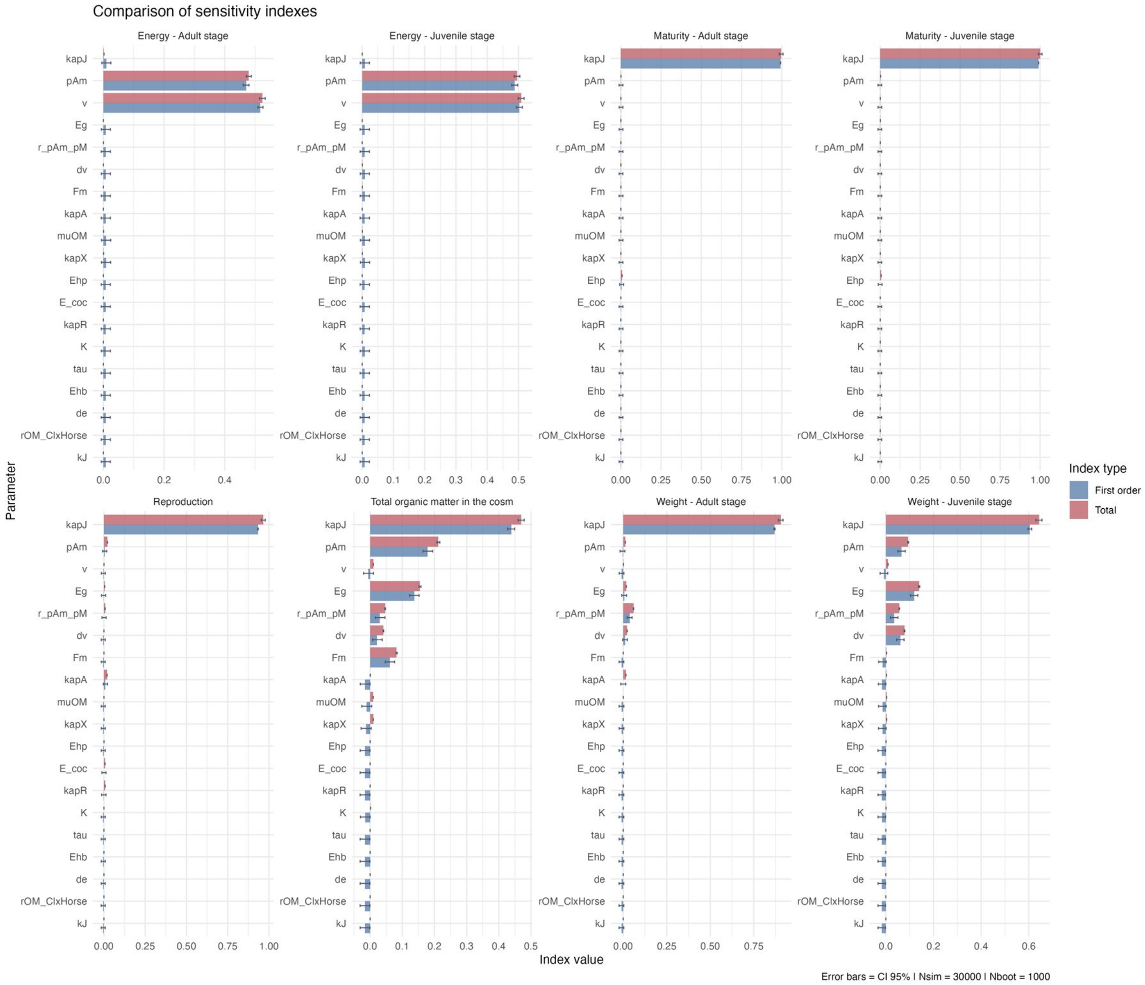


Figure 4.3: **Comparison of first-order and total-order Sobol sensitivity indices for the retained DEB model (W.K.C.e).** First-order indices represent the direct contribution of each parameter to output variance, whereas total-order indices include both direct effects and interactions with other parameters. Error bars represent 95% confidence intervals obtained from 1,000 bootstrap replicates (Nboot) and 30,000 simulations (Nsim).
